# The minimal toolkit for building a Mycobacteriales cell envelope

**DOI:** 10.64898/2026.12.13.773707

**Authors:** Daniela Megrian, Hedia Marrakchi, Pedro Alzari, Anne Marie Wehenkel

## Abstract

The mycomembrane is a distinctive feature of Mycobacteriales that provides a permeability barrier and contributes to the success of important pathogens, including *Mycobacterium tuberculosis*. Despite extensive characterization of its biosynthetic pathways, how this complex structure emerged and diversified across the order remains poorly understood. Here, we combine comparative genomics, phylogenomics, and analysis of conserved gene organization to reconstruct the evolutionary history of mycomembrane biosynthesis across Mycobacteriales and related actinobacterial lineages. We show that the mycomembrane evolved through the recruitment of ancestral bacterial pathways, including cell wall polysaccharide biosynthesis and fatty acid elongation, followed by the emergence of specialized functions for arabinogalactan assembly and mycolic acid synthesis. Genes encoding many of these specialized functions are organized in a conserved biosynthetic cluster, defining a core machinery maintained throughout Mycobacteriales evolution. In contrast, lineage-specific gene duplications and losses shaped the structural diversity of the mycomembrane. Reductions in fatty acid elongation pathways are associated with shorter mycolic acids in early-diverging lineages, whereas expansions of desaturases and methyltransferases contributed to the chemical complexity characteristic of Mycobacteriaceae. Together, our findings establish an evolutionary framework for mycomembrane biogenesis, distinguish conserved biosynthetic functions from lineage-specific innovations, and provide a basis for investigating antimicrobial targets and selecting appropriate experimental model organisms.

## Introduction

The success of pathogenic mycobacteria, including *Mycobacterium tuberculosis*, relies in large part on a single structural innovation (Hart & Bernhardt, 2025; Vincent et al., 2018). This structure, the mycomembrane, is an asymmetric outer membrane unique to the order Mycobacteriales that distinguishes these organisms from all other diderm bacteria (Abrahams & Besra, 2021; Daffé & Marrakchi, 2019; Marrakchi et al., 2014; Zuber et al., 2008). Unlike the typical Gram-negative outer membrane, which contains lipopolysaccharide in its outer leaflet and is non-covalently attached to peptidoglycan, the mycomembrane is built on mycolic acids covalently linked to peptidoglycan through arabinogalactan, a branched heteropolysaccharide composed of galactofuranose and arabinofuranose. The inner leaflet of the mycomembrane consists of mycolic acids, long-chain fatty acids covalently esterified to the arabinogalactan molecule (Abrahams & Besra, 2021; Daffé & Marrakchi, 2019; Marrakchi et al., 2014). The outer leaflet, in contrast, is chemically heterogeneous, composed mainly of glycolipids, many of which function as virulence factors in pathogenic species (Batt et al., 2020; Forrellad et al., 2013). The outer most layer of the cell envelope, also called capsule in the case of pathogenic mycobacteria, is mainly composed of polysaccharides (a glycogen-like glucan, arabinomannan, and mannan) and proteins (Daffé & Marrakchi, 2019).

The functional consequences of this envelope architecture are significant for both the bacterium and the host. The mycomembrane creates a permeability barrier that restricts antibiotic penetration, enables survival under hostile conditions, and directly modulates host-pathogen interactions (Batt et al., 2020; Vincent et al., 2018). In *M. tuberculosis*, outer leaflet lipids and surface-exposed lipoglycans manipulate macrophage responses, blocking phagosome-lysosome fusion and enabling the bacterium to persist in latent states for decades (Forrellad et al., 2013; Kang et al., 2005). This capacity for immune evasion and metabolic dormancy underlies the persistence of tuberculosis as a global health burden, responsible for over one million deaths annually (Global Tuberculosis Report 2025, 2025).

Beyond *M. tuberculosis*, the Mycobacteriales encompass broad taxonomic diversity, from saprophytic soil bacteria such as *Corynebacterium glutamicum* to pathogens responsible for diseases affecting both humans and animals, including leprosy, diphtheria, and bovine tuberculosis, as well as opportunistic mycobacteria affecting immunocompromised individuals (de Sousa-d’Auria et al., 2020; Goodfellow et al., 2010). The unique nature of the mycomembrane biogenesis has made it a primary target for therapy. Isoniazid inhibits mycolic acid elongation through targeting the InhA enzyme (Banerjee et al., 1994; Y. Zhang et al., 1992), SQ109, a clinical-stage inhibitor, blocks mycolic acid transport by targeting MmpL3 (Tahlan et al., 2012), while ethambutol blocks arabinogalactan synthesis (Belanger et al., 1996). Yet the escalating crisis of antimicrobial resistance demands identification of novel therapeutic targets. Previous studies have examined the evolutionary origin of the mycomembrane and individual changes in its biosynthetic pathways, but the distribution, gene family histories, and genomic organization of its components have not been systematically integrated across the phylogenetic diversity of Mycobacteriales (Baek et al., 2018; Dover et al., 2021; Portevin et al., 2004, 2005; Vincent et al., 2018). Components conserved across mycomembrane-bearing lineages are likely to perform fundamental functions in envelope biogenesis and may therefore represent promising targets for antimicrobial development. Conversely, understanding which components are specific to particular pathogenic lineages could inform more targeted therapeutic strategies. This distinction is also central for the rational selection of fast-growing, non-pathogenic surrogate species that retain the relevant features of pathogenic species, avoiding the technical difficulties of working with slow-growing pathogenic bacteria like *M. tuberculosis*.

Here, we use comparative genomics and phylogenomics to reconstruct the evolutionary assembly of the mycomembrane across Mycobacteriales. We define the minimal mycomembrane toolkit as the ancestral set of biosynthetic functions broadly conserved across mycomembrane-producing lineages, supported by their phylogenetic distribution and conserved genomic organization. By distinguishing this core from lineage-specific expansions, losses, and innovations, we aim to understand how the mycomembrane emerged and diversified, and identify conserved functions that may represent targets for antimicrobial development.

## Results

### Mycolic acid complexity increased during Mycobacteriales evolution

To examine how mycomembrane characteristics evolved within the Mycobacteriales, we first updated the reference phylogeny of the order and mapped mycolic acid traits extracted from the literature (Marrakchi et al., 2014) (Figure 1). Mycolic acids are high molecular weight fatty acids characterized by two chains: a short, usually saturated α-branch and a longer, structurally diverse meromycolate chain usually harboring chemical functions, including cyclopropane rings, double bonds, and methoxy, keto, or epoxy groups (Marrakchi et al., 2014; Pawełczyk & Kremer, 2015). Mycolic acid chain length and unsaturation have been used as chemotaxonomic markers, but their distribution has not been interpreted in a robust phylogenomic framework across the order (Baek et al., 2018; Goodfellow et al., 2010; Marrakchi et al., 2014). We used the families Pseudonocardiaceae and Actinopolysporaceae as the outgroup, as these taxa are phylogenetically close to the Mycobacteriales but lack a mycomembrane (Supplementary Figure 1).

**Figure 1.**
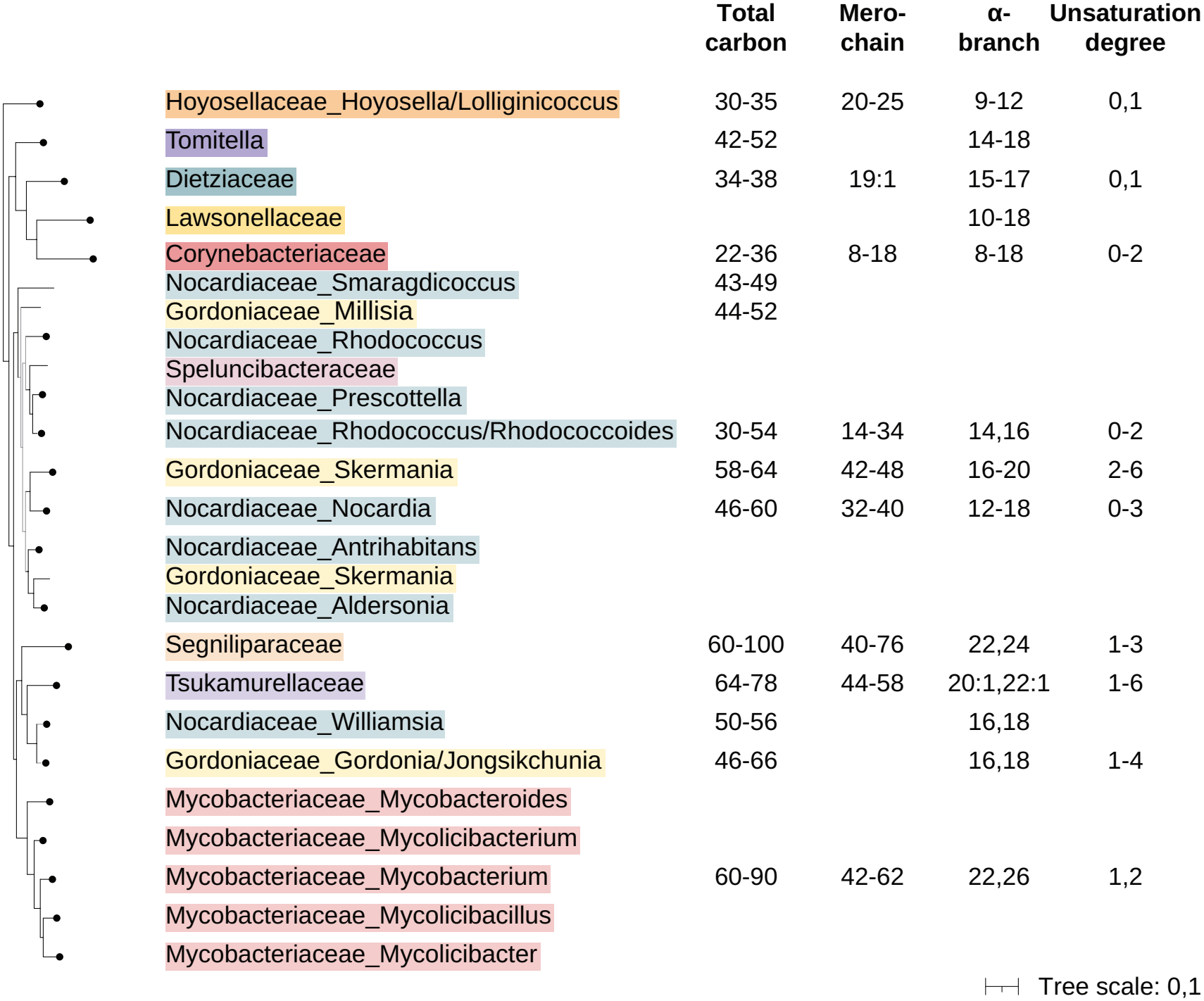
Phylogenetic distribution of mycolic acid structural features in Mycobacteriales. Maximum likelihood phylogeny of the order Mycobacteriales, rooted with Actinopolysporales and Pseudonocardiales, showing the distribution of total carbon number, meromycolate chain length, α-branch length, and degree of unsaturation. Monophyletic clades were collapsed into single branches and are indicated by circles at the tips. Families are indicated by different colors. Branches with UFB<80 are shown in gray. The complete phylogeny is shown in Supplementary Figure 1. Mycolic acid trait data were extracted from Marrakchi et al. (2014).

Our phylogeny recovers four major clades within Mycobacteriales, ordered from early- to late-diverging lineages and each associated with distinct mycolic acid profiles. The earliest-diverging lineage corresponds to Hoyosellaceae, a small family comprising Hoyosella and Lolliginicoccus, which produce short mycolic acids (30–35 total carbons) with minimal unsaturation (0–1 double bonds). The second clade groups Tomitella, Dietziaceae, Corynebacteriaceae, and Lawsonellaceae. These lineages also synthesize relatively short mycolic acids (22–52 total carbons) with low unsaturation (0–2 double bonds). The third and most diverse clade comprises Nocardiaceae, Gordoniaceae, and Speluncibacteraceae. Within this clade, mycolic acid length and unsaturation vary considerably, but produce mycolic acids substantially longer than the previous lineages.

The fourth and last clade groups Segniliparaceae, Tsukamurellaceae, Mycobacteriaceae, and some genera belonging to Nocardiaceae and Gordoniaceae. These lineages contain the longest mycolic acids observed in the order, with up to 90 total carbons and 2 double bonds in Mycobacteriaceae (Figure 1).

Because the earliest-diverging lineages produce the shortest and least unsaturated mycolic acids, whereas later-diverging clades include taxa with substantially longer and more modified molecules, the overall distribution is consistent with a progressive increase in mycolic acid complexity during Mycobacteriales evolution, as suggested previously (Vincent et al., 2018).

Fodinicola, currently assigned to Mycobacteriales in NCBI Taxonomy (Schoch et al., 2020), branches as the sister lineage of Cryptosporangiales in our phylogeny (Supplementary Figure 1). This placement is consistent with earlier taxonomic observations (Carlsohn et al., 2008) and suggests that its classification within Mycobacteriales warrants reconsideration. Our phylogeny also shows that Nocardiaceae and Gordoniaceae, as currently defined, are not monophyletic. Most Nocardiaceae are grouped in the third clade, with the exception of the genus Williamsia, which branches as the sister group of Gordonia and Jongsikchunia in the fourth clade. Conversely, Speluncibacter and the Gordoniaceae genera Millisia and Skermania branch within Nocardiaceae. These well-supported placements suggest that the taxonomy of these families might need revision, and that mycolic acid traits assigned at the family level should be interpreted cautiously.

### The mycomembrane evolved by building upon conserved bacterial pathways

The Mycobacteriales belong to the phylum Actinobacteria, a large group of predominantly high-G+C bacteria traditionally classified as Gram-positive, with broad ecological and physiological diversity encompassing free-living soil organisms, commensals, symbionts, and important animal and human pathogens. To understand when the mycomembrane appeared during evolution, and to explain the differences in mycolic acid composition across Mycobacteriales lineages, we searched for 58 key enzymes involved in the biosynthesis of arabinogalactan and mycolic acids (Tables 1 and 2) across representative genomes of all described Mycobacteriales genera and other actinobacterial orders (Figure 2).

**Figure 2.**
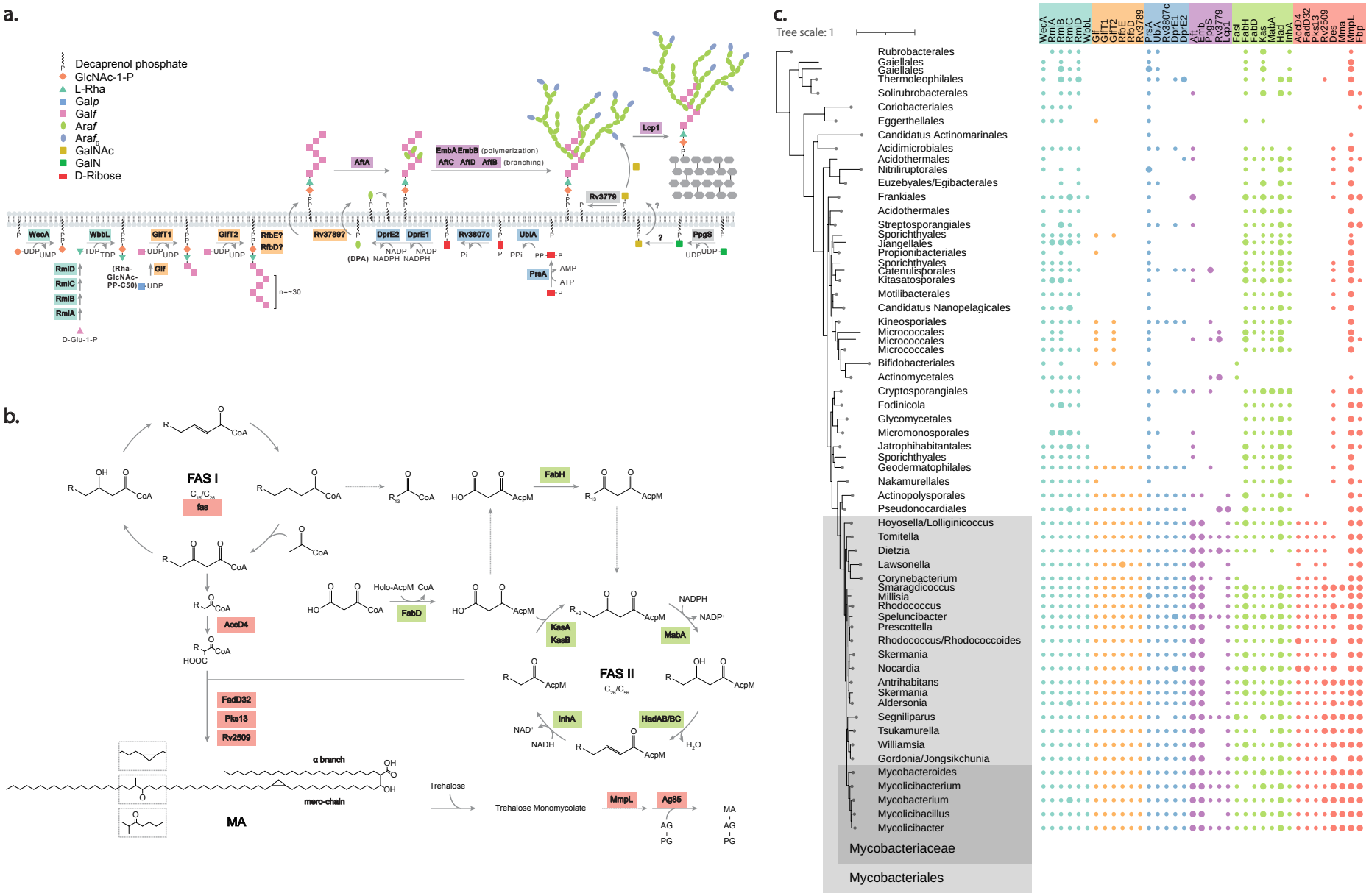
Biosynthetic pathways and phylogenetic distribution of genes involved in arabinogalactan and mycolic acid synthesis in Actinobacteria. a) Schematic representation of arabinogalactan biosynthesis and attachment to peptidoglycan. Genes are shown in colored boxes, and these colors correspond to the color coding of categories in c. b) Schematic representation of mycolic acid biosynthesis, elongation, condensation, and transfer to arabinogalactan. Genes are shown in colored boxes, and these colors correspond to the color coding of categories in c. c) Distribution of homologs of key genes involved in arabinogalactan and mycolic acid biosynthesis across representative genomes of Actinobacteria, mapped onto a reference phylogeny. Monophyletic clades were collapsed into single branches and are indicated by circles at the tips. Small circles in the right panel indicate that one homolog was identified, whereas large circles indicate that two or more homologs were identified. Branches with ultrafast bootstrap support values below 80 are shown in gray. The complete phylogeny is shown in Supplementary Figure 1.

The biosynthesis of the mycomembrane involves two major processes: the synthesis and attachment of the arabinogalactan scaffold and the synthesis and attachment of mycolic acids (Figure 2ab). The arabinogalactan pathway begins with the synthesis of the lipid-linked precursor rhamnosyl-GlcNAc-diphospho-decaprenol (Rha-GlcNAc-PP-C50), and the arabinose donor decaprenyl-phospho-arabinose (DPA) (Abrahams & Besra, 2021). These precursors are then used to build the galactan and arabinan chains and attach them to peptidoglycan. The mycolic acid pathway involves fatty acid synthesis by the FAS-I system, chain elongation by the FAS-II system, and finally mycolic acid condensation, transport and attachment to arabinogalactan (Abrahams & Besra, 2021).

The enzymes required for Rha-GlcNAc-PP-C50 synthesis (WecA, RmlA, RmlB, RmlC, RmlD and WbbL) are present in most actinobacterial orders (Figure 2c). Related lipid-linked glycopolymer assembly mechanisms occur in Gram-positive cell walls, including the synthesis and attachment of wall teichoic acids (Mistou et al., 2016). The broad distribution of the rhamnose-containing linker machinery in Actinobacteria suggests that the arabinogalactan scaffold arose through the recruitment and modification of pre-existing cell wall glycopolymer biosynthetic functions. The enzymes for DPA biosynthesis (PrsA, UbiA, Rv3807c, DprE1 and DprE2) show a more scattered distribution across the phylum, and while some components are present in different actinobacterial lineages, the complete pathway appears restricted to Mycobacteriales and closely related orders like Pseudonocardiales and Actinopolysporales (Figure 2c).

The enzymes responsible for incorporating galactofuranosyl (Galf) units onto Rha-GlcNAc-PP-C50 (Glf, GlfT1 and GlfT2) and translocating the polymer and the DPA to the periplasm (RfbE, RfbD and Rv3789) show a more restricted distribution, the three of them together being found only in Mycobacteriales, Pseudonocardiales, Actinopolysporales, and Geodermatophilales (Figure 2c). However, the periplasmic enzymes AftABCD (Alderwick et al., 2006; Birch et al., 2008; Seidel et al., 2007; Skovierová et al., 2009) and EmbAB, which extend the arabinan chains, are almost exclusively present in Mycobacteriales and Actinopolysporales (Figure 2c). Interestingly, besides its occurrence in the Mycobacteriales, the Lcp1 protein that attaches arabinogalactan to peptidoglycan (Grzegorzewicz et al., 2016) is also present in Pseudonocardiales and Actinopolysporales despite the absence of some of the arabinan biosynthesis enzymes in these orders. This raises the possibility that these lineages synthesize and attach a galactan or a truncated arabinogalactan-like polymer to their cell envelope, representing probably an ancestral state prior to the full elaboration of the mycomembrane. The enzymes responsible for the terminal decorations of arabinogalactan described in *M. tuberculosis* were almost exclusive of its family, indicating that these modifications likely arose later and are lineage-specific.

The FAS-II pathway, including FabH, FabD, Kas, MabA, Had and InhA, is widely distributed across Actinobacteria (Figure 2c). In most bacteria, FAS-II functions for the *de novo* synthesis of membrane phospholipid acyl chains (Parsons & Rock, 2013). In Mycobacteriales, this conserved machinery is rather dedicated to elongate fatty acid precursors produced by FAS-I into the meromycolate chains of mycolic acids. In contrast, the final steps of mycolic acid biosynthesis are largely restricted to Mycobacteriales (Figure 2c). AccD4 and Pks13, responsible for precursor carboxylation and condensation (Portevin et al., 2004, 2005), respectively, are exclusive to the order, while the reductase CmrA (Lea-Smith et al., 2007) occurs outside it in only three species. FadD32 is also present in the sister group comprising Pseudonocardiales and Actinopolysporales, whereas Fbp homologues are more widely distributed. These patterns suggest that the specialized mycolic acid assembly machinery, particularly the FadD32–Pks13–AccD4 condensation module, represents a key evolutionary innovation of Mycobacteriales.

Within the Mycobacteriales, we observed notable gene losses in the mycolic acid pathway. A striking reduction of the FAS-II elongation machinery is observed in the clade comprising Dietziaceae, Corynebacteriaceae, and Lawsonellaceae (Figure 2c). Although the extent of gene loss differs among these families, the shared reduction of the pathway is consistent with their production of relatively short mycolic acids (Figure 1). Previous studies described FAS pathway losses in individual Corynebacterium, Dietzia, and Lawsonella lineages (Baek et al., 2018; Dover et al., 2021). Here, these observations form part of a broader phylogenetically structured pattern of reduction across closely related Mycobacteriales families. Intriguingly, Lawsonellaceae also lacks the FAS-I enzyme (Fas), yet it has been reported that *Lawsonella clevelandensis* produces detectable mycolic acids (Bell et al., 2016). This species is a commensal of oily skin sites such as the nasal cavity and hair follicles (Escapa et al., 2018; Polak-Witka et al., 2021), raising the possibility that it acquires fatty acid precursors from its lipid-rich environment and condenses them to form mycolic acids.

Taken together, these results indicate that the mycomembrane was built upon biosynthetic pathways already present in ancestral actinobacteria, with the arabinogalactan scaffold deriving from Gram-positive cell wall polysaccharide machinery and the meromycolate chains from the conserved FAS-II system. The emergence of a largely Mycobacteriales-specific machinery for mycolic acid assembly, particularly the AccD4-Pks13 condensation module, represents a key evolutionary innovation of the order, while secondary reductions of the FAS-II pathway in the Dietziaceae-Corynebacteriaceae-Lawsonellaceae clade are associated with the production of shorter mycolic acids.

### Gene cluster organization reflects the evolutionary assembly of the mycomembrane

The genes involved in the biosynthesis of the archetypal outer membrane of Gram-negative bacteria, composed of lipopolysaccharide, are typically organized in gene clusters that have been conserved across billions of years of evolution (Taib et al., 2020). Such genomic organization may facilitate the coordinated expression and inheritance of envelope biosynthetic genes. Consistent with this, several genes involved in arabinogalactan biosynthesis are cotranscribed in *M. tuberculosis* (Kolly et al., 2015). Given that the mycomembrane represents an independently evolved outer membrane-like structure, we asked whether a similar gene cluster organization exists in Mycobacteriales. In *M. tuberculosis*, a cell envelope biosynthetic gene cluster spanning the Rv3779-Rv3809c region has been described previously, but its conservation and evolutionary significance across the Mycobacteriales had not been assessed systematically (Dover et al., 2004; Kaur et al., 2009; Mikusová et al., 2006). The presence of such a cluster could reveal new components of the biosynthetic pathway through the identification of conserved genes of unknown function, the identification of core mycomembrane genes and could also provide insights into the evolution of the mycomembrane.

We searched for gene clusters containing at least three of the previously analysed genes involved in arabinogalactan and mycolic acid biosynthesis across all representative actinobacterial genomes. We identified a conserved biosynthetic gene cluster across all sampled Mycobacteriales lineages, characterized by a highly conserved gene order and a shared core of biosynthetic genes, together with lineage-specific variation in accessory gene content (Figure 3). Strikingly, the cluster contains the Mycobacteriales-specific components of the pathway identified in the previous section, while the ancestral components remain outside the cluster. The genes encoding the enzymes for Rha-GlcNAc-PP-C50 synthesis (*wecA*, *wbbL*, and *rmlD*), which derive from ancestral Gram-positive cell wall polysaccharide biosynthesis, are absent from the cluster. However, in some Mycobacteriales, like *M. tuberculosis* we observed that *wbbL*, *rmlD* and *lcp1* are clustered together with *manB* (*rv3264c*), encoding a mannose-1-phosphate guanylyltransferase. This enzyme is required for the synthesis of lipoglycans including lipomannan and lipoarabinomannan (Besra et al., 1997; Taj et al., 2022), suggesting that the machineries for the biosynthesis of these glycoconjugates and arabinogalactan have shared components. Similarly, the FAS-I and FAS-II genes, corresponding to conserved fatty acid biosynthesis pathways, are located elsewhere in the genome. In contrast, the cluster contains most genes required for the Mycobacteriales-specific steps: the incorporation of Galf units onto Rha-GlcNAc-PP-C50 (*glfT1*, *glfT2*) and its translocation to the periplasm (*rfbE* and *rfbD*), the biosynthesis of DPA (*ubiA*, *Rv3807c*, *dprE1*, *dprE2*) and its translocation (*Rv3789*), the incorporation of Araf residues to branch the arabinogalactan (*aftA*, *aftB*), and the condensation of mycolic acids (*fadD32*, *pks13*) and their attachment to arabinogalactan (*fbpAD*, encoding mycolyltransferases of the Ag85 complex (Belisle et al., 1997)). Additional components of the conserved cluster include *glf*, involved in UDP-Galf synthesis, and *accD4*, required for the carboxylation step preceding mycolic acid condensation. Some lineages also contain *fadE35* homologues within this region.

**Figure 3.**
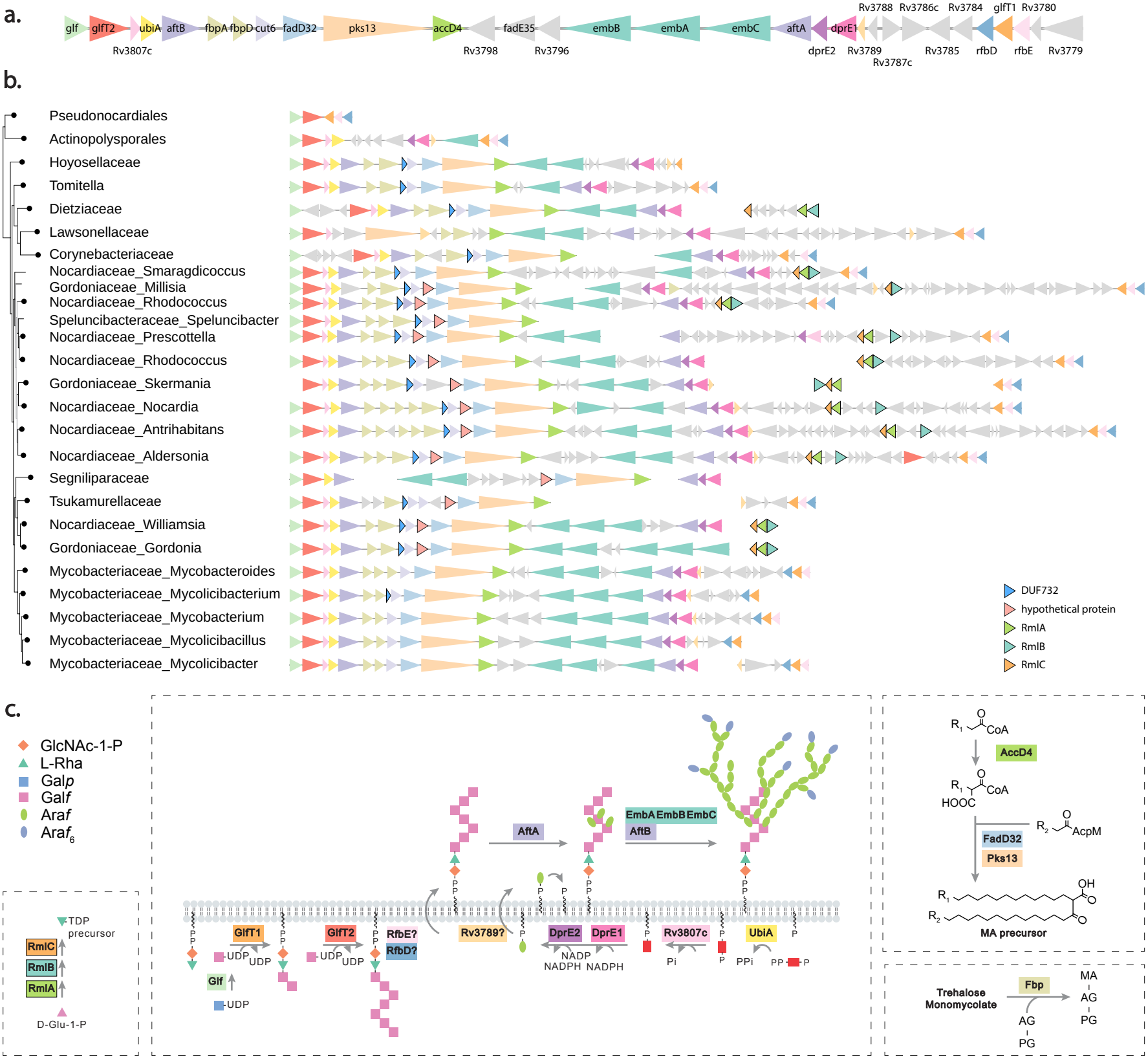
Organization and conservation of mycomembrane biosynthetic gene clusters across Mycobacteriales. a) Organization of the mycomembrane biosynthetic gene cluster in *M. tuberculosis*. Genes are color-coded according to the biosynthetic modules highlighted in c, while neighboring genes not assigned to these modules are shown in gray. b) Synteny of homologous genomic regions across representative genomes of Mycobacteriales and the related orders Pseudonocardiales and Actinopolysporales, arranged according to the reference phylogeny. Conserved genes are colored as in a, whereas other genes are shown in gray. DUF732-containing proteins, hypothetical proteins, and rmlA, rmlB, and rmlC, which are not present in the *M. tuberculosis* cluster, are indicated with a black border, as shown in the legend. Branches with ultrafast bootstrap support values below 80 are shown in gray. Monophyletic clades were collapsed into single branches and are indicated by circles at the tips. The complete analysis is shown in Supplementary Figure 2. c) Schematic representation of the portions of the arabinogalactan and mycolic acid biosynthesis pathways encoded in the conserved gene cluster.

A few Mycobacteriales-specific genes are consistently found outside the cluster. The gene *aftC*, involved in arabinan branching, and *Rv2509* (*cmrA*), which catalyzes the final reduction step in mycolic acid maturation, are located elsewhere in all lineages examined. The reason for their exclusion from the cluster is unclear, but may reflect different regulatory requirements or later evolutionary acquisition. The *emb* genes, involved in arabinan polymerization, and the *fbp* genes encoding the Ag85 mycolyltransferases are present within the cluster but vary in copy number across lineages. For the *emb* family, this variation is consistent with known functional specialization of paralogs (Escuyer et al., 2001; Goude et al., 2009; N. Zhang et al., 2003). For the *fbp* family, the observed copy number differences may reflect lineage-specific diversification of mycolyltransferase repertoires, although the functional consequences of this variation remain to be established. We also identified conserved genes of unknown function within the cluster that represent candidates for novel mycomembrane biosynthetic components. These include *cut6* (*Rv3802c* in *M. tuberculosis*), a gene encoding a protein with domain DUF732 located upstream of *cut6* in most lineages (though absent in some Mycobacteriaceae genera like Mycobacterium) and a gene of unknown function located downstream of *cut6*, also absent in some Mycobacteriaceae genera. The consistent presence of these genes within the cluster across most Mycobacteriales lineages strongly suggests they play important roles in mycomembrane biosynthesis that remain to be characterized. In particular, the *cut6* was reported before as a phospholipase/thioesterase involved in the mycolic acid biosynthesis (Crellin et al., 2010; Parker et al., 2009). Several additional lineage-specific genes were identified within the cluster, which may contribute to the diversity in mycomembrane composition observed across Mycobacteriales.

Outside the mycomembrane cluster, we identified smaller conserved gene clusters in Actinobacteria. The *rmlABC* genes involved in L-rhamnose biosynthesis in some cases form a separate cluster, and groups of fatty acid biosynthesis genes were observed clustered (*fabH*, *fabD* and *kas*, and separately *mabA*, *inhA*). The separate clustering of these ancestral pathway components is consistent with their distinct evolutionary origins and possibly different regulatory requirements. The preferential clustering and conserved organization of genes involved in mycomembrane-specific biosynthetic steps suggest that the emergence of this envelope was accompanied by the assembly and long-term maintenance of a specialized biosynthetic gene cluster.

### Gene family expansions drove the diversification of the mycomembrane

The preceding sections established that the mycomembrane was built upon ancestral bacterial pathways and that its core biosynthetic genes are organized in a conserved cluster. However, neither the pathway reconstruction nor the cluster analysis fully explains the variation in arabinogalactan molecules, and in mycolic acid length, unsaturation, and chemical modification observed across Mycobacteriales lineages (Figure 1a). To investigate the origins of these genes, and the genetic basis of this variation, we performed phylogenetic analyses of individual gene families, distinguishing between single-copy genes shared with non-Mycobacteriales actinobacteria and multi-copy families whose expansion correlates with increased mycomembrane complexity.

We first reconstructed phylogenies of WecA (Figure 4a), involved in the first committed step of arabinogalactan biosynthesis, and InhA (Figure 4b), the enoyl-ACP reductase of the FAS-II system. Both genes are present as single copies across most actinobacterial lineages, including those that lack a mycomembrane, and in both cases the gene phylogenies are congruent with the species tree. This supports the inference that these enzymes were not acquired through horizontal transfer but inherited from actinobacterial ancestors, where they served different functions: WecA in the biosynthesis of cell wall glycopolymers and InhA in membrane phospholipid production. Their recruitment into mycomembrane biosynthesis thus represents functional repurposing of pre-existing enzymatic activities rather than *de novo* gene acquisition, consistent with the model proposed above.

**Figure 4.**
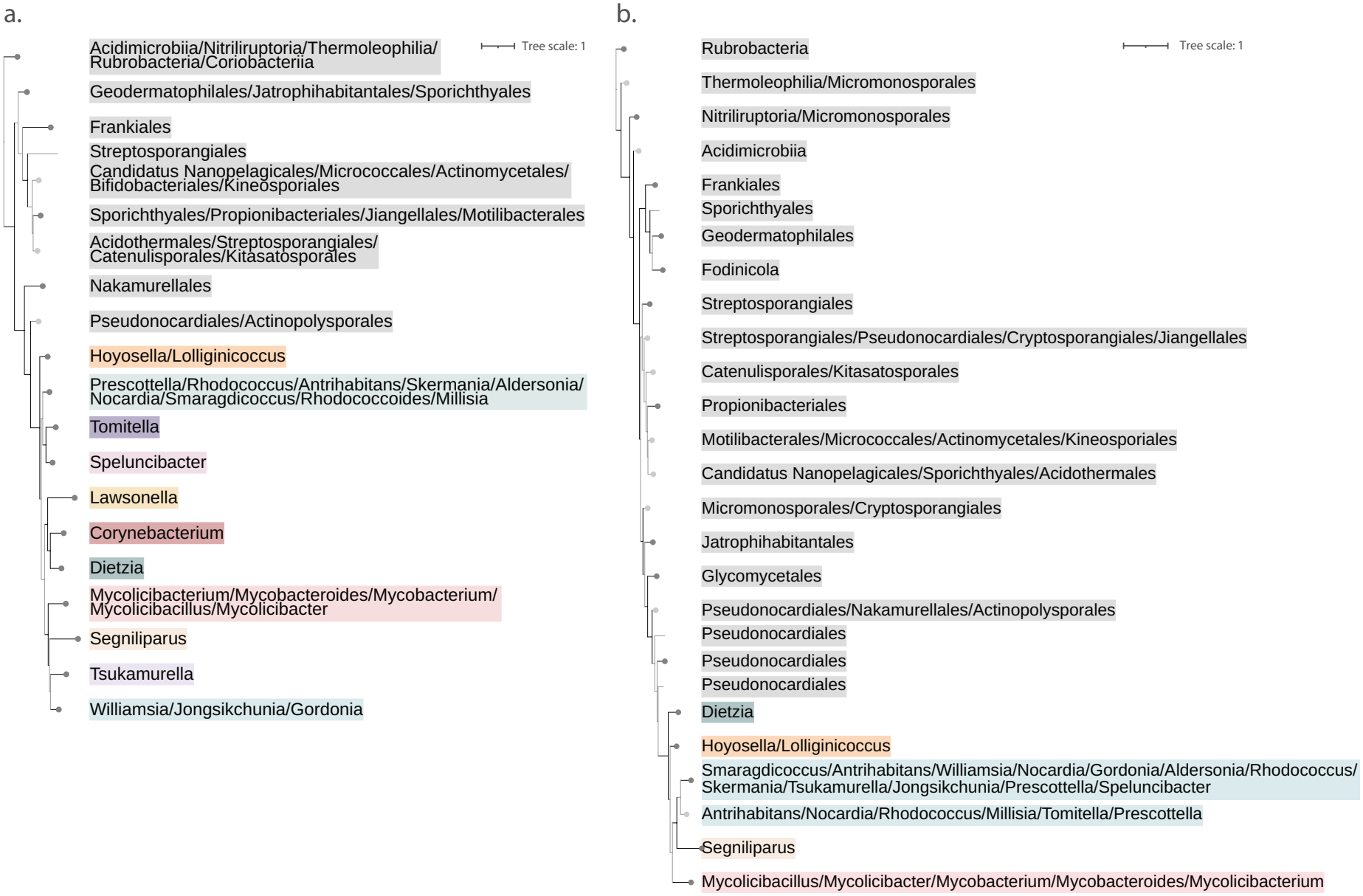
Maximum likelihood phylogenies of vertically inherited enzymes in Actinobacteria a) WecA and b) InhA. Genera belonging to the order Mycobacteriales are shown in different colors, while other orders are shown in gray. Monophyletic clades were collapsed into single branches and are indicated by circles at the tips. Branches with UFB<80 are shown in gray. The complete phylogenies are shown in Supplementary Figures 3-4.

In contrast to these conserved single-copy genes, several gene families directly associated with mycomembrane structural diversity are present in multiple copies that vary across lineages. For mycolic acid biosynthesis, we analyzed three such families (Figure 5a-c). Kas proteins (β-ketoacyl-ACP synthases of the FAS-II system) show a pattern of lineage-specific expansion: in *M. tuberculosis*, KasA and KasB play distinct roles in the FAS-II system, with KasA catalyzing initial condensation cycles and KasB extending chains to their full length (Marrakchi et al., 2014; Pawełczyk & Kremer, 2015; Lanéelle et al., 2013; V. Singh et al., 2011). However, *kas* copy number varies independently of mycolic acid chain length across Mycobacteriales (Figure 5a and Figure 1). Several Mycobacteriaceae retain a single *kas* homologue despite producing long mycolates, while independent *kas* duplications are observed in Mycobacteriaceae, Nocardiaceae, Segniliparaceae and Speluncibacteraceae. Together, these patterns indicate that the evolution of meromycolate chain length cannot be attributed simply to changes in *kas* copy number. The phylogeny of Kas is overall congruent with the Actinobacteria species tree, compatible with the vertical inheritance of this gene, and the loss of the FAS-II system in the Corynebacteriaceae, Dietziaceae and Lawsonellaceae reported in the previous section.

**Figure 5.**
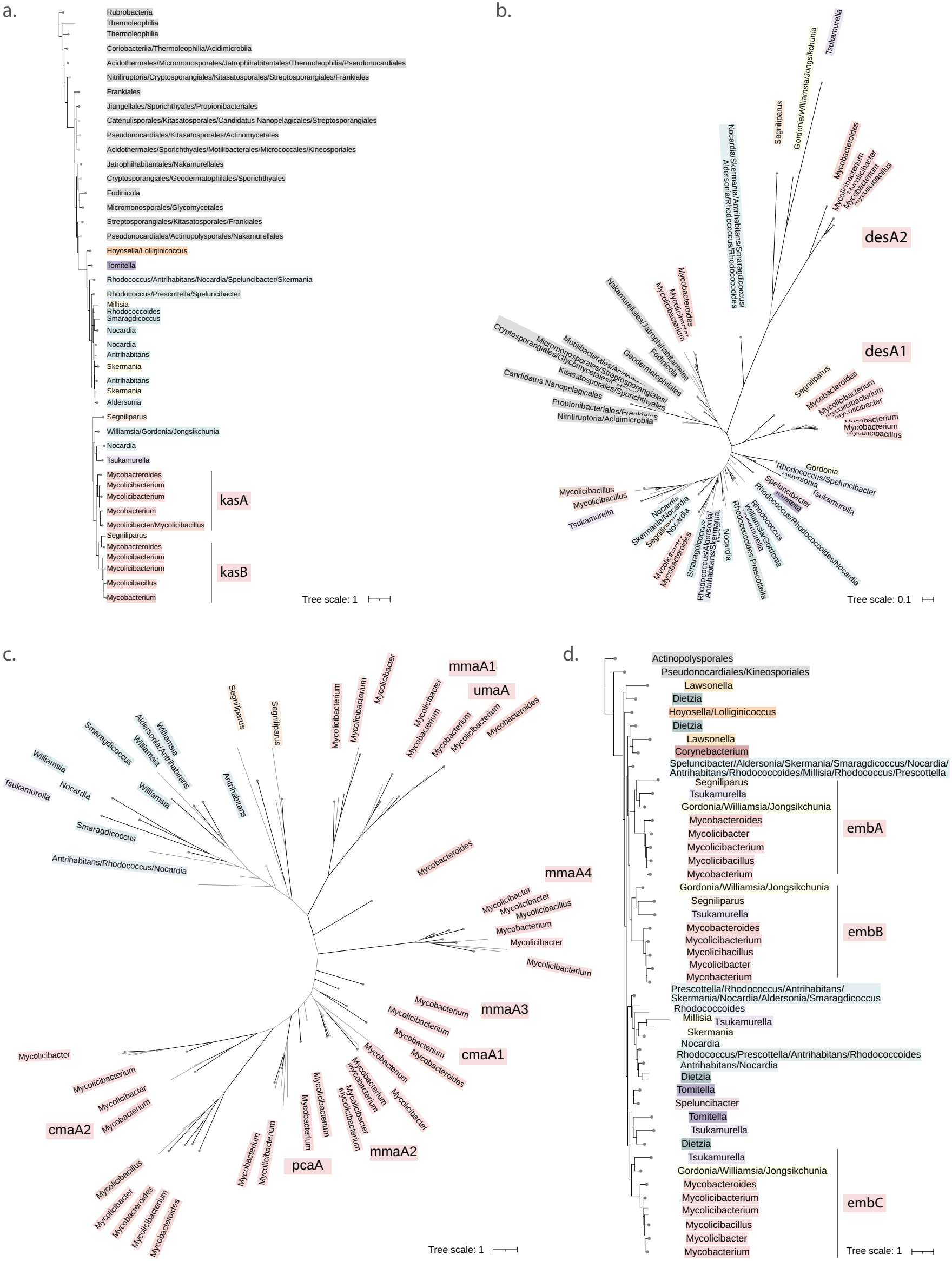
Maximum likelihood phylogenies of duplicated enzymes in Actinobacteria a) Kas, b) Des, c) methyltransferases, d) Emb. Paralogs from *Mycobacterium tuberculosis* are labeled next to the corresponding clades. Genera belonging to the order Mycobacteriales are shown in different colors, while other orders are shown in gray. Monophyletic clades were collapsed into single branches and are indicated by circles at the tips. Branches with UFB<80 are shown in gray. The complete phylogenies are shown in Supplementary Figures 5-8.

Desaturases associated with mycolic acid biosynthesis, including DesA1 and DesA2 (Bailo et al., 2022; A. Singh et al., 2016), also underwent lineage-specific expansions, particularly in Mycobacteriaceae (Figure 5b). Their diversification may have contributed to the introduction of double bonds at different positions along the meromycolate chain. The Des proteins of the Mycobacteriales appear to be of actinobacterial origin and to have diversified through multiple duplication events within the order. But the most extensive expansion involves the mycolic acid methyltransferases and cyclopropane synthases, which define mycolic acid subclasses through cyclopropanation, methyl branching, and methoxy or keto group introduction (Marrakchi et al., 2014). Our phylogeny reveals that these enzymes form a single gene family with a basal set of paralogs shared across mycolic acid–producing families, but a large clade comprising *mmaA1*–*mmaA4*, *cmaA1*, *cmaA2*, *pcaA*, and *umaA* is exclusive to Mycobacteriaceae (Figure 5c). This expansion is associated with the extensive chemical diversification of mycolic acids in the family, including methoxy- and keto-mycolate subclasses and multiple cyclopropane modifications (Marrakchi et al., 2014). The desaturase and methyltransferase expansions are probably functionally coordinated, as a greater number of desaturases provides double bond substrates at various positions, which the expanded methyltransferase repertoire then modifies into diverse functional groups.

For arabinogalactan biosynthesis, the Emb arabinosyltransferases also display copy number variation. In *M. tuberculosis*, EmbA and EmbB act on arabinogalactan while EmbC acts on lipoarabinomannan (Escuyer et al., 2001; N. Zhang et al., 2003). Our phylogeny indicates that the Emb family expanded through tandem duplication, consistent with the adjacent positioning of *emb* gene copies within the conserved mycomembrane cluster described in the previous section (Figure 5d). The phylogeny suggests that an ancestral *emb* gene already present in the Actinopolysporales and Pseudonocardiales, was duplicated twice during the diversification of the Mycobacteriales, and inherited mainly vertically. The repeated expansion of Emb within the biosynthetic cluster is consistent with the evolution of specialized arabinosyltransferase functions and may have contributed to diversification of arabinan-containing envelope glycoconjugates.

Together, these results show that the structural diversity of the mycomembrane is generated by the expansion and functional divergence of specific gene families, most prominently in Mycobacteriaceae, while the core biosynthetic machinery remains conserved across the order.

## Discussion

Our analysis identifies three major processes that shaped the evolution of the mycomembrane: the recruitment of ancestral biosynthetic pathways, the assembly and conservation of a specialized biosynthetic gene cluster, and lineage-specific gene family expansion and loss associated with structural diversification. This framework has direct implications for drug development, surrogate species selection, and our understanding of how bacteria build novel cellular structures.

The recruitment of pre-existing components for new functions is a recurring theme in the evolution of complex cellular structures. The mycomembrane illustrates this clearly: the rhamnose biosynthesis machinery used to build the arabinogalactan linker derives from conserved Gram-positive cell wall polysaccharide biosynthesis, and the FAS-II system that produces and elongates meromycolate chains was originally dedicated to *de novo* membrane phospholipid biosynthesis. The partial arabinogalactan biosynthetic capacity identified in Pseudonocardiales and Actinopolysporales suggests that the common ancestor of these orders and the Mycobacteriales may have produced a simpler galactan-based cell wall polymer, representing an evolutionary intermediate. Experimental characterization of the cell envelope in these lineages could test this hypothesis.

The organization of Mycobacteriales-specific genes into a single conserved cluster, while ancestral components remain elsewhere in the genome, strongly suggests that the core innovations defining the mycomembrane were assembled as a coordinated genetic unit, facilitating co-regulation and co-inheritance. This logic is analogous to what has been observed for peptidoglycan and lipopolysaccharide biosynthesis gene clusters in other bacterial lineages (Megrian et al., 2022; Taib et al., 2020). The identification of conserved genes of unknown function within the cluster, including *cut6* and a DUF732-domain protein, indicates that the biosynthetic pathway is not yet fully characterized and suggests new candidates for functional investigation and potential drug targets.

The chemical diversity of the mycomembrane reflects both gene family expansions and losses of biosynthetic functions. While conserved single-copy genes generally encode core biosynthetic steps, lineage-specific duplications and losses have reshaped the machinery involved in mycolic acid elongation and modification. A striking example is the reduction of FAS-II in the clade comprising Dietziaceae, Corynebacteriaceae, and Lawsonellaceae, associated with the production of shorter mycolic acids. Conversely, Mycobacteriaceae exhibit a major expansion of mycolic acid methyltransferases and cyclopropane synthases, associated with methoxy- and keto-mycolates and extensive cyclopropanation. Kas underwent independent duplications in Mycobacteriaceae, Nocardiaceae, Segniliparaceae, and Speluncibacteraceae, leading to complex interplay between copy number and meromycolate chain length. Together, these patterns suggest that mycomembrane diversification involved both the reduction of ancestral biosynthetic pathways and the independent expansion and specialization of specific gene families.

These evolutionary distinctions have direct therapeutic relevance. Enzymes of the conserved core, particularly those encoded within the mycomembrane cluster such as Pks13, FadD32 and DprE1 are present across almost all mycomembrane-bearing lineages and represent robust broad-spectrum targets. The lineage-specific methyltransferases and desaturases of Mycobacteriaceae, while important for virulence, are absent from other families and could serve as targets for selective interventions against tuberculosis.

Our framework also informs surrogate species selection. *Corynebacterium glutamicum* retains the core cluster but lacks FAS-II, making it suitable for studies of arabinogalactan biosynthesis and mycolic acid condensation but not meromycolate chain elongation. Fast-growing Mycobacteriaceae such as *Mycolicibacterium smegmatis* retain the complete FAS-II machinery and the Mycobacteriaceae-specific methyltransferase expansion, and are therefore more appropriate for studying chain elongation and mycolate modification.

The case of *Lawsonella clevelandensis,* which lacks both FAS-I and FAS-II yet reportedly produces mycolic acids (Bell et al., 2016), is particularly intriguing. As a commensal of lipid-rich skin sites, this organism may acquire fatty acid precursors from its environment, a strategy reminiscent of the metabolic dependencies observed in other host-associated bacteria with reduced genomes. If confirmed, this would represent an unusual case of environmentally supplied building blocks being incorporated into a complex cell envelope structure through condensation of two fatty acids. This observation raises the possibility that the availability of exogenous fatty acids may influence the dependence of mycolic acid biosynthesis on endogenous fatty acid synthesis pathways. Interestingly, *M. tuberculosis* can assimilate host-derived fatty acids, triglycerides and cholesterol during infection, and lipid metabolism is important for its survival and persistence in the host (Daniel et al., 2011; Lee et al., 2013; Muñoz-Elías & McKinney, 2005). It is therefore tempting to speculate that precursor scavenging in lipid-rich environments might partially compensate for the inhibition of FAS-I or FAS-II in some Mycobacteriales.

The evolutionary trajectory of the mycomembrane, from pathway repurposing to cluster consolidation and subsequent diversification, provides a general model for how bacteria evolve complex cellular structures by building upon existing molecular components. At the core of this process, we identify a conserved biosynthetic gene cluster comprising *glf*, *glfT1/2*, *rfbD/E*, *ubiA*, *rv3807c*, *dprE1/2*, *rv3789*, *aftA/B*, *emb*, *fbp*, *cut6*, *fadD32*, *pks13*, and *accD4*, which we propose as the minimal evolutionary toolkit for mycomembrane biogenesis. The therapeutic relevance of this conserved machinery is reflected in its overlap with known and emerging antitubercular drug targets (Figure 6). Several drugs currently used to treat tuberculosis interfere with mycomembrane biosynthesis, including isoniazid and ethionamide through InhA (Banerjee et al., 1994), ethambutol through EmbAB (L. Zhang et al., 2020), and pretomanid and delamanid through DprE2 (Abrahams et al., 2023). Moreover, several components of the minimal toolkit, including DprE1 (Gao et al., 2026; Hariguchi et al., 2020; Makarov et al., 2009), Pks13 (Aggarwal et al., 2017; Krieger et al., 2025), FadD32 (Stanley et al., 2013), and the Ag85 mycolyltransferases (Favrot et al., 2013), are targeted by compounds in clinical trials or preclinical development. This correspondence highlights the importance of understanding the evolutionary conservation and diversification of mycomembrane biosynthesis for the identification of new therapeutic targets.

**Figure 6.**
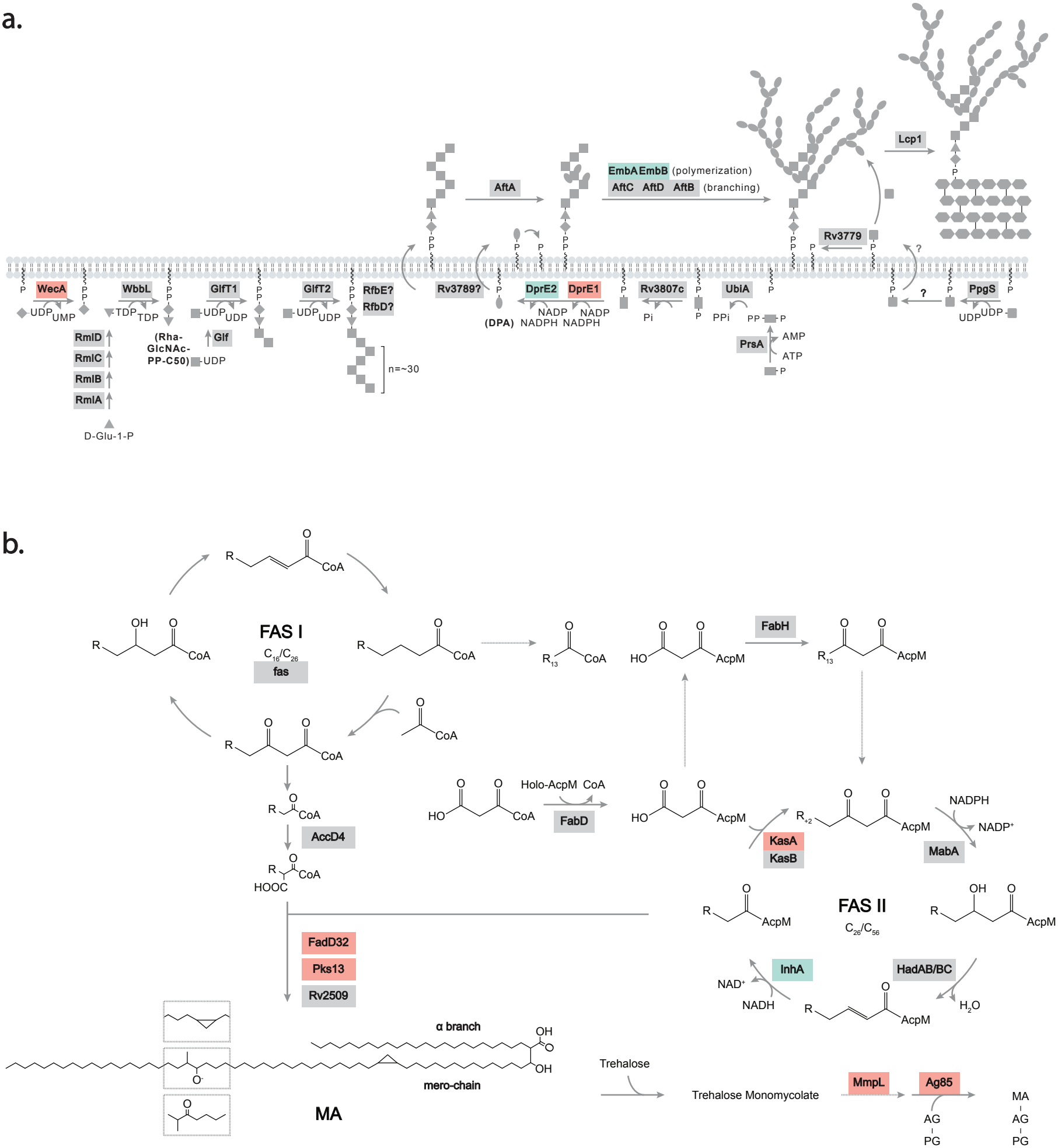
Antitubercular drug targets involved in arabinogalactan and mycolic acid biosynthesis. a) Schematic representation of arabinogalactan biosynthesis and assembly. b) Major steps of mycolic acid biosynthesis, including fatty acid elongation, mycolate condensation, transport, and transfer to arabinogalactan. Proteins highlighted in green are targets of drugs currently used to treat tuberculosis, while those highlighted in red are targets of compounds investigated in clinical trials or preclinical studies. AG, arabinogalactan; MA, mycolic acids; PG, peptidoglycan; TMM, trehalose monomycolate; DPA, decaprenylphosphoryl-arabinose.

## Materials and Methods

### Database assembly

To investigate the diversity and evolution of mycomembrane biosynthesis across the Mycobacteriales, we assembled a genome database comprising representative species from all described genera within the order Mycobacteriales, as well as representatives of all other actinobacterial orders. For each mycobacterial genus, we selected up to 10 species (if available), and for the other actinobacterial orders, we selected up to 5 genomes. Genomes were downloaded from the NCBI RefSeq and GenBank databases (Sayers et al., 2026). For taxa represented by few described species, multiple available genome assemblies were retained to improve sampling within these lineages. Preference was given to reference genomes, and to complete or chromosome-level assemblies. The final database comprised 176 genomes representing 27 Mycobacteriales genera and 122 additional actinobacterial taxa (Tables 1 and 2).

### Homology searches and mapping

We compiled a list of 58 proteins involved in the biosynthesis of arabinogalactan and mycolic acids based on the characterized pathways in Mycobacterium tuberculosis H37Rv according to the KEGG database (Kanehisa & Goto, 2000) (Tables 1 and 2). The selected proteins cover the major characterized reactions involved in arabinogalactan assembly, mycolic acid biosynthesis, and the transfer of envelope components. To detect homologues across all genomes in our database, we employed an iterative hidden Markov model (HMM)-based search strategy. Initial HMM profiles were built using HMMBUILD from the HMMER suite (Eddy, 2011) (v3.3) from seed alignments comprising representatives of each protein family obtained from InterPro (Paysan-Lafosse et al., 2023). These profiles were used to perform a first round of searches against all predicted proteomes using HMMSEARCH with a permissive e-value threshold (< 0.1). Retrieved sequences were aligned with MAFFT (Katoh & Standley, 2013) (v7.407) using the L-INS-I strategy, and preliminary maximum-likelihood trees were inferred to identify and remove false positives. Curated alignments were then used to construct refined HMM profiles with broader taxonomic coverage. A second round of searches was carried out using these improved profiles with a stricter e-value cutoff (<1e-6), enabling sensitive detection of distant homologues, including those in non-Mycobacteriales actinobacteria. All hits were manually verified by inspecting domain architecture, alignment quality, and genomic context. Homologue assignments were further curated by iterative reconstruction and inspection of individual gene phylogenies, including the evaluation of orthologous groups and lineage-specific duplications.

The presence or absence of each of the 58 target proteins was mapped onto a reference phylogeny of the Actinobacteria with the iTOL platform (Letunic & Bork, 2024). Mycolic acid structural traits (chain length, number of unsaturations, and chemical modifications) were extracted from the literature (Marrakchi et al., 2014) and mapped onto the same phylogeny to examine their concordance with the genomic data.

### Reconstruction of the mycomembrane biosynthetic gene cluster

To identify conserved gene clusters associated with mycomembrane biosynthesis, we searched for genomic regions containing at least three of the 58 target genes separated by no more than five intervening genes, using MacSyFinder (Néron et al., 2023) with custom models adapted to our protein set. The custom MacSyFinder models and their parameters are provided with the analysis files. For each identified cluster, gene content and gene order were recorded and compared across all genomes. The conservation of gene neighborhood was assessed by extracting the sequences of all genes within and flanking the identified clusters (up to ten genes upstream and downstream of the cluster boundaries). These flanking sequences were clustered into protein families using MMseqs2 (Steinegger & Söding, 2017), and the taxonomic distribution of each family was analysed to identify additional conserved components of potential functional relevance.

### Phylogenetic analyses

Individual gene trees were reconstructed for each of the 58 target proteins. For each protein family, homologous sequences were aligned using MAFFT (Katoh & Standley, 2013) (v7.407) with the L-INS-I option, and trimmed with trimAl (Capella-Gutiérrez et al., 2009) to remove non-informative positions (-gt 0.2). Maximum-likelihood trees were inferred with IQ-TREE (Wong et al., 2025) (v3.1.0) using ModelFinder Plus to determine the best-fitting substitution model for each dataset, with branch support assessed by ultrafast bootstrap approximation from 5.000 replicates.

Gene tree topologies were compared with the species phylogeny to distinguish vertical inheritance from potential horizontal gene transfer events, and to determine whether observed duplications are shared across lineages or arose independently.

The reference phylogeny of the Actinobacteria and Mycobacteriales was inferred from a concatenated alignment of proteins RpoB and RpoC, conserved single-copy marker proteins present in more than 90% of the analysed genomes. For each marker, orthologues were identified as explained above, aligned with MAFFT (Katoh & Standley, 2013) (L-INS-I), and trimmed with trimAl (Capella-Gutiérrez et al., 2009). The individual alignments were concatenated into a supermatrix of 2493 amino acid positions and 271 taxa. The maximum-likelihood tree was inferred with IQ-TREE using the PMSF approach and ultrafast bootstrap support from 10.000 replicates.

## Funding

This work was supported in part by grants from the Agence Nationale de la Recherche (ANR, France), contracts ANR-18-CE11-0017 (P.M.A.), ANR-22-CE18-0022 (H.M.) and ANR-21-CE11-0003 (A.M.W.), and by institutional grants from the Institut Pasteur – including the Calmette-Yersin Internship Grant (D.M.) –, the CNRS, and Université Paris Cité. We acknowledge the help of the HPC Core Facility of the Institut Pasteur for this work.

## Author contributions

D.M., A.M.W. and P.M.A. conceived the study. D.M. designed and performed all analyses and wrote the manuscript. H.M. advised on the biochemical aspects of the pathways investigated. All authors contributed to the discussion and interpretation of the results, reviewed and edited and approved the final manuscript.

## Competing interests

The authors declare no competing interests.

## Data availability

All data used to produce the results are provided as supporting data and can be found in https://data.mendeley.com/preview/g5ddfytzpf?a=15cb16a4-7ee7-4337-936e-45ec346ff374.

## Notes

https://data.mendeley.com/preview/g5ddfytzpf?a=15cb16a4-7ee7-4337-936e-45ec346ff374

### Competing Interest Statement

The authors have declared no competing interest.

