## Supplementary Figures for "The minimal toolkit for building a Mycobacteriales cell envelope"


Daniela Megrian
*Institut Pasteur de Montevideo, Bioinformatics Unit, 11200, Montevideo, Uruguay*
*Institut Pasteur, CNRS UMR 3528, Université Paris Cité, Structural Microbiology Unit, F-75015, Paris, France*

Hedia Marrakchi
*Institut de Pharmacologie et de Biologie Structurale, IPBS, Université de Toulouse, CNRS, 205 route de Narbonne, Toulouse Cedex 4, F31077, France*

Pedro Alzari
*Institut Pasteur, CNRS UMR 3528, Université Paris Cité, Structural Microbiology Unit, F-75015, Paris, France*

Anne Marie Wehenkel
*Institut Pasteur, CNRS UMR 3528, Université Paris Cité, Bacterial Cell Cycle Mechanisms Unit, F-75015, Paris, France*


### Contents

Supplementary Figures S1–S8

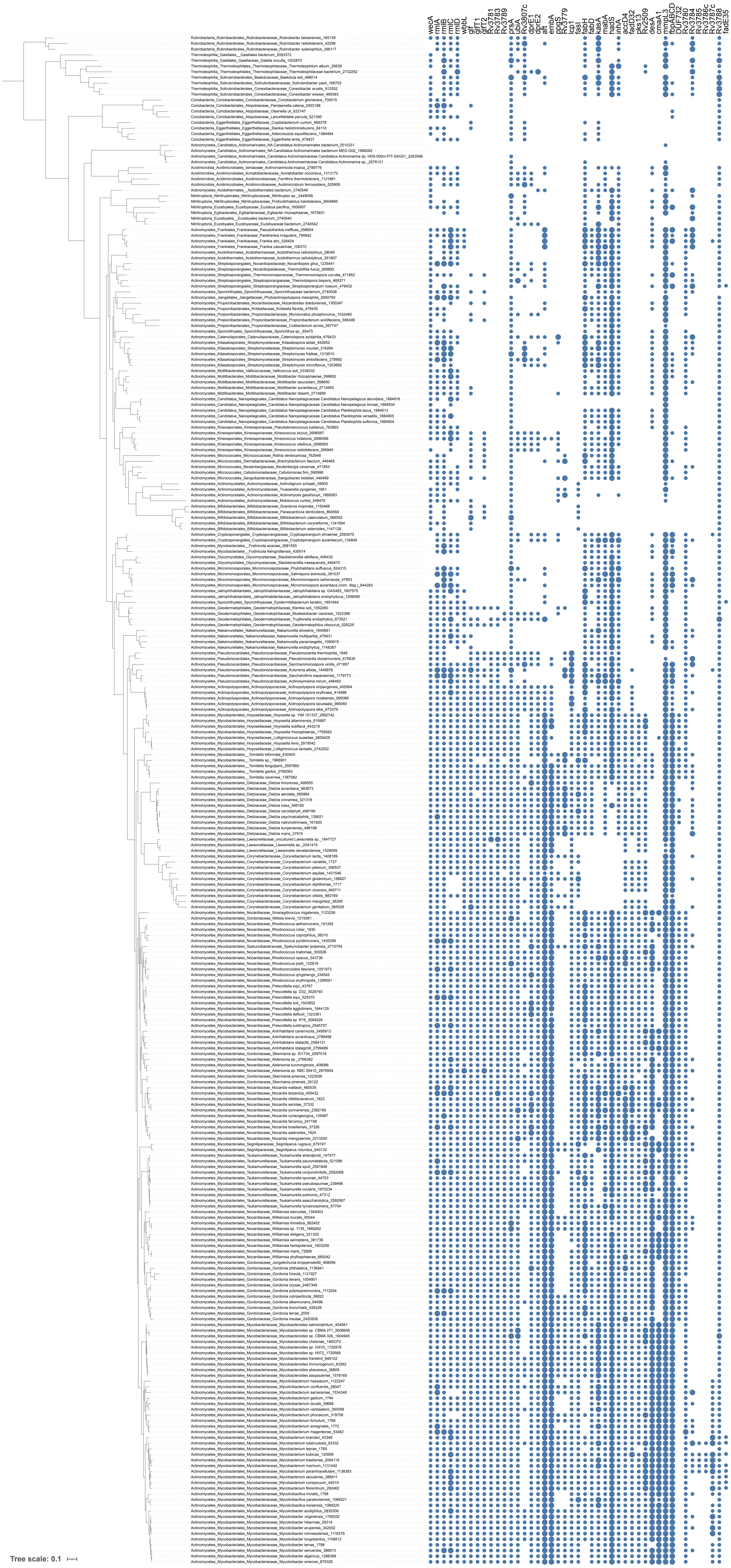

wecA
rmlA
rmlB
rmlC
rmlD
wbbL
glf
glfT1
glfT2
Rv3781
Rv3783
Rv3789
prsA
ubiA
Rv3807c
dprE1
dprE2
aft
embA
ppgS
Rv3779
lcp1
fasI
fabH
fabD
kasA
mabA
hadS
inhA
accD4
fadD32
pks13
Rv2509
desA
cmaA1
mmpL3
fbpABCD
DUF732
Rv3780
Rv3784
Rv3785
Rv3786c
Rv3787c
Rv3788
fadE35
Rubrobacteria_Rubrobacterales_Rubrobacteraceae_Rubrobacter taiwanensis_185139
Rubrobacteria_Rubrobacterales_Rubrobacteraceae_Rubrobacter radiotolerans_42256
Rubrobacteria_Rubrobacterales_Rubrobacteraceae_Rubrobacter xylanophilus_266117
Thermoleophilia_Gaiellales__Gaiellales bacterium_2093372
Thermoleophilia_Gaiellales_Gaiellaceae_Gaiella occulta_1002870
Thermoleophilia_Thermoleophilales_Thermoleophilaceae_Thermoleophilum album_29539
Thermoleophilia_Thermoleophilales_Thermoleophilaceae_Thermoleophilaceae bacterium_2732252
Thermoleophilia_Solirubrobacterales_Baekduiaceae_Baekduia soli_496014
Thermoleophilia_Solirubrobacterales_Solirubrobacteraceae_Solirubrobacter pauli_166793
Thermoleophilia_Solirubrobacterales_Conexibacteraceae_Conexibacter arvalis_912552
Thermoleophilia_Solirubrobacterales_Conexibacteraceae_Conexibacter woesei_469383
Coriobacteriia_Coriobacteriales_Coriobacteriaceae_Coriobacterium glomerans_700015
Coriobacteriia_Coriobacteriales_Atopobiaceae_Parolsenella catena_2003188
Coriobacteriia_Coriobacteriales_Atopobiaceae_Olsenella uli_633147
Coriobacteriia_Coriobacteriales_Atopobiaceae_Lancefieldella parvula_521095
Coriobacteriia_Eggerthellales_Eggerthellaceae_Cryptobacterium curtum_469378
Coriobacteriia_Eggerthellales_Eggerthellaceae_Slackia heliotrinireducens_84110
Coriobacteriia_Eggerthellales_Eggerthellaceae_Adlercreutzia equolifaciens_1384484
Coriobacteriia_Eggerthellales_Eggerthellaceae_Eggerthella lenta_479437
Actinomycetes_Candidatus_Actinomarinales_NA Candidatus Actinomarinales bacterium_2510331
Actinomycetes_Candidatus_Actinomarinales_NA Candidatus Actinomarinales bacterium MED-G02_1986262
Actinomycetes_Candidatus_Actinomarinales_Candidatus Actinomarinaceae Candidatus Actinomarina sp. HD9-500m-PIT-SAG01_2283596
Actinomycetes_Candidatus_Actinomarinales_Candidatus Actinomarinaceae Candidatus Actinomarina sp._2578121
Acidimicrobiia_Acidimicrobiales_Iamiaceae_Actinomarinicola tropica_2789776
Acidimicrobiia_Acidimicrobiales_Ilumatobacteraceae_Ilumatobacter coccineus_1313172
Acidimicrobiia_Acidimicrobiales_Acidimicrobiaceae_Ferrithrix thermotolerans_1121881
Acidimicrobiia_Acidimicrobiales_Acidimicrobiaceae_Acidimicrobium ferrooxidans_525909
Actinomycetes_Acidothermales__Acidothermales bacterium_2740546
Nitriliruptoria_Nitriliruptorales_Nitriliruptoraceae_Nitriliruptor sp._2448056
Nitriliruptoria_Nitriliruptorales_Nitriliruptoraceae_Profundirhabdus halotolerans_2604685
Nitriliruptoria_Euzebyales_Euzebyaceae_Euzebya pacifica_1608957
Nitriliruptoria_Egibacterales_Egibacteraceae_Egibacter rhizosphaerae_1670831
Nitriliruptoria_Euzebyales__Euzebyales bacterium_2740540
Nitriliruptoria_Euzebyales_Euzebyaceae_Euzebyaceae bacterium_2740542
Actinomycetes_Frankiales_Frankiaceae_Pseudofrankia inefficax_298654
Actinomycetes_Frankiales_Frankiaceae_Parafrankia irregularis_795642
Actinomycetes_Frankiales_Frankiaceae_Frankia alni_326424
Actinomycetes_Frankiales_Frankiaceae_Frankia casuarinae_106370
Actinomycetes_Acidothermales_Acidothermaceae_Acidothermus cellulolyticus_28049
Actinomycetes_Acidothermales_Acidothermaceae_Acidothermus cellulolyticus_351607
Actinomycetes_Streptosporangiales_Nocardiopsidaceae_Nocardiopsis gilva_1235441
Actinomycetes_Streptosporangiales_Nocardiopsidaceae_Thermobifida fusca_269800
Actinomycetes_Streptosporangiales_Thermomonosporaceae_Thermomonospora curvata_471852
Actinomycetes_Streptosporangiales_Streptosporangiaceae_Thermobispora bispora_469371
Actinomycetes_Streptosporangiales_Streptosporangiaceae_Streptosporangium roseum_479432
Actinomycetes_Sporichthyales_Sporichthyaceae_Sporichthyaceae bacterium_2740536
Actinomycetes_Jiangellales_Jiangellaceae_Phytoactinopolyspora mesophila_2650750
Actinomycetes_Propionibacteriales_Nocardioidaceae_Nocardioides dokdonensis_1300347
Actinomycetes_Propionibacteriales_Kribbellaceae_Kribbella flavida_479435
Actinomycetes_Propionibacteriales_Propionibacteriaceae_Microlunatus phosphovorus_1032480
Actinomycetes_Propionibacteriales_Propionibacteriaceae_Propionibacterium acidifaciens_556499
Actinomycetes_Propionibacteriales_Propionibacteriaceae_Cutibacterium acnes_267747
Actinomycetes_Sporichthyales_Sporichthyaceae_Sporichthya sp._65475
Actinomycetes_Catenulisporales_Catenulisporaceae_Catenulispora acidiphila_479433
Actinomycetes_Kitasatosporales_Streptomycetaceae_Kitasatospora setae_452652
Actinomycetes_Kitasatosporales_Streptomycetaceae_Streptomyces noursei_316284
Actinomycetes_Kitasatosporales_Streptomycetaceae_Streptomyces fradiae_1319510
Actinomycetes_Kitasatosporales_Streptomycetaceae_Streptomyces ambofaciens_278992
Actinomycetes_Kitasatosporales_Streptomycetaceae_Streptomyces microflavus_1303692
Actinomycetes_Motilibacterales_Vallicoccaceae_Vallicoccus soli_2339232
Actinomycetes_Motilibacterales_Motilibacteraceae_Motilibacter rhizosphaerae_598652
Actinomycetes_Motilibacterales_Motilibacteraceae_Motilibacter peucedani_598650
Actinomycetes_Motilibacterales_Motilibacteraceae_Motilibacter aurantiacus_2714955
Actinomycetes_Motilibacterales_Motilibacteraceae_Motilibacter deserti_2714956
Actinomycetes_Candidatus_Nanopelagicales_Candidatus Nanopelagicaceae Candidatus Nanopelagicus abundans_1884916
Actinomycetes_Candidatus_Nanopelagicales_Candidatus Nanopelagicaceae Candidatus Nanopelagicus limnae_1884634
Actinomycetes_Candidatus_Nanopelagicales_Candidatus Nanopelagicaceae Candidatus Planktophila lacus_1884913
Actinomycetes_Candidatus_Nanopelagicales_Candidatus Nanopelagicaceae Candidatus Planktophila versatilis_1884905
Actinomycetes_Candidatus_Nanopelagicales_Candidatus Nanopelagicaceae Candidatus Planktophila sulfonica_1884904
Actinomycetes_Kineosporiales_Kineosporiaceae_Pseudokineococcus lusitanus_763993
Actinomycetes_Kineosporiales_Kineosporiaceae_Kineococcus siccus_2696567
Actinomycetes_Kineosporiales_Kineosporiaceae_Kineococcus indalonis_2696566
Actinomycetes_Kineosporiales_Kineosporiaceae_Kineococcus vitellinus_2696565
Actinomycetes_Kineosporiales_Kineosporiaceae_Kineococcus radiotolerans_266940
Actinomycetes_Micrococcales_Micrococcaceae_Rothia dentocariosa_762948
Actinomycetes_Micrococcales_Dermabacteraceae_Brachybacterium faecium_446465
Actinomycetes_Micrococcales_Beutenbergiaceae_Beutenbergia cavernae_471853
Actinomycetes_Micrococcales_Cellulomonadaceae_Cellulomonas fimi_590998
Actinomycetes_Micrococcales_Sanguibacteraceae_Sanguibacter keddieii_446469
Actinomycetes_Actinomycetales_Actinomycetaceae_Actinotignum schaalii_59505
Actinomycetes_Actinomycetales_Actinomycetaceae_Trueperella pyogenes_1661
Actinomycetes_Actinomycetales_Actinomycetaceae_Actinomyces gaoshouyii_1960083
Actinomycetes_Actinomycetales_Actinomycetaceae_Mobiluncus curtisii_548479
Actinomycetes_Bifidobacteriales_Bifidobacteriaceae_Scardovia inopinata_1150468
Actinomycetes_Bifidobacteriales_Bifidobacteriaceae_Parascardovia denticolens_864564
Actinomycetes_Bifidobacteriales_Bifidobacteriaceae_Bifidobacterium catenulatum_566552
Actinomycetes_Bifidobacteriales_Bifidobacteriaceae_Bifidobacterium coryneforme_1341694
Actinomycetes_Bifidobacteriales_Bifidobacteriaceae_Bifidobacterium asteroides_1147128
Actinomycetes_Cryptosporangiales_Cryptosporangiaceae_Cryptosporangium phraense_2593070
Actinomycetes_Cryptosporangiales_Cryptosporangiaceae_Cryptosporangium aurantiacum_134849
Actinomycetes_Mycobacteriales__Fodinicola acaciae_2681555
Actinomycetes_Mycobacteriales__Fodinicola feengrottensis_435914
Actinomycetes_Glycomycetales_Glycomycetaceae_Stackebrandtia albiflava_406432
Actinomycetes_Glycomycetales_Glycomycetaceae_Stackebrandtia nassauensis_446470
Actinomycetes_Micromonosporales_Micromonosporaceae_Phytohabitans suffuscus_624315
Actinomycetes_Micromonosporales_Micromonosporaceae_Salinispora arenicola_391037
Actinomycetes_Micromonosporales_Micromonosporaceae_Micromonospora carbonacea_47853
Actinomycetes_Micromonosporales_Micromonosporaceae_Micromonospora aurantiaca (nom. illeg.)_644283
Actinomycetes_Jatrophihabitantales_Jatrophihabitantaceae_Jatrophihabitans sp. GAS493_1907575
Actinomycetes_Jatrophihabitantales_Jatrophihabitantaceae_Jatrophihabitans endophyticus_1206085
Actinomycetes_Sporichthyales_Sporichthyaceae_Epidermidibacterium keratini_1891644
Actinomycetes_Geodermatophilales_Geodermatophilaceae_Klenkia soli_1052260
Actinomycetes_Geodermatophilales_Geodermatophilaceae_Modestobacter caceresii_1522368
Actinomycetes_Geodermatophilales_Geodermatophilaceae_Trujillonella endophytica_673521
Actinomycetes_Geodermatophilales_Geodermatophilaceae_Geodermatophilus obscurus_526225
Actinomycetes_Nakamurellales_Nakamurellaceae_Nakamurella silvestris_1645681
Actinomycetes_Nakamurellales_Nakamurellaceae_Nakamurella multipartita_479431
Actinomycetes_Nakamurellales_Nakamurellaceae_Nakamurella panacisegetis_1090615
Actinomycetes_Nakamurellales_Nakamurellaceae_Nakamurella endophytica_1748367
Actinomycetes_Pseudonocardiales_Pseudonocardiaceae_Pseudonocardia thermophila_1848
Actinomycetes_Pseudonocardiales_Pseudonocardiaceae_Pseudonocardia dioxanivorans_675635
Actinomycetes_Pseudonocardiales_Pseudonocardiaceae_Saccharomonospora viridis_471857
Actinomycetes_Pseudonocardiales_Pseudonocardiaceae_Kutzneria albida_1449976
Actinomycetes_Pseudonocardiales_Pseudonocardiaceae_Saccharothrix espanaensis_1179773
Actinomycetes_Pseudonocardiales_Pseudonocardiaceae_Actinosynnema mirum_446462
Actinomycetes_Actinopolysporales_Actinopolysporaceae_Actinopolyspora xinjiangensis_405564
Actinomycetes_Actinopolysporales_Actinopolysporaceae_Actinopolyspora erythraea_414996
Actinomycetes_Actinopolysporales_Actinopolysporaceae_Actinopolyspora mzabensis_995066
Actinomycetes_Actinopolysporales_Actinopolysporaceae_Actinopolyspora lacussalsi_995060
Actinomycetes_Actinopolysporales_Actinopolysporaceae_Actinopolyspora alba_673379
Actinomycetes_Mycobacteriales_Hoyosellaceae_Hoyosella sp. YIM 151337_2992742
Actinomycetes_Mycobacteriales_Hoyosellaceae_Hoyosella altamirensis_616997
Actinomycetes_Mycobacteriales_Hoyosellaceae_Hoyosella subflava_443218
Actinomycetes_Mycobacteriales_Hoyosellaceae_Hoyosella rhizosphaerae_1755582
Actinomycetes_Mycobacteriales_Hoyosellaceae_Lolliginicoccus suaedae_2605429
Actinomycetes_Mycobacteriales_Hoyosellaceae_Hoyosella levis_2919542
Actinomycetes_Mycobacteriales_Hoyosellaceae_Lolliginicoccus lacisalsi_2742202
Actinomycetes_Mycobacteriales__Tomitella biformata_630403
Actinomycetes_Mycobacteriales__Tomitella sp._1968901
Actinomycetes_Mycobacteriales__Tomitella fengzijianii_2597660
Actinomycetes_Mycobacteriales__Tomitella gaofuii_2760083
Actinomycetes_Mycobacteriales__Tomitella cavernea_1387982
Actinomycetes_Mycobacteriales_Dietziaceae_Dietzia timorensis_499555
Actinomycetes_Mycobacteriales_Dietziaceae_Dietzia aurantiaca_983873
Actinomycetes_Mycobacteriales_Dietziaceae_Dietzia aerolata_595984
Actinomycetes_Mycobacteriales_Dietziaceae_Dietzia cinnamea_321318
Actinomycetes_Mycobacteriales_Dietziaceae_Dietzia lutea_546160
Actinomycetes_Mycobacteriales_Dietziaceae_Dietzia cercidiphylli_498199
Actinomycetes_Mycobacteriales_Dietziaceae_Dietzia psychralcaliphila_139021
Actinomycetes_Mycobacteriales_Dietziaceae_Dietzia natronolimnaea_161920
Actinomycetes_Mycobacteriales_Dietziaceae_Dietzia kunjamensis_498198
Actinomycetes_Mycobacteriales_Dietziaceae_Dietzia maris_37915
Actinomycetes_Mycobacteriales_Lawsonellaceae_uncultured Lawsonella sp._1847727
Actinomycetes_Mycobacteriales_Lawsonellaceae_Lawsonella sp._2041415
Actinomycetes_Mycobacteriales_Lawsonellaceae_Lawsonella clevelandensis_1528099
Actinomycetes_Mycobacteriales_Corynebacteriaceae_Corynebacterium lactis_1408189
Actinomycetes_Mycobacteriales_Corynebacteriaceae_Corynebacterium variabile_1727
Actinomycetes_Mycobacteriales_Corynebacteriaceae_Corynebacterium jeikeium_306537
Actinomycetes_Mycobacteriales_Corynebacteriaceae_Corynebacterium aquilae_1431546
Actinomycetes_Mycobacteriales_Corynebacteriaceae_Corynebacterium glutamicum_196627
Actinomycetes_Mycobacteriales_Corynebacteriaceae_Corynebacterium diphtheriae_1717
Actinomycetes_Mycobacteriales_Corynebacteriaceae_Corynebacterium ulcerans_945711
Actinomycetes_Mycobacteriales_Corynebacteriaceae_Corynebacterium otitidis_883169
Actinomycetes_Mycobacteriales_Corynebacteriaceae_Corynebacterium macginleyi_38290
Actinomycetes_Mycobacteriales_Corynebacteriaceae_Corynebacterium genitalium_585529
Actinomycetes_Mycobacteriales_Nocardiaceae_Smaragdicoccus niigatensis_1123258
Actinomycetes_Mycobacteriales_Gordoniaceae_Millisia brevis_1219361
Actinomycetes_Mycobacteriales_Nocardiaceae_Rhodococcus aetherivorans_191292
Actinomycetes_Mycobacteriales_Nocardiaceae_Rhodococcus ruber_1830
Actinomycetes_Mycobacteriales_Nocardiaceae_Rhodococcus coprophilus_38310
Actinomycetes_Mycobacteriales_Nocardiaceae_Rhodococcus pyridinivorans_1435356
Actinomycetes_Mycobacteriales_Speluncibacteraceae_Speluncibacter jeojiensis_2710754
Actinomycetes_Mycobacteriales_Nocardiaceae_Rhodococcus triatomae_300028
Actinomycetes_Mycobacteriales_Nocardiaceae_Rhodococcus opacus_543736
Actinomycetes_Mycobacteriales_Nocardiaceae_Rhodococcus jostii_132919
Actinomycetes_Mycobacteriales_Nocardiaceae_Rhodococcoides fascians_1051973
Actinomycetes_Mycobacteriales_Nocardiaceae_Rhodococcus qingshengii_334542
Actinomycetes_Mycobacteriales_Nocardiaceae_Rhodococcus erythropolis_1289591
Actinomycetes_Mycobacteriales_Nocardiaceae_Prescottella equi_43767
Actinomycetes_Mycobacteriales_Nocardiaceae_Prescottella sp. D32_3029740
Actinomycetes_Mycobacteriales_Nocardiaceae_Prescottella equi_525370
Actinomycetes_Mycobacteriales_Nocardiaceae_Prescottella soli_1543852
Actinomycetes_Mycobacteriales_Nocardiaceae_Prescottella agglutinans_1644129
Actinomycetes_Mycobacteriales_Nocardiaceae_Prescottella defluvii_1323361
Actinomycetes_Mycobacteriales_Nocardiaceae_Prescottella sp. R16_3064529
Actinomycetes_Mycobacteriales_Nocardiaceae_Prescottella subtropica_2545757
Actinomycetes_Mycobacteriales_Nocardiaceae_Antrihabitans cavernicola_2495913
Actinomycetes_Mycobacteriales_Nocardiaceae_Antrihabitans auranticaus_2799498
Actinomycetes_Mycobacteriales_Nocardiaceae_Antrihabitans stalactiti_2584121
Actinomycetes_Mycobacteriales_Nocardiaceae_Antrihabitans stalagmiti_2799499
Actinomycetes_Mycobacteriales_Gordoniaceae_Skermania sp. ID1734_2597516
Actinomycetes_Mycobacteriales_Nocardiaceae_Aldersonia sp._2768362
Actinomycetes_Mycobacteriales_Nocardiaceae_Aldersonia kunmingensis_408066
Actinomycetes_Mycobacteriales_Nocardiaceae_Aldersonia sp. NBC 00410_2975954
Actinomycetes_Mycobacteriales_Gordoniaceae_Skermania pinensis_1223536
Actinomycetes_Mycobacteriales_Gordoniaceae_Skermania pinensis_39122
Actinomycetes_Mycobacteriales_Nocardiaceae_Nocardia wallacei_480035
Actinomycetes_Mycobacteriales_Nocardiaceae_Nocardia terpenica_455432
Actinomycetes_Mycobacteriales_Nocardiaceae_Nocardia otitidiscaviarum_1823
Actinomycetes_Mycobacteriales_Nocardiaceae_Nocardia seriolae_37332
Actinomycetes_Mycobacteriales_Nocardiaceae_Nocardia yunnanensis_2382165
Actinomycetes_Mycobacteriales_Nocardiaceae_Nocardia cyriacigeorgica_135487
Actinomycetes_Mycobacteriales_Nocardiaceae_Nocardia farcinica_247156
Actinomycetes_Mycobacteriales_Nocardiaceae_Nocardia brasiliensis_37326
Actinomycetes_Mycobacteriales_Nocardiaceae_Nocardia asteroides_1824
Actinomycetes_Mycobacteriales_Nocardiaceae_Nocardia mangyaensis_2213200
Actinomycetes_Mycobacteriales_Segniliparaceae_Segniliparus rugosus_679197
Actinomycetes_Mycobacteriales_Segniliparaceae_Segniliparus rotundus_640132
Actinomycetes_Mycobacteriales_Tsukamurellaceae_Tsukamurella strandjordii_147577
Actinomycetes_Mycobacteriales_Tsukamurellaceae_Tsukamurella paurometabola_521096
Actinomycetes_Mycobacteriales_Tsukamurellaceae_Tsukamurella sputi_2591848
Actinomycetes_Mycobacteriales_Tsukamurellaceae_Tsukamurella conjunctivitidis_2592068
Actinomycetes_Mycobacteriales_Tsukamurellaceae_Tsukamurella spumae_44753
Actinomycetes_Mycobacteriales_Tsukamurellaceae_Tsukamurella pseudospumae_239498
Actinomycetes_Mycobacteriales_Tsukamurellaceae_Tsukamurella ocularis_1970234
Actinomycetes_Mycobacteriales_Tsukamurellaceae_Tsukamurella pulmonis_47312
Actinomycetes_Mycobacteriales_Tsukamurellaceae_Tsukamurella asaccharolytica_2592067
Actinomycetes_Mycobacteriales_Tsukamurellaceae_Tsukamurella tyrosinosolvens_57704
Actinomycetes_Mycobacteriales_Nocardiaceae_Williamsia sterculiae_1344003
Actinomycetes_Mycobacteriales_Nocardiaceae_Williamsia muralis_85044
Actinomycetes_Mycobacteriales_Nocardiaceae_Williamsia limnetica_882452
Actinomycetes_Mycobacteriales_Nocardiaceae_Williamsia sp. 1135_1889262
Actinomycetes_Mycobacteriales_Nocardiaceae_Williamsia deligens_321325
Actinomycetes_Mycobacteriales_Nocardiaceae_Williamsia serinedens_391736
Actinomycetes_Mycobacteriales_Nocardiaceae_Williamsia herbipolensis_1603258
Actinomycetes_Mycobacteriales_Nocardiaceae_Williamsia maris_72806
Actinomycetes_Mycobacteriales_Nocardiaceae_Williamsia phyllosphaerae_885042
Actinomycetes_Mycobacteriales_Gordoniaceae_Jongsikchunia kroppenstedtii_468556
Actinomycetes_Mycobacteriales_Gordoniaceae_Gordonia phthalatica_1136941
Actinomycetes_Mycobacteriales_Gordoniaceae_Gordonia hirsuta_1121927
Actinomycetes_Mycobacteriales_Gordoniaceae_Gordonia iterans_1004901
Actinomycetes_Mycobacteriales_Gordoniaceae_Gordonia oryzae_2487349
Actinomycetes_Mycobacteriales_Gordoniaceae_Gordonia polyisoprenivorans_1112204
Actinomycetes_Mycobacteriales_Gordoniaceae_Gordonia rubripertincta_36822
Actinomycetes_Mycobacteriales_Gordoniaceae_Gordonia alkanivorans_84096
Actinomycetes_Mycobacteriales_Gordoniaceae_Gordonia bronchialis_526226
Actinomycetes_Mycobacteriales_Gordoniaceae_Gordonia terrae_2055
Actinomycetes_Mycobacteriales_Gordoniaceae_Gordonia insulae_2420509
Actinomycetes_Mycobacteriales_Mycobacteriaceae_Mycobacteroides salmoniphilum_404941
Actinomycetes_Mycobacteriales_Mycobacteriaceae_Mycobacteroides sp. CBMA 271_2606608
Actinomycetes_Mycobacteriales_Mycobacteriaceae_Mycobacteroides sp. CBMA 326_1904945
Actinomycetes_Mycobacteriales_Mycobacteriaceae_Mycobacteroides chelonae_1460372
Actinomycetes_Mycobacteriales_Mycobacteriaceae_Mycobacteroides sp. HXVII_1720576
Actinomycetes_Mycobacteriales_Mycobacteriaceae_Mycobacteroides sp. H072_1720568
Actinomycetes_Mycobacteriales_Mycobacteriaceae_Mycobacteroides franklinii_948102
Actinomycetes_Mycobacteriales_Mycobacteriaceae_Mycobacteroides immunogenum_83262
Actinomycetes_Mycobacteriales_Mycobacteriaceae_Mycobacteroides abscessus_36809
Actinomycetes_Mycobacteriales_Mycobacteriaceae_Mycobacteroides saopaulense_1578165
Actinomycetes_Mycobacteriales_Mycobacteriaceae_Mycolicibacterium hassiacum_1122247
Actinomycetes_Mycobacteriales_Mycobacteriaceae_Mycolicibacterium confluentis_28047
Actinomycetes_Mycobacteriales_Mycobacteriaceae_Mycolicibacterium sarraceniae_1534348
Actinomycetes_Mycobacteriales_Mycobacteriaceae_Mycolicibacterium gadium_1794
Actinomycetes_Mycobacteriales_Mycobacteriaceae_Mycolicibacterium duvalii_39688
Actinomycetes_Mycobacteriales_Mycobacteriaceae_Mycolicibacterium vanbaalenii_350058
Actinomycetes_Mycobacteriales_Mycobacteriaceae_Mycolicibacterium phocaicum_319706
Actinomycetes_Mycobacteriales_Mycobacteriaceae_Mycolicibacterium fortuitum_1766
Actinomycetes_Mycobacteriales_Mycobacteriaceae_Mycolicibacterium smegmatis_1772
Actinomycetes_Mycobacteriales_Mycobacteriaceae_Mycolicibacterium mageritense_53462
Actinomycetes_Mycobacteriales_Mycobacteriaceae_Mycobacterium branderi_43348
Actinomycetes_Mycobacteriales_Mycobacteriaceae_Mycobacterium tuberculosis_83332
Actinomycetes_Mycobacteriales_Mycobacteriaceae_Mycobacterium leprae_1769
Actinomycetes_Mycobacteriales_Mycobacteriaceae_Mycobacterium kubicae_120959
Actinomycetes_Mycobacteriales_Mycobacteriaceae_Mycobacterium basiliense_2094119
Actinomycetes_Mycobacteriales_Mycobacteriaceae_Mycobacterium marinum_1131442
Actinomycetes_Mycobacteriales_Mycobacteriaceae_Mycobacterium paraintracellulare_1138383
Actinomycetes_Mycobacteriales_Mycobacteriaceae_Mycobacterium seoulense_386911
Actinomycetes_Mycobacteriales_Mycobacteriaceae_Mycobacterium conspicuum_44010
Actinomycetes_Mycobacteriales_Mycobacteriaceae_Mycobacterium florentinum_292462
Actinomycetes_Mycobacteriales_Mycobacteriaceae_Mycolicibacillus trivialis_1798
Actinomycetes_Mycobacteriales_Mycobacteriaceae_Mycolicibacillus parakoreensis_1069221
Actinomycetes_Mycobacteriales_Mycobacteriaceae_Mycolicibacillus koreensis_1069220
Actinomycetes_Mycobacteriales_Mycobacteriaceae_Mycolicibacter acidiphilus_2835306
Actinomycetes_Mycobacteriales_Mycobacteriaceae_Mycolicibacter virginiensis_1795032
Actinomycetes_Mycobacteriales_Mycobacteriaceae_Mycolicibacter hiberniae_29314
Actinomycetes_Mycobacteriales_Mycobacteriaceae_Mycolicibacter arupensis_342002
Actinomycetes_Mycobacteriales_Mycobacteriaceae_Mycolicibacter minnesotensis_1118379
Actinomycetes_Mycobacteriales_Mycobacteriaceae_Mycolicibacter longobardus_1108812
Actinomycetes_Mycobacteriales_Mycobacteriaceae_Mycolicibacter terrae_1788
Actinomycetes_Mycobacteriales_Mycobacteriaceae_Mycolicibacter senuensis_386913
Actinomycetes_Mycobacteriales_Mycobacteriaceae_Mycolicibacter algericus_1288388
Actinomycetes_Mycobacteriales_Mycobacteriaceae_Mycolicibacter sinensis_875328
Tree scale: 0.1

**Supplementary Figure 1.** Phylogenetic distribution of mycomembrane biosynthetic genes across Actinobacteria. Maximum-likelihood phylogeny inferred from a concatenated alignment of RpoB and RpoC (2,493 amino acid positions, 271 taxa). The right panel shows the distribution of homologues involved in arabinogalactan and mycolic acid biosynthesis. Small circles indicate one detected homologue and large circles indicate two or more homologues. Branches with ultrafast bootstrap support below 80 are shown in gray.

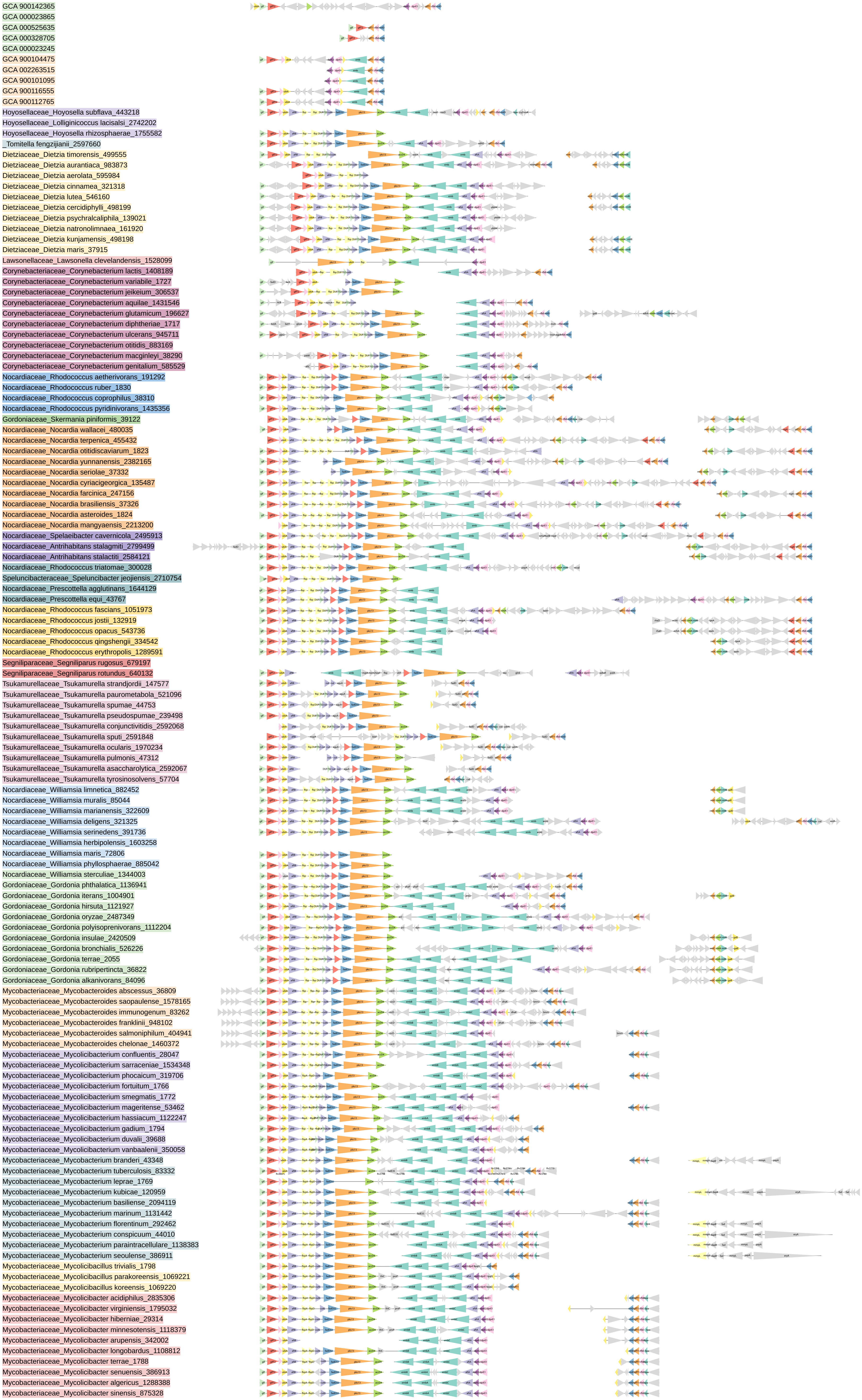

GCA 900142365
GCA 000023865
GCA 000525635
GCA 000328705
GCA 000023245
GCA 900104475
GCA 002263515
GCA 900101095
GCA 900116555
GCA 900112765
Hoyosellaceae_Hoyosella subflava_443218
Hoyosellaceae_Lolliginicoccus lacisalsi_2742202
Hoyosellaceae_Hoyosella rhizosphaerae_1755582
_Tomitella fengzijianii_2597660
Dietziaceae_Dietzia timorensis_499555
Dietziaceae_Dietzia aurantiaca_983873
Dietziaceae_Dietzia aerolata_595984
Dietziaceae_Dietzia cinnamea_321318
Dietziaceae_Dietzia lutea_546160
Dietziaceae_Dietzia cercidiphylli_498199
Dietziaceae_Dietzia psychralcaliphila_139021
Dietziaceae_Dietzia natronolimnaea_161920
Dietziaceae_Dietzia kunjamensis_498198
Dietziaceae_Dietzia maris_37915
Lawsonellaceae_Lawsonella clevelandensis_1528099
Corynebacteriaceae_Corynebacterium lactis_1408189
Corynebacteriaceae_Corynebacterium variabile_1727
Corynebacteriaceae_Corynebacterium jeikeium_306537
Corynebacteriaceae_Corynebacterium aquilae_1431546
Corynebacteriaceae_Corynebacterium glutamicum_196627
Corynebacteriaceae_Corynebacterium diphtheriae_1717
Corynebacteriaceae_Corynebacterium ulcerans_945711
Corynebacteriaceae_Corynebacterium otitidis_883169
Corynebacteriaceae_Corynebacterium macginleyi_38290
Corynebacteriaceae_Corynebacterium genitalium_585529
Nocardiaceae_Rhodococcus aetherivorans_191292
Nocardiaceae_Rhodococcus ruber_1830
Nocardiaceae_Rhodococcus coprophilus_38310
Nocardiaceae_Rhodococcus pyridinivorans_1435356
Gordoniaceae_Skermania piniformis_39122
Nocardiaceae_Nocardia wallacei_480035
Nocardiaceae_Nocardia terpenica_455432
Nocardiaceae_Nocardia otitidiscaviarum_1823
Nocardiaceae_Nocardia yunnanensis_2382165
Nocardiaceae_Nocardia seriolae_37332
Nocardiaceae_Nocardia cyriacigeorgica_135487
Nocardiaceae_Nocardia farcinica_247156
Nocardiaceae_Nocardia brasiliensis_37326
Nocardiaceae_Nocardia asteroides_1824
Nocardiaceae_Nocardia mangyaensis_2213200
Nocardiaceae_Spelaeibacter cavernicola_2495913
Nocardiaceae_Antrihabitans stalagmiti_2799499
Nocardiaceae_Antrihabitans stalactiti_2584121
Nocardiaceae_Rhodococcus triatomae_300028
Speluncibacteraceae_Speluncibacter jeojiensis_2710754
Nocardiaceae_Prescottella agglutinans_1644129
Nocardiaceae_Prescottella equi_43767
Nocardiaceae_Rhodococcus fascians_1051973
Nocardiaceae_Rhodococcus jostii_132919
Nocardiaceae_Rhodococcus opacus_543736
Nocardiaceae_Rhodococcus qingshengii_334542
Nocardiaceae_Rhodococcus erythropolis_1289591
Segniliparaceae_Segniliparus rugosus_679197
Segniliparaceae_Segniliparus rotundus_640132
Tsukamurellaceae_Tsukamurella strandjordii_147577
Tsukamurellaceae_Tsukamurella paurometabola_521096
Tsukamurellaceae_Tsukamurella spumae_44753
Tsukamurellaceae_Tsukamurella pseudospumae_239498
Tsukamurellaceae_Tsukamurella conjunctivitidis_2592068
Tsukamurellaceae_Tsukamurella sputi_2591848
Tsukamurellaceae_Tsukamurella ocularis_1970234
Tsukamurellaceae_Tsukamurella pulmonis_47312
Tsukamurellaceae_Tsukamurella asaccharolytica_2592067
Tsukamurellaceae_Tsukamurella tyrosinosolvens_57704
Nocardiaceae_Williamsia limnetica_882452
Nocardiaceae_Williamsia muralis_85044
Nocardiaceae_Williamsia marianensis_322609
Nocardiaceae_Williamsia deligens_321325
Nocardiaceae_Williamsia serinedens_391736
Nocardiaceae_Williamsia herbipolensis_1603258
Nocardiaceae_Williamsia maris_72806
Nocardiaceae_Williamsia phyllosphaerae_885042
Nocardiaceae_Williamsia sterculiae_1344003
Gordoniaceae_Gordonia phthalatica_1136941
Gordoniaceae_Gordonia iterans_1004901
Gordoniaceae_Gordonia hirsuta_1121927
Gordoniaceae_Gordonia oryzae_2487349
Gordoniaceae_Gordonia polyisoprenivorans_1112204
Gordoniaceae_Gordonia insulae_2420509
Gordoniaceae_Gordonia bronchialis_526226
Gordoniaceae_Gordonia terrae_2055
Gordoniaceae_Gordonia rubripertincta_36822
Gordoniaceae_Gordonia alkanivorans_84096
Mycobacteriaceae_Mycobacteroides abscessus_36809
Mycobacteriaceae_Mycobacteroides saopaulense_1578165
Mycobacteriaceae_Mycobacteroides immunogenum_83262
Mycobacteriaceae_Mycobacteroides franklinii_948102
Mycobacteriaceae_Mycobacteroides salmoniphilum_404941
Mycobacteriaceae_Mycobacteroides chelonae_1460372
Mycobacteriaceae_Mycolicibacterium confluentis_28047
Mycobacteriaceae_Mycolicibacterium sarraceniae_1534348
Mycobacteriaceae_Mycolicibacterium phocaicum_319706
Mycobacteriaceae_Mycolicibacterium fortuitum_1766 glf glfT2 ubiA aftB fbpA fbpD DUF732 cut6 fadD32 pks13 accD4 embB embA embC aftA dprE2 dprE1 rmlD glfT1 rfbE bpa
Mycobacteriaceae_Mycolicibacterium smegmatis_1772 glf glfT2 ubiA aftB fbp fbp fbp DUF732 cut6 fadD32 pks13 accD4 embB embA embC aftA dprE2 dprE1
Mycobacteriaceae_Mycolicibacterium mageritense_53462 glf glfT2 ubiA aftB fbpA fbpD DUF732 cut6 fadD32 pks13 accD4 embB embA embC aftA dprE2 dprE1 rmlD glfT1 rfbE bpa
Mycobacteriaceae_Mycolicibacterium hassiacum_1122247 glf glfT2 ubiA aftB fbpA fbpD DUF732 cut6 fadD32 pks13 accD4 embB embA embC aftA dprE2 dprE1 rmlD glfT1
Mycobacteriaceae_Mycolicibacterium gadium_1794 glf glfT2 ubiA aftB fbp fbp fbp DUF732 cut6 fadD32 pks13 accD4 embB embA embC aftA dprE2 dprE1 rmlD glfT1
Mycobacteriaceae_Mycolicibacterium duvalii_39688 glf glfT2 ubiA aftB fbpA fbpD DUF732 cut6 fadD32 pks13 accD4 embB embA embC aftA dprE2 dprE1 rmlD glfT1
Mycobacteriaceae_Mycolicibacterium vanbaalenii_350058 glf glfT2 ubiA aftB fbpA fbpD DUF732 cut6 fadD32 pks13 accD4 embB embA embC aftA dprE2 dprE1 rmlD glfT1
Mycobacteriaceae_Mycobacterium branderi_43348 glf glfT2 ubiA aftB fbpA fbpD cut6 fadD32 pks13 accD4 embB embA embC aftA dprE2 dprE1 rmlD glfT1 rfbE bpa mmpL mmpS dapB eis mmpL papA
Mycobacteriaceae_Mycobacterium tuberculosis_83332 glf glfT2 Rv3807c ubiA aftB fbpA fbpD cut6 fadD32 pks13 accD4 Rv3798 fadE35 Rv3796 embB embA embC aftA dprE2 dprE1 Rv3789 Rv3788 Rv3787c Rv3786c Rv3785 Rv3784 rmlD glfT1 rfbE Rv3780 Rv3779
Mycobacteriaceae_Mycobacterium leprae_1769 glf glfT2 ubiA aftB fbpA fbpD cut6 fadD32 accD4 embB embA embC aftA dprE2 dprE1 rmlD glfT1 rfbE bpa
Mycobacteriaceae_Mycobacterium kubicae_120959 glf glfT2 ubiA aftB fbpA fbpD cut6 fadD32 pks13 accD4 embB embA embC aftA dprE2 dprE1 rmlD glfT1 rfbE bpa mmpL mmpS dapB mmpL papA eryA fad fad
Mycobacteriaceae_Mycobacterium basiliense_2094119 glf glfT2 ubiA aftB fbpA fbpD cut6 fadD32 pks13 accD4 embB embA embC aftA dprE2 dprE1 rmlD glfT1 rfbE bpa
Mycobacteriaceae_Mycobacterium marinum_1131442 glf glfT2 ubiA aftB fbpA fbpD cut6 fadD32 pks13 accD4 fadE35 embB embA embC aftA dprE2 dprE1 rmlD glfT1 rfbE bpa
Mycobacteriaceae_Mycobacterium florentinum_292462 glf glfT2 ubiA aftB fbpA fbpD cut6 fadD32 pks13 accD4 fadE35 embB embA embC aftA dprE2 dprE1 rmlD glfT1 rfbE bpa mmpL mmpS dapB fad mmpL papA
Mycobacteriaceae_Mycobacterium conspicuum_44010 glf glfT2 ubiA aftB fbpA fbpD cut6 fadD32 pks13 accD4 fadE35 embB embA embC aftA dprE2 dprE1 rmlD glfT1 rfbE bpa mmpL mmpS dapB fad mmpL papA eryA
Mycobacteriaceae_Mycobacterium paraintracellulare_1138383 glf glfT2 ubiA aftB fbpA fbpD cut6 fadD32 pks13 accD4 embB embA embC aftA dprE2 dprE1 rmlD glfT1 rfbE bpa mmpL mmpS dapB fad mmpL papA
Mycobacteriaceae_Mycobacterium seoulense_386911 glf glfT2 ubiA aftB fbpA fbpD cut6 fadD32 pks13 accD4 embB embA embC aftA dprE2 dprE1 rmlD glfT1 rfbE bpa mmpL mmpS dapB fad mmpL papA eryA
Mycobacteriaceae_Mycolicibacillus trivialis_1798 glf glfT2 ubiA aftB fbpA fbpD cut6 fadD32 pks13 accD4 embB embA embC aftA dprE2 dprE1 lpqQ rmlD glfT1
Mycobacteriaceae_Mycolicibacillus parakoreensis_1069221
Mycobacteriaceae_Mycolicibacillus koreensis_1069220
Mycobacteriaceae_Mycolicibacter acidiphilus_2835306
Mycobacteriaceae_Mycolicibacter virginiensis_1795032
Mycobacteriaceae_Mycolicibacter hiberniae_29314
Mycobacteriaceae_Mycolicibacter minnesotensis_1118379
Mycobacteriaceae_Mycolicibacter arupensis_342002
Mycobacteriaceae_Mycolicibacter longobardus_1108812
Mycobacteriaceae_Mycolicibacter terrae_1788
Mycobacteriaceae_Mycolicibacter senuensis_386913
Mycobacteriaceae_Mycolicibacter algericus_1288388
Mycobacteriaceae_Mycolicibacter sinensis_875328

**Supplementary Figure 2.** Conservation of the mycomembrane biosynthetic gene cluster across Mycobacteriales. Genomic organization of the mycomembrane biosynthetic region in representative Mycobacteriales and related actinobacterial lineages, arranged according to the reference phylogeny. Arrows indicate genes and their transcriptional orientation. Genes involved in characterized biosynthetic functions are colored according to the scheme used in Figure 3, while other genes are shown in gray. Conserved accessory genes and genes of unknown function are indicated as in Figure 3. The figure shows the complete dataset underlying the synteny analysis presented in Figure 3.

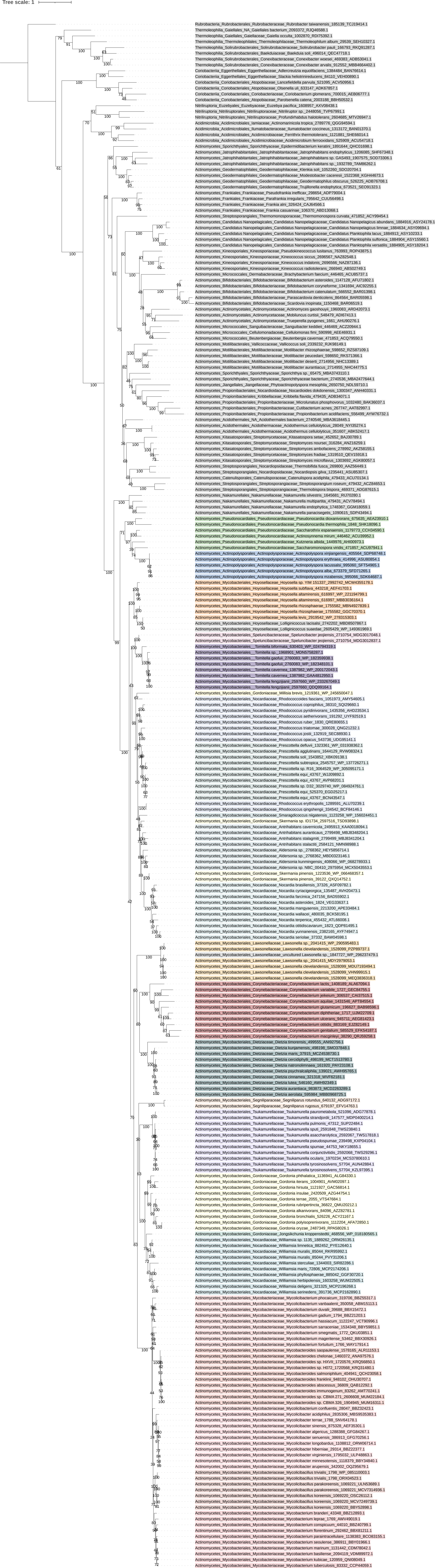

Tree scale: 1
Rubrobacteria_Rubrobacterales_Rubrobacteraceae_Rubrobacter taiwanensis_185139_TCJ19414.1
Thermoleophilia_Gaiellales_NA_Gaiellales bacterium_2093372_RJQ46588.1
Thermoleophilia_Gaiellales_Gaiellaceae_Gaiella occulta_1002870_RDI75392.1
Thermoleophilia_Thermoleophilales_Thermoleophilaceae_Thermoleophilum album_29539_SEH10327.1
Thermoleophilia_Solirubrobacterales_Solirubrobacteraceae_Solirubrobacter pauli_166793_RKQ91287.1
Thermoleophilia_Solirubrobacterales_Baekduiaceae_Baekduia soli_496014_QEC47718.1
Thermoleophilia_Solirubrobacterales_Conexibacteraceae_Conexibacter woesei_469383_ADB53041.1
Thermoleophilia_Solirubrobacterales_Conexibacteraceae_Conexibacter arvalis_912552_MBB4664402.1
Coriobacteriia_Eggerthellales_Eggerthellaceae_Adlercreutzia equolifaciens_1384484_BAN76614.1
Coriobacteriia_Eggerthellales_Eggerthellaceae_Slackia heliotrinireducens_84110_VEH00890.1
Coriobacteriia_Coriobacteriales_Atopobiaceae_Lancefieldella parvula_521095_ACV50956.1
Coriobacteriia_Coriobacteriales_Atopobiaceae_Olsenella uli_633147_ADK67857.1
Coriobacteriia_Coriobacteriales_Coriobacteriaceae_Coriobacterium glomerans_700015_AEB06777.1
Coriobacteriia_Coriobacteriales_Atopobiaceae_Parolsenella catena_2003188_BBH50532.1
Nitriliruptoria_Euzebyales_Euzebyaceae_Euzebya pacifica_1608957_AXV08438.1
Nitriliruptoria_Nitriliruptorales_Nitriliruptoraceae_Nitriliruptor sp._2448056_TVP67991.1
Nitriliruptoria_Nitriliruptorales_Nitriliruptoraceae_Profundirhabdus halotolerans_2604685_MTV26947.1
Acidimicrobiia_Acidimicrobiales_Iamiaceae_Actinomarinicola tropica_2789776_QGG94594.1
Acidimicrobiia_Acidimicrobiales_Ilumatobacteraceae_Ilumatobacter coccineus_1313172_BAN01370.1
Acidimicrobiia_Acidimicrobiales_Acidimicrobiaceae_Ferrithrix thermotolerans_1121881_SHE66014.1
Acidimicrobiia_Acidimicrobiales_Acidimicrobiaceae_Acidimicrobium ferrooxidans_525909_ACU54718.1
Actinomycetes_Sporichthyales_Sporichthyaceae_Epidermidibacterium keratini_1891644_QHC01698.1
Actinomycetes_Jatrophihabitantales_Jatrophihabitantaceae_Jatrophihabitans endophyticus_1206085_SHF67348.1
Actinomycetes_Jatrophihabitantales_Jatrophihabitantaceae_Jatrophihabitans sp. GAS493_1907575_SOD73306.1
Actinomycetes_Jatrophihabitantales_Jatrophihabitantaceae_Jatrophihabitans sp._1932789_TAM86262.1
Actinomycetes_Geodermatophilales_Geodermatophilaceae_Klenkia soli_1052260_SDO20704.1
Actinomycetes_Geodermatophilales_Geodermatophilaceae_Modestobacter caceresii_1522368_KGH44673.1
Actinomycetes_Geodermatophilales_Geodermatophilaceae_Geodermatophilus obscurus_526225_ADB76708.1
Actinomycetes_Geodermatophilales_Geodermatophilaceae_Trujillonella endophytica_673521_SEO91323.1
Actinomycetes_Frankiales_Frankiaceae_Pseudofrankia inefficax_298654_ADP79004.1
Actinomycetes_Frankiales_Frankiaceae_Parafrankia irregularis_795642_CUU56498.1
Actinomycetes_Frankiales_Frankiaceae_Frankia alni_326424_CAJ64566.1
Actinomycetes_Frankiales_Frankiaceae_Frankia casuarinae_106370_ABD13068.1
Actinomycetes_Streptosporangiales_Thermomonosporaceae_Thermomonospora curvata_471852_ACY99454.1
Actinomycetes_Candidatus Nanopelagicales_Candidatus Nanopelagicaceae_Candidatus Nanopelagicus abundans_1884916_ASY24178.1
Actinomycetes_Candidatus Nanopelagicales_Candidatus Nanopelagicaceae_Candidatus Nanopelagicus limnae_1884634_ASY09694.1
Actinomycetes_Candidatus Nanopelagicales_Candidatus Nanopelagicaceae_Candidatus Planktophila lacus_1884913_ASY10233.1
Actinomycetes_Candidatus Nanopelagicales_Candidatus Nanopelagicaceae_Candidatus Planktophila sulfonica_1884904_ASY15560.1
Actinomycetes_Candidatus Nanopelagicales_Candidatus Nanopelagicaceae_Candidatus Planktophila versatilis_1884905_ASY18204.1
Actinomycetes_Kineosporiales_Kineosporiaceae_Pseudokineococcus lusitanus_763993_ROP43875.1
Actinomycetes_Kineosporiales_Kineosporiaceae_Kineococcus siccus_2696567_NAZ82548.1
Actinomycetes_Kineosporiales_Kineosporiaceae_Kineococcus indalonis_2696566_NAZ87136.1
Actinomycetes_Kineosporiales_Kineosporiaceae_Kineococcus radiotolerans_266940_ABS02749.1
Actinomycetes_Micrococcales_Dermabacteraceae_Brachybacterium faecium_446465_ACU85737.1
Actinomycetes_Bifidobacteriales_Bifidobacteriaceae_Bifidobacterium asteroides_1147128_AFU71802.1
Actinomycetes_Bifidobacteriales_Bifidobacteriaceae_Bifidobacterium coryneforme_1341694_AIC92255.1
Actinomycetes_Bifidobacteriales_Bifidobacteriaceae_Bifidobacterium catenulatum_566552_BAR01398.1
Actinomycetes_Bifidobacteriales_Bifidobacteriaceae_Parascardovia denticolens_864564_BAR05598.1
Actinomycetes_Bifidobacteriales_Bifidobacteriaceae_Scardovia inopinata_1150468_BAR06519.1
Actinomycetes_Actinomycetales_Actinomycetaceae_Actinomyces gaoshouyii_1960083_ARD42073.1
Actinomycetes_Actinomycetales_Actinomycetaceae_Mobiluncus curtisii_548479_ADI67413.1
Actinomycetes_Actinomycetales_Actinomycetaceae_Trueperella pyogenes_1661_AHU90276.1
Actinomycetes_Micrococcales_Sanguibacteraceae_Sanguibacter keddieii_446469_ACZ20944.1
Actinomycetes_Micrococcales_Cellulomonadaceae_Cellulomonas fimi_590998_AEE46931.1
Actinomycetes_Micrococcales_Beutenbergiaceae_Beutenbergia cavernae_471853_ACQ79550.1
Actinomycetes_Motilibacterales_Vallicoccaceae_Vallicoccus soli_2339232_RJK98149.1
Actinomycetes_Motilibacterales_Motilibacteraceae_Motilibacter rhizosphaerae_598652_RZS87109.1
Actinomycetes_Motilibacterales_Motilibacteraceae_Motilibacter peucedani_598650_RKS71366.1
Actinomycetes_Motilibacterales_Motilibacteraceae_Motilibacter deserti_2714956_NHC13389.1
Actinomycetes_Motilibacterales_Motilibacteraceae_Motilibacter aurantiacus_2714955_NHC44775.1
Actinomycetes_Sporichthyales_Sporichthyaceae_Sporichthya sp._65475_MBA3743110.1
Actinomycetes_Sporichthyales_Sporichthyaceae_Sporichthyaceae bacterium_2740536_MBA2477644.1
Actinomycetes_Jiangellales_Jiangellaceae_Phytoactinopolyspora mesophila_2650750_NDL59710.1
Actinomycetes_Propionibacteriales_Nocardioidaceae_Nocardioides dokdonensis_1300347_ANH40331.1
Actinomycetes_Propionibacteriales_Kribbellaceae_Kribbella flavida_479435_ADB34071.1
Actinomycetes_Propionibacteriales_Propionibacteriaceae_Microlunatus phosphovorus_1032480_BAK36037.1
Actinomycetes_Propionibacteriales_Propionibacteriaceae_Cutibacterium acnes_267747_AAT82997.1
Actinomycetes_Propionibacteriales_Propionibacteriaceae_Propionibacterium acidifaciens_556499_AYW76732.1
Actinomycetes_Acidothermales_NA_Acidothermales bacterium_2740546_MBA3618445.1
Actinomycetes_Acidothermales_Acidothermaceae_Acidothermus cellulolyticus_28049_NYI35274.1
Actinomycetes_Acidothermales_Acidothermaceae_Acidothermus cellulolyticus_351607_ABK52417.1
Actinomycetes_Kitasatosporales_Streptomycetaceae_Kitasatospora setae_452652_BAJ30789.1
Actinomycetes_Kitasatosporales_Streptomycetaceae_Streptomyces noursei_316284_ANZ16259.1
Actinomycetes_Kitasatosporales_Streptomycetaceae_Streptomyces ambofaciens_278992_AKZ58155.1
Actinomycetes_Kitasatosporales_Streptomycetaceae_Streptomyces fradiae_1319510_QEV15918.1
Actinomycetes_Kitasatosporales_Streptomycetaceae_Streptomyces microflavus_1303692_AGK80057.1
Actinomycetes_Streptosporangiales_Nocardiopsidaceae_Thermobifida fusca_269800_AAZ56449.1
Actinomycetes_Streptosporangiales_Nocardiopsidaceae_Nocardiopsis gilva_1235441_ASU85307.1
Actinomycetes_Catenulisporales_Catenulisporaceae_Catenulispora acidiphila_479433_ACU70134.1
Actinomycetes_Streptosporangiales_Streptosporangiaceae_Streptosporangium roseum_479432_ACZ84653.1
Actinomycetes_Streptosporangiales_Streptosporangiaceae_Thermobispora bispora_469371_ADG87615.1
Actinomycetes_Nakamurellales_Nakamurellaceae_Nakamurella silvestris_1645681_RIJ70280.1
Actinomycetes_Nakamurellales_Nakamurellaceae_Nakamurella multipartita_479431_ACV78494.1
Actinomycetes_Nakamurellales_Nakamurellaceae_Nakamurella endophytica_1748367_GGM18059.1
Actinomycetes_Nakamurellales_Nakamurellaceae_Nakamurella panacisegetis_1090615_SDP43494.1
Actinomycetes_Pseudonocardiales_Pseudonocardiaceae_Pseudonocardia dioxanivorans_675635_AEA23910.1
Actinomycetes_Pseudonocardiales_Pseudonocardiaceae_Pseudonocardia thermophila_1848_SHK18096.1
Actinomycetes_Pseudonocardiales_Pseudonocardiaceae_Saccharothrix espanaensis_1179773_CCH34590.1
Actinomycetes_Pseudonocardiales_Pseudonocardiaceae_Actinosynnema mirum_446462_ACU39952.1
Actinomycetes_Pseudonocardiales_Pseudonocardiaceae_Kutzneria albida_1449976_AHI00973.1
Actinomycetes_Pseudonocardiales_Pseudonocardiaceae_Saccharomonospora viridis_471857_ACU97941.1
Actinomycetes_Actinopolysporales_Actinopolysporaceae_Actinopolyspora xinjiangensis_405564_SDP68748.1
Actinomycetes_Actinopolysporales_Actinopolysporaceae_Actinopolyspora erythraea_414996_ASU80854.1
Actinomycetes_Actinopolysporales_Actinopolysporaceae_Actinopolyspora lacussalsi_995060_SFT54965.1
Actinomycetes_Actinopolysporales_Actinopolysporaceae_Actinopolyspora alba_673379_SFD71265.1
Actinomycetes_Actinopolysporales_Actinopolysporaceae_Actinopolyspora mzabensis_995066_SDK64687.1
Actinomycetes_Mycobacteriales_Hoyosellaceae_Hoyosella sp. YIM 151337_2992742_MCW4355178.1
Actinomycetes_Mycobacteriales_Hoyosellaceae_Hoyosella subflava_443218_AEF41703.1
Actinomycetes_Mycobacteriales_Hoyosellaceae_Hoyosella altamirensis_616997_WP_221194799.1
Actinomycetes_Mycobacteriales_Hoyosellaceae_Hoyosella altamirensis_616997_MBB3036164.1
Actinomycetes_Mycobacteriales_Hoyosellaceae_Hoyosella rhizosphaerae_1755582_MBN4927839.1
Actinomycetes_Mycobacteriales_Hoyosellaceae_Hoyosella rhizosphaerae_1755582_GGC70370.1
Actinomycetes_Mycobacteriales_Hoyosellaceae_Hoyosella levis_2919542_WP_278315303.1
Actinomycetes_Mycobacteriales_Hoyosellaceae_Lolliginicoccus lacisalsi_2742202_MBD8507867.1
Actinomycetes_Mycobacteriales_Hoyosellaceae_Lolliginicoccus suaedae_2605429_WP_149361969.1
Actinomycetes_Mycobacteriales_Speluncibacteraceae_Speluncibacter jeojiensis_2710754_MDG3017048.1
Actinomycetes_Mycobacteriales_Speluncibacteraceae_Speluncibacter jeojiensis_2710754_MDG3012837.1
Actinomycetes_Mycobacteriales__Tomitella biformata_630403_WP_024794319.1
Actinomycetes_Mycobacteriales__Tomitella sp._1968901_MDN5758287.1
Actinomycetes_Mycobacteriales__Tomitella gaofuii_2760083_WP_182359938.1
Actinomycetes_Mycobacteriales__Tomitella gaofuii_2760083_WP_182348101.1
Actinomycetes_Mycobacteriales__Tomitella cavernea_1387982_WP_200172043.1
Actinomycetes_Mycobacteriales__Tomitella cavernea_1387982_GAA4812950.1
Actinomycetes_Mycobacteriales__Tomitella fengzijianii_2597660_WP_233267049.1
Actinomycetes_Mycobacteriales__Tomitella fengzijianii_2597660_QDQ99164.1
Actinomycetes_Mycobacteriales_Gordoniaceae_Millisia brevis_1219361_WP_245650047.1
Actinomycetes_Mycobacteriales_Nocardiaceae_Rhodococcoides fascians_1051973_AMY54605.1
Actinomycetes_Mycobacteriales_Nocardiaceae_Rhodococcus coprophilus_38310_SQI29660.1
Actinomycetes_Mycobacteriales_Nocardiaceae_Rhodococcus pyridinivorans_1435356_AHD23534.1
Actinomycetes_Mycobacteriales_Nocardiaceae_Rhodococcus aetherivorans_191292_UYF92519.1
Actinomycetes_Mycobacteriales_Nocardiaceae_Rhodococcus ruber_1830_QRE80655.1
Actinomycetes_Mycobacteriales_Nocardiaceae_Rhodococcus triatomae_300028_QNG21232.1
Actinomycetes_Mycobacteriales_Nocardiaceae_Rhodococcus jostii_132919_SEC88930.1
Actinomycetes_Mycobacteriales_Nocardiaceae_Rhodococcus opacus_543736_UDG95141.1
Actinomycetes_Mycobacteriales_Nocardiaceae_Prescottella defluvii_1323361_WP_031938362.1
Actinomycetes_Mycobacteriales_Nocardiaceae_Prescottella agglutinans_1644129_RVW08324.1
Actinomycetes_Mycobacteriales_Nocardiaceae_Prescottella soli_1543852_XBK09138.1
Actinomycetes_Mycobacteriales_Nocardiaceae_Prescottella subtropica_2545757_WP_137726271.1
Actinomycetes_Mycobacteriales_Nocardiaceae_Prescottella sp. R16_3064529_WP_305095171.1
Actinomycetes_Mycobacteriales_Nocardiaceae_Prescottella equi_43767_WJJ09892.1
Actinomycetes_Mycobacteriales_Nocardiaceae_Prescottella equi_43767_AVP68201.1
Actinomycetes_Mycobacteriales_Nocardiaceae_Prescottella sp. D32_3029740_WP_084924761.1
Actinomycetes_Mycobacteriales_Nocardiaceae_Prescottella equi_525370_EGD25217.1
Actinomycetes_Mycobacteriales_Nocardiaceae_Prescottella equi_43767_BCN43547.1
Actinomycetes_Mycobacteriales_Nocardiaceae_Rhodococcus erythropolis_1289591_ALU70239.1
Actinomycetes_Mycobacteriales_Nocardiaceae_Rhodococcus qingshengii_334542_BCF84146.1
Actinomycetes_Mycobacteriales_Nocardiaceae_Smaragdicoccus niigatensis_1123258_WP_156024451.1
Actinomycetes_Mycobacteriales_Gordoniaceae_Skermania sp. ID1734_2597516_TSD93898.1
Actinomycetes_Mycobacteriales_Nocardiaceae_Antrihabitans cavernicola_2495913_KAA0018094.1
Actinomycetes_Mycobacteriales_Nocardiaceae_Antrihabitans auranticaus_2799498_MBJ8348204.1
Actinomycetes_Mycobacteriales_Nocardiaceae_Antrihabitans stalagmiti_2799499_MBJ8341204.1
Actinomycetes_Mycobacteriales_Nocardiaceae_Antrihabitans stalactiti_2584121_NMN98988.1
Actinomycetes_Mycobacteriales_Nocardiaceae_Aldersonia sp._2768362_HEY5856714.1
Actinomycetes_Mycobacteriales_Nocardiaceae_Aldersonia sp._2768362_MBD0323146.1
Actinomycetes_Mycobacteriales_Nocardiaceae_Aldersonia kunmingensis_408066_WP_068278933.1
Actinomycetes_Mycobacteriales_Nocardiaceae_Aldersonia sp. NBC_00410_2975954_MCX5043553.1
Actinomycetes_Mycobacteriales_Gordoniaceae_Skermania pinensis_1223536_WP_066468357.1
Actinomycetes_Mycobacteriales_Gordoniaceae_Skermania pinensis_39122_QXQ14752.1
Actinomycetes_Mycobacteriales_Nocardiaceae_Nocardia brasiliensis_37326_ASF09782.1
Actinomycetes_Mycobacteriales_Nocardiaceae_Nocardia cyriacigeorgica_135487_AVH20473.1
Actinomycetes_Mycobacteriales_Nocardiaceae_Nocardia farcinica_247156_BAD55902.1
Actinomycetes_Mycobacteriales_Nocardiaceae_Nocardia asteroides_1824_VEG33637.1
Actinomycetes_Mycobacteriales_Nocardiaceae_Nocardia mangyaensis_2213200_APE33484.1
Actinomycetes_Mycobacteriales_Nocardiaceae_Nocardia wallacei_480035_BCK58195.1
Actinomycetes_Mycobacteriales_Nocardiaceae_Nocardia terpenica_455432_ATL66008.1
Actinomycetes_Mycobacteriales_Nocardiaceae_Nocardia otitidiscaviarum_1823_QDP81495.1
Actinomycetes_Mycobacteriales_Nocardiaceae_Nocardia yunnanensis_2382165_AYF74947.1
Actinomycetes_Mycobacteriales_Nocardiaceae_Nocardia seriolae_37332_BAW04598.1
Actinomycetes_Mycobacteriales_Lawsonellaceae_Lawsonella sp._2041415_WP_290595483.1
Actinomycetes_Mycobacteriales_Lawsonellaceae_Lawsonella clevelandensis_1528099_PZP89737.1
Actinomycetes_Mycobacteriales_Lawsonellaceae_uncultured Lawsonella sp._1847727_WP_296237479.1
Actinomycetes_Mycobacteriales_Lawsonellaceae_Lawsonella sp._2041415_MDY2979053.1
Actinomycetes_Mycobacteriales_Lawsonellaceae_Lawsonella clevelandensis_1528099_MDU7193494.1
Actinomycetes_Mycobacteriales_Lawsonellaceae_Lawsonella clevelandensis_1528099_VHN99915.1
Actinomycetes_Mycobacteriales_Lawsonellaceae_Lawsonella clevelandensis_1528099_MEQ3836318.1
Actinomycetes_Mycobacteriales_Corynebacteriaceae_Corynebacterium lactis_1408189_ALA67094.1
Actinomycetes_Mycobacteriales_Corynebacteriaceae_Corynebacterium variabile_1727_GEC84755.1
Actinomycetes_Mycobacteriales_Corynebacteriaceae_Corynebacterium jeikeium_306537_CAI37515.1
Actinomycetes_Mycobacteriales_Corynebacteriaceae_Corynebacterium aquilae_1431546_APT84554.1
Actinomycetes_Mycobacteriales_Corynebacteriaceae_Corynebacterium glutamicum_196627_BAB98596.1
Actinomycetes_Mycobacteriales_Corynebacteriaceae_Corynebacterium diphtheriae_1717_UJM22709.1
Actinomycetes_Mycobacteriales_Corynebacteriaceae_Corynebacterium ulcerans_945711_AEG81423.1
Actinomycetes_Mycobacteriales_Corynebacteriaceae_Corynebacterium otitidis_883169_EJZ82149.1
Actinomycetes_Mycobacteriales_Corynebacteriaceae_Corynebacterium genitalium_585529_EFK54187.1
Actinomycetes_Mycobacteriales_Corynebacteriaceae_Corynebacterium macginleyi_38290_QRJ59258.1
Actinomycetes_Mycobacteriales_Dietziaceae_Dietzia timorensis_499555_ANI92756.1
Actinomycetes_Mycobacteriales_Dietziaceae_Dietzia kunjamensis_498198_SMO37848.1
Actinomycetes_Mycobacteriales_Dietziaceae_Dietzia maris_37915_MCZ4538730.1
Actinomycetes_Mycobacteriales_Dietziaceae_Dietzia cercidiphylli_498199_MCT1513780.1
Actinomycetes_Mycobacteriales_Dietziaceae_Dietzia natronolimnaea_161920_PAY23108.1
Actinomycetes_Mycobacteriales_Dietziaceae_Dietzia psychralcaliphila_139021_AWH95765.1
Actinomycetes_Mycobacteriales_Dietziaceae_Dietzia cinnamea_321318_WVF62181.1
Actinomycetes_Mycobacteriales_Dietziaceae_Dietzia lutea_546160_AWH92349.1
Actinomycetes_Mycobacteriales_Dietziaceae_Dietzia aurantiaca_983873_MCD2263289.1
Actinomycetes_Mycobacteriales_Dietziaceae_Dietzia aerolata_595984_MBB0968725.1
Actinomycetes_Mycobacteriales_Segniliparaceae_Segniliparus rotundus_640132_ADG97172.1
Actinomycetes_Mycobacteriales_Segniliparaceae_Segniliparus rugosus_679197_EFV14763.1
Actinomycetes_Mycobacteriales_Tsukamurellaceae_Tsukamurella paurometabola_521096_ADG77878.1
Actinomycetes_Mycobacteriales_Tsukamurellaceae_Tsukamurella strandjordii_147577_MDP0400214.1
Actinomycetes_Mycobacteriales_Tsukamurellaceae_Tsukamurella pulmonis_47312_SUP22484.1
Actinomycetes_Mycobacteriales_Tsukamurellaceae_Tsukamurella sputi_2591848_TWS23840.1
Actinomycetes_Mycobacteriales_Tsukamurellaceae_Tsukamurella asaccharolytica_2592067_TWS17818.1
Actinomycetes_Mycobacteriales_Tsukamurellaceae_Tsukamurella pseudospumae_239498_KXP04104.1
Actinomycetes_Mycobacteriales_Tsukamurellaceae_Tsukamurella spumae_44753_NKY18655.1
Actinomycetes_Mycobacteriales_Tsukamurellaceae_Tsukamurella conjunctivitidis_2592068_TWS29296.1
Actinomycetes_Mycobacteriales_Tsukamurellaceae_Tsukamurella ocularis_1970234_MCS3780610.1
Actinomycetes_Mycobacteriales_Tsukamurellaceae_Tsukamurella tyrosinosolvens_57704_AUN42884.1
Actinomycetes_Mycobacteriales_Tsukamurellaceae_Tsukamurella tyrosinosolvens_57704_KZL97395.1
Actinomycetes_Mycobacteriales_Gordoniaceae_Gordonia phthalatica_1136941_ALG84330.1
Actinomycetes_Mycobacteriales_Gordoniaceae_Gordonia iterans_1004901_AVM02097.1
Actinomycetes_Mycobacteriales_Gordoniaceae_Gordonia hirsuta_1121927_GAC56814.1
Actinomycetes_Mycobacteriales_Gordoniaceae_Gordonia insulae_2420509_AZG44754.1
Actinomycetes_Mycobacteriales_Gordoniaceae_Gordonia terrae_2055_VTS47684.1
Actinomycetes_Mycobacteriales_Gordoniaceae_Gordonia rubripertincta_36822_QMU20212.1
Actinomycetes_Mycobacteriales_Gordoniaceae_Gordonia alkanivorans_84096_AZZ82781.1
Actinomycetes_Mycobacteriales_Gordoniaceae_Gordonia bronchialis_526226_ACY21167.1
Actinomycetes_Mycobacteriales_Gordoniaceae_Gordonia polyisoprenivorans_1112204_AFA72850.1
Actinomycetes_Mycobacteriales_Gordoniaceae_Gordonia oryzae_2487349_RPA58026.1
Actinomycetes_Mycobacteriales_Gordoniaceae_Jongsikchunia kroppenstedtii_468556_WP_018180565.1
Actinomycetes_Mycobacteriales_Nocardiaceae_Williamsia sp. 1135_1889262_ORM26135.1
Actinomycetes_Mycobacteriales_Nocardiaceae_Williamsia limnetica_882452_PYE12640.1
Actinomycetes_Mycobacteriales_Nocardiaceae_Williamsia muralis_85044_RKR95992.1
Actinomycetes_Mycobacteriales_Nocardiaceae_Williamsia muralis_85044_PVY31206.1
Actinomycetes_Mycobacteriales_Nocardiaceae_Williamsia sterculiae_1344003_SIR82286.1
Actinomycetes_Mycobacteriales_Nocardiaceae_Williamsia maris_72806_MCP2174206.1
Actinomycetes_Mycobacteriales_Nocardiaceae_Williamsia phyllosphaerae_885042_GGF30720.1
Actinomycetes_Mycobacteriales_Nocardiaceae_Williamsia herbipolensis_1603258_WUM22505.1
Actinomycetes_Mycobacteriales_Nocardiaceae_Williamsia deligens_321325_MCP2196268.1
Actinomycetes_Mycobacteriales_Nocardiaceae_Williamsia serinedens_391736_MCP2162890.1
Actinomycetes_Mycobacteriales_Mycobacteriaceae_Mycolicibacterium phocaicum_319706_BBZ55317.1
Actinomycetes_Mycobacteriales_Mycobacteriaceae_Mycolicibacterium vanbaalenii_350058_ABM15113.1
Actinomycetes_Mycobacteriales_Mycobacteriaceae_Mycolicibacterium duvalii_39688_BBX15472.1
Actinomycetes_Mycobacteriales_Mycobacteriaceae_Mycolicibacterium gadium_1794_BBZ21203.1
Actinomycetes_Mycobacteriales_Mycobacteriaceae_Mycolicibacterium hassiacum_1122247_VCT90996.1
Actinomycetes_Mycobacteriales_Mycobacteriaceae_Mycolicibacterium sarraceniae_1534348_BBY59851.1
Actinomycetes_Mycobacteriales_Mycobacteriaceae_Mycolicibacterium smegmatis_1772_QKU03851.1
Actinomycetes_Mycobacteriales_Mycobacteriaceae_Mycolicibacterium mageritense_53462_BBX30926.1
Actinomycetes_Mycobacteriales_Mycobacteriaceae_Mycolicibacterium fortuitum_1766_WAY17914.1
Actinomycetes_Mycobacteriales_Mycobacteriaceae_Mycobacteroides saopaulense_1578165_ALR11153.1
Actinomycetes_Mycobacteriales_Mycobacteriaceae_Mycobacteroides chelonae_1460372_ANA97576.1
Actinomycetes_Mycobacteriales_Mycobacteriaceae_Mycobacteroides sp. HXVII_1720576_KRQ56850.1
Actinomycetes_Mycobacteriales_Mycobacteriaceae_Mycobacteroides sp. H072_1720568_KRQ31480.1
Actinomycetes_Mycobacteriales_Mycobacteriaceae_Mycobacteroides salmoniphilum_404941_QCH23058.1
Actinomycetes_Mycobacteriales_Mycobacteriaceae_Mycobacteroides franklinii_948102_OHU30707.1
Actinomycetes_Mycobacteriales_Mycobacteriaceae_Mycobacteroides abscessus_36809_QAB12292.1
Actinomycetes_Mycobacteriales_Mycobacteriaceae_Mycobacteroides immunogenum_83262_AMT70241.1
Actinomycetes_Mycobacteriales_Mycobacteriaceae_Mycobacteroides sp. CBMA 271_2606608_MUM22184.1
Actinomycetes_Mycobacteriales_Mycobacteriaceae_Mycobacteroides sp. CBMA 326_1904945_MUM16311.1
Actinomycetes_Mycobacteriales_Mycobacteriaceae_Mycolicibacterium confluentis_28047_BBZ32423.1
Actinomycetes_Mycobacteriales_Mycobacteriaceae_Mycolicibacter acidiphilus_2835306_MBS9535383.1
Actinomycetes_Mycobacteriales_Mycobacteriaceae_Mycolicibacter terrae_1788_SNV64178.1
Actinomycetes_Mycobacteriales_Mycobacteriaceae_Mycolicibacter sinensis_875328_AEF35301.1
Actinomycetes_Mycobacteriales_Mycobacteriaceae_Mycolicibacter algericus_1288388_GFG84267.1
Actinomycetes_Mycobacteriales_Mycobacteriaceae_Mycolicibacter senuensis_386913_GFG70256.1
Actinomycetes_Mycobacteriales_Mycobacteriaceae_Mycolicibacter longobardus_1108812_ORW06714.1
Actinomycetes_Mycobacteriales_Mycobacteriaceae_Mycolicibacter hiberniae_29314_BBZ22377.1
Actinomycetes_Mycobacteriales_Mycobacteriaceae_Mycolicibacter virginiensis_1795032_ULP48863.1
Actinomycetes_Mycobacteriales_Mycobacteriaceae_Mycolicibacter minnesotensis_1118379_BBY34840.1
Actinomycetes_Mycobacteriales_Mycobacteriaceae_Mycolicibacter arupensis_342002_OQZ95679.1
Actinomycetes_Mycobacteriales_Mycobacteriaceae_Mycolicibacillus trivialis_1798_WP_085110003.1
Actinomycetes_Mycobacteriales_Mycobacteriaceae_Mycolicibacillus trivialis_1798_ORX04523.1
Actinomycetes_Mycobacteriales_Mycobacteriaceae_Mycolicibacillus parakoreensis_1069221_ULN53689.1
Actinomycetes_Mycobacteriales_Mycobacteriaceae_Mycolicibacillus parakoreensis_1069221_MCV7314936.1
Actinomycetes_Mycobacteriales_Mycobacteriaceae_Mycolicibacillus koreensis_1069220_OSC26112.1
Actinomycetes_Mycobacteriales_Mycobacteriaceae_Mycolicibacillus koreensis_1069220_MCV7249739.1
Actinomycetes_Mycobacteriales_Mycobacteriaceae_Mycolicibacillus koreensis_1069220_BBY52898.1
Actinomycetes_Mycobacteriales_Mycobacteriaceae_Mycobacterium branderi_43348_BBZ12893.1
Actinomycetes_Mycobacteriales_Mycobacteriaceae_Mycobacterium leprae_1769_AWV49019.1
Actinomycetes_Mycobacteriales_Mycobacteriaceae_Mycobacterium conspicuum_44010_BBZ40799.1
Actinomycetes_Mycobacteriales_Mycobacteriaceae_Mycobacterium florentinum_292462_BBX81211.1
Actinomycetes_Mycobacteriales_Mycobacteriaceae_Mycobacterium paraintracellulare_1138383_BCO83155.1
Actinomycetes_Mycobacteriales_Mycobacteriaceae_Mycobacterium seoulense_386911_BBY01966.1
Actinomycetes_Mycobacteriales_Mycobacteriaceae_Mycobacterium marinum_1131442_CDM78042.1
Actinomycetes_Mycobacteriales_Mycobacteriaceae_Mycobacterium basiliense_2094119_VDM89972.1
Actinomycetes_Mycobacteriales_Mycobacteriaceae_Mycobacterium kubicae_120959_QNI08049.1
Actinomycetes_Mycobacteriales_Mycobacteriaceae_Mycobacterium tuberculosis_83332_CCP44059.1
79 91 100 63 100 100
100 100 100 73 48
51 100 70 99 100 92
86 100 63 55 61 100 83 97
56 100 90 75
100 100 73 100 100 100
60 47 100 60 81 100
99 48 100 91 100 28
95 71 55 75 96 66
100 96 100 82 100
46 75 100 61 80 96 50 100 99
67 100 36 100 100 99 73 68
100 68 40 100
100 80 85
100 71 100 97 39 74 100 62 100 91 86
100 99 95 100 100 85 100 53
100 99 100 100 100 76 97 99 68 43 100
67 100 99 98 99 96 100 98 79 100 99 99 44 100 90 100 56 100 63 77
100 48 87 81 100 73 100 89 96 100 83 89 100
93 100 93 42 58 100 100 56 37 100 100
100 100 100 94 100 100
90 100 100 90 99 61 100 80 60 87 63
100 100 100 95 63 93 89 78 100
100 79 100 100 65 30 64 100 71 74 65 63 100
99 100 99 99 70 99 100 100 81 100
83 78 92 94 100 72 81 100 91 66 100
76 90 66 71
61 98 61 64 100
100 85 62 93 71 65 53 44 76 100
99 89 100 55 24 97 77 84 58 39 99
100 100 100 100 100 71 81
80 74 99 78 51 44 78 73 72

**Supplementary Figure 3.** Maximum-likelihood phylogeny of WecA homologues in Actinobacteria. The tree shows the distribution and evolutionary relationships of WecA proteins across Mycobacteriales and other actinobacterial orders. Taxonomic groups are distinguished by colored tip-label backgrounds. This tree corresponds to the complete phylogeny underlying Figure 4a.

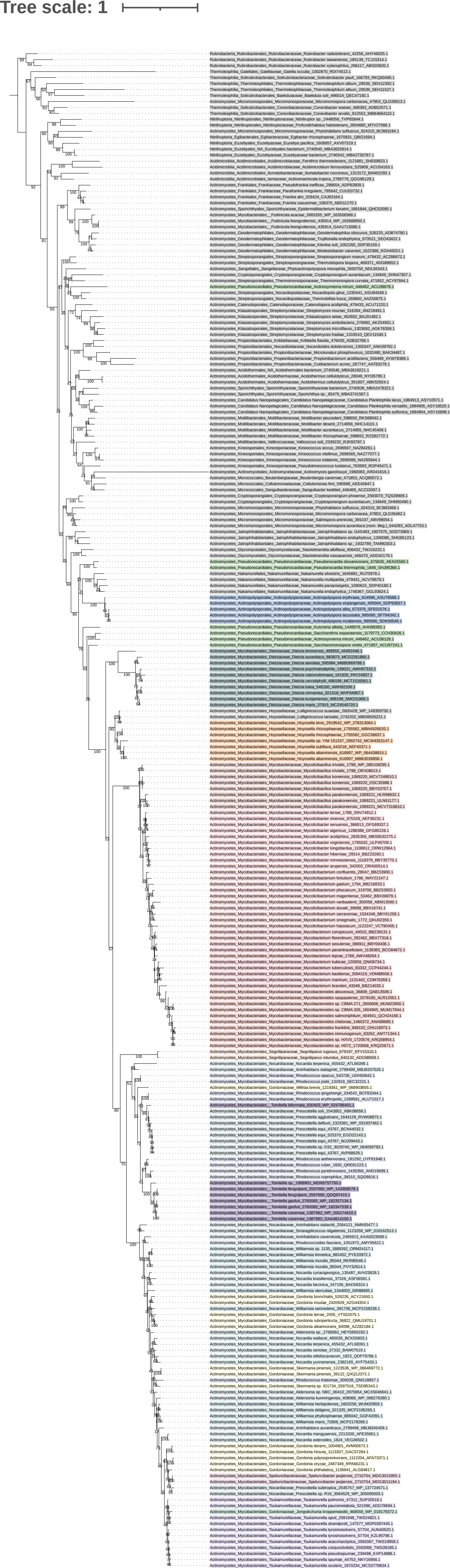

Tree scale: 1
Rubrobacteria_Rubrobacterales_Rubrobacteraceae_Rubrobacter radiotolerans_42256_AHY46025.1
Rubrobacteria_Rubrobacterales_Rubrobacteraceae_Rubrobacter taiwanensis_185139_TCJ15314.1
Rubrobacteria_Rubrobacterales_Rubrobacteraceae_Rubrobacter xylanophilus_266117_ABG03820.1
Thermoleophilia_Gaiellales_Gaiellaceae_Gaiella occulta_1002870_RDI74513.1
Thermoleophilia_Solirubrobacterales_Solirubrobacteraceae_Solirubrobacter pauli_166793_RKQ93495.1
Thermoleophilia_Thermoleophilales_Thermoleophilaceae_Thermoleophilum album_29539_SEH12392.1
Thermoleophilia_Thermoleophilales_Thermoleophilaceae_Thermoleophilum album_29539_SEH11527.1
Thermoleophilia_Solirubrobacterales_Baekduiaceae_Baekduia soli_496014_QEC47192.1
Actinomycetes_Micromonosporales_Micromonosporaceae_Micromonospora carbonacea_47853_QLD28913.1
Thermoleophilia_Solirubrobacterales_Conexibacteraceae_Conexibacter woesei_469383_ADB52571.1
Thermoleophilia_Solirubrobacterales_Conexibacteraceae_Conexibacter arvalis_912552_MBB4664110.1
Nitriliruptoria_Nitriliruptorales_Nitriliruptoraceae_Nitriliruptor sp._2448056_TVP65844.1
Nitriliruptoria_Nitriliruptorales_Nitriliruptoraceae_Profundirhabdus halotolerans_2604685_MTV27066.1
Actinomycetes_Micromonosporales_Micromonosporaceae_Phytohabitans suffuscus_624315_BCB83194.1
Nitriliruptoria_Egibacterales_Egibacteraceae_Egibacter rhizosphaerae_1670831_QBI21694.1
Nitriliruptoria_Euzebyales_Euzebyaceae_Euzebya pacifica_1608957_AXV07319.1
Nitriliruptoria_Euzebyales_NA_Euzebyales bacterium_2740540_MBA3620814.1
Nitriliruptoria_Euzebyales_Euzebyaceae_Euzebyaceae bacterium_2740542_MBA2730787.1
Acidimicrobiia_Acidimicrobiales_Acidimicrobiaceae_Ferrithrix thermotolerans_1121881_SHE69823.1
Acidimicrobiia_Acidimicrobiales_Acidimicrobiaceae_Acidimicrobium ferrooxidans_525909_ACU54163.1
Acidimicrobiia_Acidimicrobiales_Ilumatobacteraceae_Ilumatobacter coccineus_1313172_BAN02282.1
Acidimicrobiia_Acidimicrobiales_Iamiaceae_Actinomarinicola tropica_2789776_QGG95129.1
Actinomycetes_Frankiales_Frankiaceae_Pseudofrankia inefficax_298654_ADP82809.1
Actinomycetes_Frankiales_Frankiaceae_Parafrankia irregularis_795642_CUU53732.1
Actinomycetes_Frankiales_Frankiaceae_Frankia alni_326424_CAJ63164.1
Actinomycetes_Frankiales_Frankiaceae_Frankia casuarinae_106370_ABD11270.1
Actinomycetes_Sporichthyales_Sporichthyaceae_Epidermidibacterium keratini_1891644_QHC02095.1
Actinomycetes_Mycobacteriales__Fodinicola acaciae_2681555_WP_163506366.1
Actinomycetes_Mycobacteriales__Fodinicola feengrottensis_435914_WP_163568950.1
Actinomycetes_Mycobacteriales__Fodinicola feengrottensis_435914_GAA1713080.1
Actinomycetes_Geodermatophilales_Geodermatophilaceae_Geodermatophilus obscurus_526225_ADB74790.1
Actinomycetes_Geodermatophilales_Geodermatophilaceae_Trujillonella endophytica_673521_SEO43422.1
Actinomycetes_Geodermatophilales_Geodermatophilaceae_Klenkia soli_1052260_SDP35159.1
Actinomycetes_Geodermatophilales_Geodermatophilaceae_Modestobacter caceresii_1522368_KGH45021.1
Actinomycetes_Streptosporangiales_Streptosporangiaceae_Streptosporangium roseum_479432_ACZ88672.1
Actinomycetes_Streptosporangiales_Streptosporangiaceae_Thermobispora bispora_469371_ADG88652.1
Actinomycetes_Jiangellales_Jiangellaceae_Phytoactinopolyspora mesophila_2650750_NDL56343.1
Actinomycetes_Cryptosporangiales_Cryptosporangiaceae_Cryptosporangium aurantiacum_134849_SHN47307.1
Actinomycetes_Streptosporangiales_Thermomonosporaceae_Thermomonospora curvata_471852_ACY97844.1
Actinomycetes_Pseudonocardiales_Pseudonocardiaceae_Actinosynnema mirum_446462_ACU38678.1
Actinomycetes_Streptosporangiales_Nocardiopsidaceae_Nocardiopsis gilva_1235441_ASU84348.1
Actinomycetes_Streptosporangiales_Nocardiopsidaceae_Thermobifida fusca_269800_AAZ55875.1
Actinomycetes_Catenulisporales_Catenulisporaceae_Catenulispora acidiphila_479433_ACU71220.1
Actinomycetes_Kitasatosporales_Streptomycetaceae_Streptomyces noursei_316284_ANZ19481.1
Actinomycetes_Kitasatosporales_Streptomycetaceae_Kitasatospora setae_452652_BAJ31482.1
Actinomycetes_Kitasatosporales_Streptomycetaceae_Streptomyces ambofaciens_278992_AKZ54931.1
Actinomycetes_Kitasatosporales_Streptomycetaceae_Streptomyces microflavus_1303692_AGK76356.1
Actinomycetes_Kitasatosporales_Streptomycetaceae_Streptomyces fradiae_1319510_QEV11540.1
Actinomycetes_Propionibacteriales_Kribbellaceae_Kribbella flavida_479435_ADB32768.1
Actinomycetes_Propionibacteriales_Nocardioidaceae_Nocardioides dokdonensis_1300347_ANH39792.1
Actinomycetes_Propionibacteriales_Propionibacteriaceae_Microlunatus phosphovorus_1032480_BAK34487.1
Actinomycetes_Propionibacteriales_Propionibacteriaceae_Propionibacterium acidifaciens_556499_AYW78389.1
Actinomycetes_Propionibacteriales_Propionibacteriaceae_Cutibacterium acnes_267747_AAT83279.1
Actinomycetes_Acidothermales_NA_Acidothermales bacterium_2740546_MBA3619221.1
Actinomycetes_Acidothermales_Acidothermaceae_Acidothermus cellulolyticus_28049_NYI35795.1
Actinomycetes_Acidothermales_Acidothermaceae_Acidothermus cellulolyticus_351607_ABK52924.1
Actinomycetes_Sporichthyales_Sporichthyaceae_Sporichthyaceae bacterium_2740536_MBA2478321.1
Actinomycetes_Sporichthyales_Sporichthyaceae_Sporichthya sp._65475_MBA3741567.1
Actinomycetes_Candidatus Nanopelagicales_Candidatus Nanopelagicaceae_Candidatus Planktophila lacus_1884913_ASY10571.1
Actinomycetes_Candidatus Nanopelagicales_Candidatus Nanopelagicaceae_Candidatus Planktophila versatilis_1884905_ASY18520.1
Actinomycetes_Candidatus Nanopelagicales_Candidatus Nanopelagicaceae_Candidatus Planktophila sulfonica_1884904_ASY15898.1
Actinomycetes_Motilibacterales_Motilibacteraceae_Motilibacter peucedani_598650_RKS68042.1
Actinomycetes_Motilibacterales_Motilibacteraceae_Motilibacter deserti_2714956_NHC14101.1
Actinomycetes_Motilibacterales_Motilibacteraceae_Motilibacter aurantiacus_2714955_NHC45409.1
Actinomycetes_Motilibacterales_Motilibacteraceae_Motilibacter rhizosphaerae_598652_RZS82772.1
Actinomycetes_Motilibacterales_Vallicoccaceae_Vallicoccus soli_2339232_RJK93787.1
Actinomycetes_Kineosporiales_Kineosporiaceae_Kineococcus siccus_2696567_NAZ84261.1
Actinomycetes_Kineosporiales_Kineosporiaceae_Kineococcus vitellinus_2696565_NAZ77077.1
Actinomycetes_Kineosporiales_Kineosporiaceae_Kineococcus indalonis_2696566_NAZ85944.1
Actinomycetes_Kineosporiales_Kineosporiaceae_Pseudokineococcus lusitanus_763993_ROP45471.1
Actinomycetes_Actinomycetales_Actinomycetaceae_Actinomyces gaoshouyii_1960083_ARD41816.1
Actinomycetes_Micrococcales_Beutenbergiaceae_Beutenbergia cavernae_471853_ACQ80572.1
Actinomycetes_Micrococcales_Cellulomonadaceae_Cellulomonas fimi_590998_AEE45847.1
Actinomycetes_Micrococcales_Sanguibacteraceae_Sanguibacter keddieii_446469_ACZ22097.1
Actinomycetes_Cryptosporangiales_Cryptosporangiaceae_Cryptosporangium phraense_2593070_TQS39909.1
Actinomycetes_Cryptosporangiales_Cryptosporangiaceae_Cryptosporangium aurantiacum_134849_SHM50490.1
Actinomycetes_Micromonosporales_Micromonosporaceae_Phytohabitans suffuscus_624315_BCB83368.1
Actinomycetes_Micromonosporales_Micromonosporaceae_Micromonospora carbonacea_47853_QLD26482.1
Actinomycetes_Micromonosporales_Micromonosporaceae_Salinispora arenicola_391037_ABV99054.1
Actinomycetes_Micromonosporales_Micromonosporaceae_Micromonospora aurantiaca (nom. illeg.)_644283_ADL47753.1
Actinomycetes_Jatrophihabitantales_Jatrophihabitantaceae_Jatrophihabitans sp. GAS493_1907575_SOD73969.1
Actinomycetes_Jatrophihabitantales_Jatrophihabitantaceae_Jatrophihabitans endophyticus_1206085_SHG85123.1
Actinomycetes_Jatrophihabitantales_Jatrophihabitantaceae_Jatrophihabitans sp._1932789_TAM90303.1
Actinomycetes_Glycomycetales_Glycomycetaceae_Stackebrandtia albiflava_406432_TWJ16222.1
Actinomycetes_Glycomycetales_Glycomycetaceae_Stackebrandtia nassauensis_446470_ADD42179.1
Actinomycetes_Pseudonocardiales_Pseudonocardiaceae_Pseudonocardia dioxanivorans_675635_AEA25560.1
Actinomycetes_Pseudonocardiales_Pseudonocardiaceae_Pseudonocardia thermophila_1848_SHJ95366.1
Actinomycetes_Nakamurellales_Nakamurellaceae_Nakamurella silvestris_1645681_RIJ70978.1
Actinomycetes_Nakamurellales_Nakamurellaceae_Nakamurella multipartita_479431_ACV78679.1
Actinomycetes_Nakamurellales_Nakamurellaceae_Nakamurella panacisegetis_1090615_SDP40180.1
Actinomycetes_Nakamurellales_Nakamurellaceae_Nakamurella endophytica_1748367_GGL93624.1
Actinomycetes_Actinopolysporales_Actinopolysporaceae_Actinopolyspora erythraea_414996_ASU78586.1
Actinomycetes_Actinopolysporales_Actinopolysporaceae_Actinopolyspora xinjiangensis_405564_SDP93837.1
Actinomycetes_Actinopolysporales_Actinopolysporaceae_Actinopolyspora alba_673379_SFE01576.1
Actinomycetes_Actinopolysporales_Actinopolysporaceae_Actinopolyspora lacussalsi_995060_SFT94342.1
Actinomycetes_Actinopolysporales_Actinopolysporaceae_Actinopolyspora mzabensis_995066_SDK00546.1
Actinomycetes_Pseudonocardiales_Pseudonocardiaceae_Kutzneria albida_1449976_AHH96365.1
Actinomycetes_Pseudonocardiales_Pseudonocardiaceae_Saccharothrix espanaensis_1179773_CCH30426.1
Actinomycetes_Pseudonocardiales_Pseudonocardiaceae_Actinosynnema mirum_446462_ACU36126.1
Actinomycetes_Pseudonocardiales_Pseudonocardiaceae_Saccharomonospora viridis_471857_ACU97241.1
Actinomycetes_Mycobacteriales_Dietziaceae_Dietzia timorensis_499555_ANI92446.1
Actinomycetes_Mycobacteriales_Dietziaceae_Dietzia aurantiaca_983873_MCD2261860.1
Actinomycetes_Mycobacteriales_Dietziaceae_Dietzia aerolata_595984_MBB0969786.1
Actinomycetes_Mycobacteriales_Dietziaceae_Dietzia psychralcaliphila_139021_AWH97310.1
Actinomycetes_Mycobacteriales_Dietziaceae_Dietzia natronolimnaea_161920_PAY24837.1
Actinomycetes_Mycobacteriales_Dietziaceae_Dietzia cercidiphylli_498199_MCT1516561.1
Actinomycetes_Mycobacteriales_Dietziaceae_Dietzia lutea_546160_AWH92106.1
Actinomycetes_Mycobacteriales_Dietziaceae_Dietzia cinnamea_321318_WVF64957.1
Actinomycetes_Mycobacteriales_Dietziaceae_Dietzia kunjamensis_498198_SMO31966.1
Actinomycetes_Mycobacteriales_Dietziaceae_Dietzia maris_37915_MCZ4540720.1
Actinomycetes_Mycobacteriales_Hoyosellaceae_Lolliginicoccus suaedae_2605429_WP_149359750.1
Actinomycetes_Mycobacteriales_Hoyosellaceae_Lolliginicoccus lacisalsi_2742202_MBD8505221.1
Actinomycetes_Mycobacteriales_Hoyosellaceae_Hoyosella levis_2919542_WP_278313064.1
Actinomycetes_Mycobacteriales_Hoyosellaceae_Hoyosella rhizosphaerae_1755582_MBN4926520.1
Actinomycetes_Mycobacteriales_Hoyosellaceae_Hoyosella rhizosphaerae_1755582_GGC58637.1
Actinomycetes_Mycobacteriales_Hoyosellaceae_Hoyosella sp. YIM 151337_2992742_MCW4353147.1
Actinomycetes_Mycobacteriales_Hoyosellaceae_Hoyosella subflava_443218_AEF40371.1
Actinomycetes_Mycobacteriales_Hoyosellaceae_Hoyosella altamirensis_616997_WP_064438815.1
Actinomycetes_Mycobacteriales_Hoyosellaceae_Hoyosella altamirensis_616997_MBB3039858.1
Actinomycetes_Mycobacteriales_Mycobacteriaceae_Mycolicibacillus trivialis_1798_WP_085108295.1
Actinomycetes_Mycobacteriales_Mycobacteriaceae_Mycolicibacillus trivialis_1798_ORX08013.1
Actinomycetes_Mycobacteriales_Mycobacteriaceae_Mycolicibacillus koreensis_1069220_MCV7248910.1
Actinomycetes_Mycobacteriales_Mycobacteriaceae_Mycolicibacillus koreensis_1069220_OSC35988.1
Actinomycetes_Mycobacteriales_Mycobacteriaceae_Mycolicibacillus koreensis_1069220_BBY53757.1
Actinomycetes_Mycobacteriales_Mycobacteriaceae_Mycolicibacillus parakoreensis_1069221_HLR98632.1
Actinomycetes_Mycobacteriales_Mycobacteriaceae_Mycolicibacillus parakoreensis_1069221_ULN51177.1
Actinomycetes_Mycobacteriales_Mycobacteriaceae_Mycolicibacillus parakoreensis_1069221_MCV7316810.1
Actinomycetes_Mycobacteriales_Mycobacteriaceae_Mycolicibacter terrae_1788_SNV74912.1
Actinomycetes_Mycobacteriales_Mycobacteriaceae_Mycolicibacter sinensis_875328_AEF36231.1
Actinomycetes_Mycobacteriales_Mycobacteriaceae_Mycolicibacter senuensis_386913_GFG69337.1
Actinomycetes_Mycobacteriales_Mycobacteriaceae_Mycolicibacter algericus_1288388_GFG85228.1
Actinomycetes_Mycobacteriales_Mycobacteriaceae_Mycolicibacter acidiphilus_2835306_MBS9532275.1
Actinomycetes_Mycobacteriales_Mycobacteriaceae_Mycolicibacter virginiensis_1795032_ULP45709.1
Actinomycetes_Mycobacteriales_Mycobacteriaceae_Mycolicibacter longobardus_1108812_ORW12964.1
Actinomycetes_Mycobacteriales_Mycobacteriaceae_Mycolicibacter hiberniae_29314_BBZ23260.1
Actinomycetes_Mycobacteriales_Mycobacteriaceae_Mycolicibacter minnesotensis_1118379_BBY35770.1
Actinomycetes_Mycobacteriales_Mycobacteriaceae_Mycolicibacter arupensis_342002_ORA00514.1
Actinomycetes_Mycobacteriales_Mycobacteriaceae_Mycolicibacterium confluentis_28047_BBZ33900.1
Actinomycetes_Mycobacteriales_Mycobacteriaceae_Mycolicibacterium fortuitum_1766_WAY22147.1
Actinomycetes_Mycobacteriales_Mycobacteriaceae_Mycolicibacterium gadium_1794_BBZ16833.1
Actinomycetes_Mycobacteriales_Mycobacteriaceae_Mycolicibacterium phocaicum_319706_BBZ53920.1
Actinomycetes_Mycobacteriales_Mycobacteriaceae_Mycolicibacterium mageritense_53462_BBX36879.1
Actinomycetes_Mycobacteriales_Mycobacteriaceae_Mycolicibacterium vanbaalenii_350058_ABM13560.1
Actinomycetes_Mycobacteriales_Mycobacteriaceae_Mycolicibacterium duvalii_39688_BBX16741.1
Actinomycetes_Mycobacteriales_Mycobacteriaceae_Mycolicibacterium sarraceniae_1534348_BBY61258.1
Actinomycetes_Mycobacteriales_Mycobacteriaceae_Mycolicibacterium smegmatis_1772_QKU02359.1
Actinomycetes_Mycobacteriales_Mycobacteriaceae_Mycolicibacterium hassiacum_1122247_VCT90405.1
Actinomycetes_Mycobacteriales_Mycobacteriaceae_Mycobacterium conspicuum_44010_BBZ39131.1
Actinomycetes_Mycobacteriales_Mycobacteriaceae_Mycobacterium florentinum_292462_BBX77318.1
Actinomycetes_Mycobacteriales_Mycobacteriaceae_Mycobacterium seoulense_386911_BBY00436.1
Actinomycetes_Mycobacteriales_Mycobacteriaceae_Mycobacterium paraintracellulare_1138383_BCO84672.1
Actinomycetes_Mycobacteriales_Mycobacteriaceae_Mycobacterium leprae_1769_AWV48264.1
Actinomycetes_Mycobacteriales_Mycobacteriaceae_Mycobacterium kubicae_120959_QNI06734.1
Actinomycetes_Mycobacteriales_Mycobacteriaceae_Mycobacterium tuberculosis_83332_CCP44244.1
Actinomycetes_Mycobacteriales_Mycobacteriaceae_Mycobacterium basiliense_2094119_VDM88556.1
Actinomycetes_Mycobacteriales_Mycobacteriaceae_Mycobacterium marinum_1131442_CDM76359.1
Actinomycetes_Mycobacteriales_Mycobacteriaceae_Mycobacterium branderi_43348_BBZ14035.1
Actinomycetes_Mycobacteriales_Mycobacteriaceae_Mycobacteroides abscessus_36809_QAB13506.1
Actinomycetes_Mycobacteriales_Mycobacteriaceae_Mycobacteroides saopaulense_1578165_ALR12051.1
Actinomycetes_Mycobacteriales_Mycobacteriaceae_Mycobacteroides sp. CBMA 271_2606608_MUM22800.1
Actinomycetes_Mycobacteriales_Mycobacteriaceae_Mycobacteroides sp. CBMA 326_1904945_MUM17944.1
Actinomycetes_Mycobacteriales_Mycobacteriaceae_Mycobacteroides salmoniphilum_404941_QCH24160.1
Actinomycetes_Mycobacteriales_Mycobacteriaceae_Mycobacteroides chelonae_1460372_ANA98688.1
Actinomycetes_Mycobacteriales_Mycobacteriaceae_Mycobacteroides franklinii_948102_OHU18973.1
Actinomycetes_Mycobacteriales_Mycobacteriaceae_Mycobacteroides immunogenum_83262_AMT71344.1
Actinomycetes_Mycobacteriales_Mycobacteriaceae_Mycobacteroides sp. HXVII_1720576_KRQ58954.1
Actinomycetes_Mycobacteriales_Mycobacteriaceae_Mycobacteroides sp. H072_1720568_KRQ22671.1
Actinomycetes_Mycobacteriales_Segniliparaceae_Segniliparus rugosus_679197_EFV15110.1
Actinomycetes_Mycobacteriales_Segniliparaceae_Segniliparus rotundus_640132_ADG98958.1
Actinomycetes_Mycobacteriales_Nocardiaceae_Nocardia terpenica_455432_ATL66398.1
Actinomycetes_Mycobacteriales_Nocardiaceae_Antrihabitans stalagmiti_2799499_MBJ8337526.1
Actinomycetes_Mycobacteriales_Nocardiaceae_Rhodococcus opacus_543736_UDH00642.1
Actinomycetes_Mycobacteriales_Nocardiaceae_Rhodococcus jostii_132919_SEC32221.1
Actinomycetes_Mycobacteriales_Gordoniaceae_Millisia brevis_1219361_WP_066903655.1
Actinomycetes_Mycobacteriales_Nocardiaceae_Rhodococcus qingshengii_334542_BCF83344.1
Actinomycetes_Mycobacteriales_Nocardiaceae_Rhodococcus erythropolis_1289591_ALU71017.1
Actinomycetes_Mycobacteriales__Tomitella biformata_630403_WP_024796401.1
Actinomycetes_Mycobacteriales_Nocardiaceae_Prescottella soli_1543852_XBK08658.1
Actinomycetes_Mycobacteriales_Nocardiaceae_Prescottella agglutinans_1644129_RVW08873.1
Actinomycetes_Mycobacteriales_Nocardiaceae_Prescottella defluvii_1323361_WP_031937462.1
Actinomycetes_Mycobacteriales_Nocardiaceae_Prescottella equi_43767_BCN44032.1
Actinomycetes_Mycobacteriales_Nocardiaceae_Prescottella equi_525370_EGD22143.1
Actinomycetes_Mycobacteriales_Nocardiaceae_Prescottella equi_43767_WJJ09443.1
Actinomycetes_Mycobacteriales_Nocardiaceae_Prescottella sp. D32_3029740_WP_064058793.1
Actinomycetes_Mycobacteriales_Nocardiaceae_Prescottella equi_43767_AVP68629.1
Actinomycetes_Mycobacteriales_Nocardiaceae_Rhodococcus aetherivorans_191292_UYF91948.1
Actinomycetes_Mycobacteriales_Nocardiaceae_Rhodococcus ruber_1830_QRE81223.1
Actinomycetes_Mycobacteriales_Nocardiaceae_Rhodococcus pyridinivorans_1435356_AHD19699.1
Actinomycetes_Mycobacteriales_Nocardiaceae_Rhodococcus coprophilus_38310_SQI28816.1
Actinomycetes_Mycobacteriales__Tomitella sp._1968901_MDN5757700.1
Actinomycetes_Mycobacteriales__Tomitella fengzijianii_2597660_WP_143908079.1
Actinomycetes_Mycobacteriales__Tomitella fengzijianii_2597660_QDQ97415.1
Actinomycetes_Mycobacteriales__Tomitella gaofuii_2760083_WP_182357134.1
Actinomycetes_Mycobacteriales__Tomitella gaofuii_2760083_WP_182347539.1
Actinomycetes_Mycobacteriales__Tomitella cavernea_1387982_WP_200174610.1
Actinomycetes_Mycobacteriales__Tomitella cavernea_1387982_GAA4814100.1
Actinomycetes_Mycobacteriales_Nocardiaceae_Antrihabitans stalactiti_2584121_NMN93477.1
Actinomycetes_Mycobacteriales_Nocardiaceae_Smaragdicoccus niigatensis_1123258_WP_018162513.1
Actinomycetes_Mycobacteriales_Nocardiaceae_Antrihabitans cavernicola_2495913_KAA0023589.1
Actinomycetes_Mycobacteriales_Nocardiaceae_Rhodococcoides fascians_1051973_AMY55622.1
Actinomycetes_Mycobacteriales_Nocardiaceae_Williamsia sp. 1135_1889262_ORM24117.1
Actinomycetes_Mycobacteriales_Nocardiaceae_Williamsia limnetica_882452_PYE20972.1
Actinomycetes_Mycobacteriales_Nocardiaceae_Williamsia muralis_85044_RKR95546.1
Actinomycetes_Mycobacteriales_Nocardiaceae_Williamsia muralis_85044_PVY32614.1
Actinomycetes_Mycobacteriales_Nocardiaceae_Nocardia cyriacigeorgica_135487_AVH23828.1
Actinomycetes_Mycobacteriales_Nocardiaceae_Nocardia brasiliensis_37326_ASF06581.1
Actinomycetes_Mycobacteriales_Nocardiaceae_Nocardia farcinica_247156_BAD58324.1
Actinomycetes_Mycobacteriales_Nocardiaceae_Williamsia sterculiae_1344003_SIR88685.1
Actinomycetes_Mycobacteriales_Gordoniaceae_Gordonia bronchialis_526226_ACY21650.1
Actinomycetes_Mycobacteriales_Gordoniaceae_Gordonia insulae_2420509_AZG44354.1
Actinomycetes_Mycobacteriales_Nocardiaceae_Williamsia serinedens_391736_MCP2159238.1
Actinomycetes_Mycobacteriales_Gordoniaceae_Gordonia terrae_2055_VTS52075.1
Actinomycetes_Mycobacteriales_Gordoniaceae_Gordonia rubripertincta_36822_QMU19701.1
Actinomycetes_Mycobacteriales_Gordoniaceae_Gordonia alkanivorans_84096_AZZ82184.1
Actinomycetes_Mycobacteriales_Nocardiaceae_Aldersonia sp._2768362_HEY5856192.1
Actinomycetes_Mycobacteriales_Nocardiaceae_Nocardia wallacei_480035_BCK55803.1
Actinomycetes_Mycobacteriales_Nocardiaceae_Nocardia terpenica_455432_ATL68391.1
Actinomycetes_Mycobacteriales_Nocardiaceae_Nocardia seriolae_37332_BAW07519.1
Actinomycetes_Mycobacteriales_Nocardiaceae_Nocardia otitidiscaviarum_1823_QDP79786.1
Actinomycetes_Mycobacteriales_Nocardiaceae_Nocardia yunnanensis_2382165_AYF75433.1
Actinomycetes_Mycobacteriales_Gordoniaceae_Skermania pinensis_1223536_WP_066469772.1
Actinomycetes_Mycobacteriales_Gordoniaceae_Skermania pinensis_39122_QXQ12372.1
Actinomycetes_Mycobacteriales_Nocardiaceae_Rhodococcus triatomae_300028_QNG18857.1
Actinomycetes_Mycobacteriales_Gordoniaceae_Skermania sp. ID1734_2597516_TSD95343.1
Actinomycetes_Mycobacteriales_Nocardiaceae_Aldersonia sp. NBC_00410_2975954_MCX5046641.1
Actinomycetes_Mycobacteriales_Nocardiaceae_Aldersonia kunmingensis_408066_WP_068276280.1
Actinomycetes_Mycobacteriales_Nocardiaceae_Williamsia herbipolensis_1603258_WUM20659.1
Actinomycetes_Mycobacteriales_Nocardiaceae_Williamsia deligens_321325_MCP2195265.1
Actinomycetes_Mycobacteriales_Nocardiaceae_Williamsia phyllosphaerae_885042_GGF42091.1
Actinomycetes_Mycobacteriales_Nocardiaceae_Williamsia maris_72806_MCP2178299.1
Actinomycetes_Mycobacteriales_Nocardiaceae_Antrihabitans auranticaus_2799498_MBJ8345409.1
Actinomycetes_Mycobacteriales_Nocardiaceae_Nocardia mangyaensis_2213200_APE35651.1
Actinomycetes_Mycobacteriales_Nocardiaceae_Nocardia asteroides_1824_VEG36502.1
Actinomycetes_Mycobacteriales_Gordoniaceae_Gordonia iterans_1004901_AVM00672.1
Actinomycetes_Mycobacteriales_Gordoniaceae_Gordonia hirsuta_1121927_GAC57264.1
Actinomycetes_Mycobacteriales_Gordoniaceae_Gordonia polyisoprenivorans_1112204_AFA73371.1
Actinomycetes_Mycobacteriales_Gordoniaceae_Gordonia oryzae_2487349_RPA66231.1
Actinomycetes_Mycobacteriales_Gordoniaceae_Gordonia phthalatica_1136941_ALG84817.1
Actinomycetes_Mycobacteriales_Speluncibacteraceae_Speluncibacter jeojiensis_2710754_MDG3015955.1
Actinomycetes_Mycobacteriales_Speluncibacteraceae_Speluncibacter jeojiensis_2710754_MDG3011194.1
Actinomycetes_Mycobacteriales_Nocardiaceae_Prescottella subtropica_2545757_WP_137724571.1
Actinomycetes_Mycobacteriales_Nocardiaceae_Prescottella sp. R16_3064529_WP_305095003.1
Actinomycetes_Mycobacteriales_Tsukamurellaceae_Tsukamurella pulmonis_47312_SUP20518.1
Actinomycetes_Mycobacteriales_Tsukamurellaceae_Tsukamurella paurometabola_521096_ADG78694.1
Actinomycetes_Mycobacteriales_Gordoniaceae_Jongsikchunia kroppenstedtii_468556_WP_018179372.1
Actinomycetes_Mycobacteriales_Tsukamurellaceae_Tsukamurella sputi_2591848_TWS24821.1
Actinomycetes_Mycobacteriales_Tsukamurellaceae_Tsukamurella strandjordii_147577_MDP0397445.1
Actinomycetes_Mycobacteriales_Tsukamurellaceae_Tsukamurella tyrosinosolvens_57704_AUN40520.1
Actinomycetes_Mycobacteriales_Tsukamurellaceae_Tsukamurella tyrosinosolvens_57704_KZL95796.1
Actinomycetes_Mycobacteriales_Tsukamurellaceae_Tsukamurella asaccharolytica_2592067_TWS19958.1
Actinomycetes_Mycobacteriales_Tsukamurellaceae_Tsukamurella conjunctivitidis_2592068_TWS28185.1
Actinomycetes_Mycobacteriales_Tsukamurellaceae_Tsukamurella pseudospumae_239498_KXP14888.1
Actinomycetes_Mycobacteriales_Tsukamurellaceae_Tsukamurella spumae_44753_NKY16956.1
Actinomycetes_Mycobacteriales_Tsukamurellaceae_Tsukamurella ocularis_1970234_MCS3779834.1

**Supplementary Figure 4.** Maximum-likelihood phylogeny of InhA homologues in Actinobacteria. The tree shows the distribution and evolutionary relationships of InhA proteins across Mycobacteriales and other actinobacterial orders. Taxonomic groups are distinguished by colored tip-label backgrounds. This tree corresponds to the complete phylogeny underlying Figure 4b.

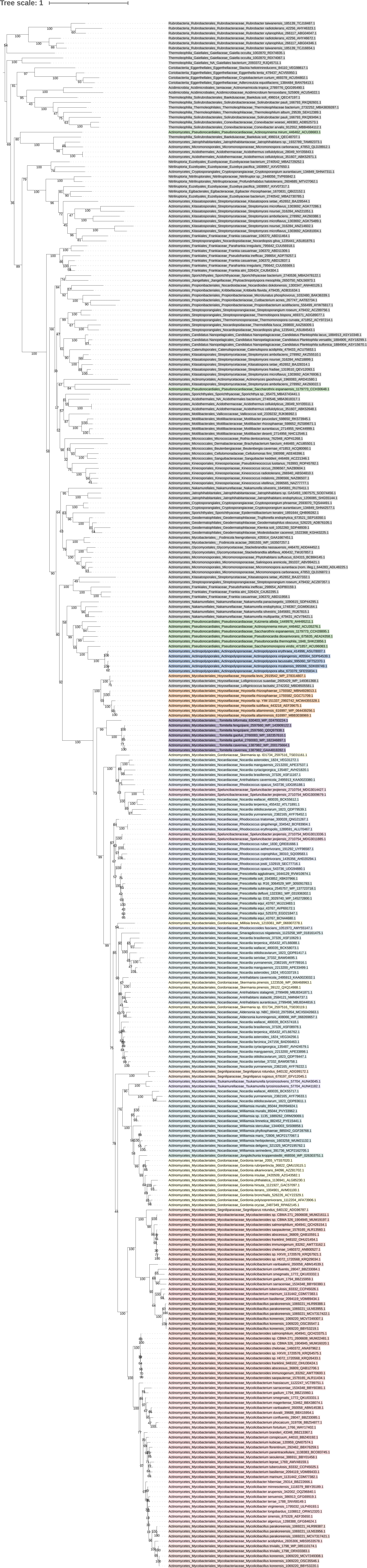

Tree scale: 1
Rubrobacteria_Rubrobacterales_Rubrobacteraceae_Rubrobacter taiwanensis_185139_TCJ18487.1
Rubrobacteria_Rubrobacterales_Rubrobacteraceae_Rubrobacter radiotolerans_42256_AHY46323.1
Rubrobacteria_Rubrobacterales_Rubrobacteraceae_Rubrobacter xylanophilus_266117_ABG04047.1
Rubrobacteria_Rubrobacterales_Rubrobacteraceae_Rubrobacter radiotolerans_42256_AHY46672.1
Rubrobacteria_Rubrobacterales_Rubrobacteraceae_Rubrobacter xylanophilus_266117_ABG04346.1
Rubrobacteria_Rubrobacterales_Rubrobacteraceae_Rubrobacter taiwanensis_185139_TCJ16654.1
Thermoleophilia_Gaiellales_Gaiellaceae_Gaiella occulta_1002870_RDI74835.1
Thermoleophilia_Gaiellales_Gaiellaceae_Gaiella occulta_1002870_RDI74067.1
Thermoleophilia_Gaiellales_NA_Gaiellales bacterium_2093372_RJQ45711.1
Coriobacteriia_Eggerthellales_Eggerthellaceae_Slackia heliotrinireducens_84110_VEG98617.1
Coriobacteriia_Eggerthellales_Eggerthellaceae_Eggerthella lenta_479437_ACV55950.1
Coriobacteriia_Eggerthellales_Eggerthellaceae_Cryptobacterium curtum_469378_ACU94802.1
Coriobacteriia_Eggerthellales_Eggerthellaceae_Adlercreutzia equolifaciens_1384484_BAN76413.1
Acidimicrobiia_Acidimicrobiales_Iamiaceae_Actinomarinicola tropica_2789776_QGG95490.1
Acidimicrobiia_Acidimicrobiales_Acidimicrobiaceae_Acidimicrobium ferrooxidans_525909_ACU54022.1
Thermoleophilia_Solirubrobacterales_Baekduiaceae_Baekduia soli_496014_QEC47197.1
Thermoleophilia_Solirubrobacterales_Solirubrobacteraceae_Solirubrobacter pauli_166793_RKQ92601.1
Thermoleophilia_Thermoleophilales_Thermoleophilaceae_Thermoleophilaceae bacterium_2732252_MBA3839287.1
Thermoleophilia_Thermoleophilales_Thermoleophilaceae_Thermoleophilum album_29539_SEH12389.1
Thermoleophilia_Solirubrobacterales_Solirubrobacteraceae_Solirubrobacter pauli_166793_RKQ93494.1
Thermoleophilia_Solirubrobacterales_Conexibacteraceae_Conexibacter woesei_469383_ADB52573.1
Thermoleophilia_Solirubrobacterales_Conexibacteraceae_Conexibacter arvalis_912552_MBB4664112.1
Actinomycetes_Pseudonocardiales_Pseudonocardiaceae_Actinosynnema mirum_446462_ACU38683.1
Thermoleophilia_Solirubrobacterales_Baekduiaceae_Baekduia soli_496014_QEC48707.1
Actinomycetes_Jatrophihabitantales_Jatrophihabitantaceae_Jatrophihabitans sp._1932789_TAM82373.1
Actinomycetes_Micromonosporales_Micromonosporaceae_Micromonospora carbonacea_47853_QLD28912.1
Actinomycetes_Acidothermales_Acidothermaceae_Acidothermus cellulolyticus_28049_NYI35843.1
Actinomycetes_Acidothermales_Acidothermaceae_Acidothermus cellulolyticus_351607_ABK52971.1
Nitriliruptoria_Euzebyales_Euzebyaceae_Euzebyaceae bacterium_2740542_MBA2729252.1
Nitriliruptoria_Euzebyales_Euzebyaceae_Euzebya pacifica_1608957_AXV07650.1
Actinomycetes_Cryptosporangiales_Cryptosporangiaceae_Cryptosporangium aurantiacum_134849_SHN47311.1
Nitriliruptoria_Nitriliruptorales_Nitriliruptoraceae_Nitriliruptor sp._2448056_TVP65842.1
Nitriliruptoria_Nitriliruptorales_Nitriliruptoraceae_Profundirhabdus halotolerans_2604685_MTV27062.1
Nitriliruptoria_Euzebyales_Euzebyaceae_Euzebya pacifica_1608957_AXV07317.1
Nitriliruptoria_Egibacterales_Egibacteraceae_Egibacter rhizosphaerae_1670831_QBI22152.1
Nitriliruptoria_Euzebyales_Euzebyaceae_Euzebyaceae bacterium_2740542_MBA2730785.1
Actinomycetes_Kitasatosporales_Streptomycetaceae_Kitasatospora setae_452652_BAJ28544.1
Actinomycetes_Kitasatosporales_Streptomycetaceae_Streptomyces microflavus_1303692_AGK77286.1
Actinomycetes_Kitasatosporales_Streptomycetaceae_Streptomyces noursei_316284_ANZ21051.1
Actinomycetes_Kitasatosporales_Streptomycetaceae_Streptomyces ambofaciens_278992_AKZ60388.1
Actinomycetes_Kitasatosporales_Streptomycetaceae_Streptomyces microflavus_1303692_AGK75489.1
Actinomycetes_Kitasatosporales_Streptomycetaceae_Streptomyces noursei_316284_ANZ14602.1
Actinomycetes_Kitasatosporales_Streptomycetaceae_Streptomyces microflavus_1303692_AGK81004.1
Actinomycetes_Frankiales_Frankiaceae_Frankia casuarinae_106370_ABD11464.1
Actinomycetes_Streptosporangiales_Nocardiopsidaceae_Nocardiopsis gilva_1235441_ASU81879.1
Actinomycetes_Frankiales_Frankiaceae_Parafrankia irregularis_795642_CUU56918.1
Actinomycetes_Frankiales_Frankiaceae_Frankia casuarinae_106370_ABD11309.1
Actinomycetes_Frankiales_Frankiaceae_Pseudofrankia inefficax_298654_ADP79257.1
Actinomycetes_Frankiales_Frankiaceae_Frankia casuarinae_106370_ABD12837.1
Actinomycetes_Frankiales_Frankiaceae_Parafrankia irregularis_795642_CUU55569.1
Actinomycetes_Frankiales_Frankiaceae_Frankia alni_326424_CAJ64304.1
Actinomycetes_Sporichthyales_Sporichthyaceae_Sporichthyaceae bacterium_2740536_MBA2478122.1
Actinomycetes_Jiangellales_Jiangellaceae_Phytoactinopolyspora mesophila_2650750_NDL56973.1
Actinomycetes_Propionibacteriales_Nocardioidaceae_Nocardioides dokdonensis_1300347_ANH40126.1
Actinomycetes_Propionibacteriales_Kribbellaceae_Kribbella flavida_479435_ADB31634.1
Actinomycetes_Propionibacteriales_Propionibacteriaceae_Microlunatus phosphovorus_1032480_BAK36339.1
Actinomycetes_Propionibacteriales_Propionibacteriaceae_Cutibacterium acnes_267747_AAT82734.1
Actinomycetes_Propionibacteriales_Propionibacteriaceae_Propionibacterium acidifaciens_556499_AYW76817.1
Actinomycetes_Streptosporangiales_Streptosporangiaceae_Streptosporangium roseum_479432_ACZ89756.1
Actinomycetes_Streptosporangiales_Streptosporangiaceae_Thermobispora bispora_469371_ADG89077.1
Actinomycetes_Streptosporangiales_Thermomonosporaceae_Thermomonospora curvata_471852_ACY97214.1
Actinomycetes_Streptosporangiales_Nocardiopsidaceae_Thermobifida fusca_269800_AAZ56009.1
Actinomycetes_Streptosporangiales_Nocardiopsidaceae_Nocardiopsis gilva_1235441_ASU84543.1
Actinomycetes_Candidatus Nanopelagicales_Candidatus Nanopelagicaceae_Candidatus Planktophila lacus_1884913_ASY10348.1
Actinomycetes_Candidatus Nanopelagicales_Candidatus Nanopelagicaceae_Candidatus Planktophila versatilis_1884905_ASY18299.1
Actinomycetes_Candidatus Nanopelagicales_Candidatus Nanopelagicaceae_Candidatus Planktophila sulfonica_1884904_ASY15670.1
Actinomycetes_Catenulisporales_Catenulisporaceae_Catenulispora acidiphila_479433_ACU75653.1
Actinomycetes_Kitasatosporales_Streptomycetaceae_Streptomyces ambofaciens_278992_AKZ55510.1
Actinomycetes_Kitasatosporales_Streptomycetaceae_Streptomyces noursei_316284_ANZ18899.1
Actinomycetes_Kitasatosporales_Streptomycetaceae_Kitasatospora setae_452652_BAJ28314.1
Actinomycetes_Kitasatosporales_Streptomycetaceae_Streptomyces fradiae_1319510_QEV12093.1
Actinomycetes_Kitasatosporales_Streptomycetaceae_Streptomyces microflavus_1303692_AGK76936.1
Actinomycetes_Actinomycetales_Actinomycetaceae_Actinomyces gaoshouyii_1960083_ARD41580.1
Actinomycetes_Kitasatosporales_Streptomycetaceae_Streptomyces ambofaciens_278992_AKZ60022.1
Actinomycetes_Pseudonocardiales_Pseudonocardiaceae_Saccharothrix espanaensis_1179773_CCH30648.1
Actinomycetes_Sporichthyales_Sporichthyaceae_Sporichthya sp._65475_MBA3743441.1
Actinomycetes_Acidothermales_NA_Acidothermales bacterium_2740546_MBA3618317.1
Actinomycetes_Acidothermales_Acidothermaceae_Acidothermus cellulolyticus_28049_NYI35511.1
Actinomycetes_Acidothermales_Acidothermaceae_Acidothermus cellulolyticus_351607_ABK52648.1
Actinomycetes_Motilibacterales_Vallicoccaceae_Vallicoccus soli_2339232_RJK96992.1
Actinomycetes_Motilibacterales_Motilibacteraceae_Motilibacter peucedani_598650_RKS73945.1
Actinomycetes_Motilibacterales_Motilibacteraceae_Motilibacter rhizosphaerae_598652_RZS89671.1
Actinomycetes_Motilibacterales_Motilibacteraceae_Motilibacter aurantiacus_2714955_NHC44999.1
Actinomycetes_Motilibacterales_Motilibacteraceae_Motilibacter deserti_2714956_NHC12546.1
Actinomycetes_Micrococcales_Micrococcaceae_Rothia dentocariosa_762948_ADP41268.1
Actinomycetes_Micrococcales_Dermabacteraceae_Brachybacterium faecium_446465_ACU85501.1
Actinomycetes_Micrococcales_Beutenbergiaceae_Beutenbergia cavernae_471853_ACQ80060.1
Actinomycetes_Micrococcales_Cellulomonadaceae_Cellulomonas fimi_590998_AEE46396.1
Actinomycetes_Micrococcales_Sanguibacteraceae_Sanguibacter keddieii_446469_ACZ21346.1
Actinomycetes_Kineosporiales_Kineosporiaceae_Pseudokineococcus lusitanus_763993_ROP45782.1
Actinomycetes_Kineosporiales_Kineosporiaceae_Kineococcus siccus_2696567_NAZ80604.1
Actinomycetes_Kineosporiales_Kineosporiaceae_Kineococcus radiotolerans_266940_ABS04810.1
Actinomycetes_Kineosporiales_Kineosporiaceae_Kineococcus indalonis_2696566_NAZ86507.1
Actinomycetes_Kineosporiales_Kineosporiaceae_Kineococcus vitellinus_2696565_NAZ77777.1
Actinomycetes_Nakamurellales_Nakamurellaceae_Nakamurella silvestris_1645681_RIJ76411.1
Actinomycetes_Jatrophihabitantales_Jatrophihabitantaceae_Jatrophihabitans sp. GAS493_1907575_SOD74456.1
Actinomycetes_Jatrophihabitantales_Jatrophihabitantaceae_Jatrophihabitans endophyticus_1206085_SHG55144.1
Actinomycetes_Cryptosporangiales_Cryptosporangiaceae_Cryptosporangium phraense_2593070_TQS44491.1
Actinomycetes_Cryptosporangiales_Cryptosporangiaceae_Cryptosporangium aurantiacum_134849_SHN42577.1
Actinomycetes_Sporichthyales_Sporichthyaceae_Epidermidibacterium keratini_1891644_QHB99282.1
Actinomycetes_Geodermatophilales_Geodermatophilaceae_Trujillonella endophytica_673521_SEP18350.1
Actinomycetes_Geodermatophilales_Geodermatophilaceae_Geodermatophilus obscurus_526225_ADB76105.1
Actinomycetes_Geodermatophilales_Geodermatophilaceae_Klenkia soli_1052260_SDP48939.1
Actinomycetes_Geodermatophilales_Geodermatophilaceae_Modestobacter caceresii_1522368_KGH43225.1
Actinomycetes_Mycobacteriales__Fodinicola feengrottensis_435914_GAA1667451.1
Actinomycetes_Mycobacteriales__Fodinicola acaciae_2681555_WP_163507257.1
Actinomycetes_Glycomycetales_Glycomycetaceae_Stackebrandtia nassauensis_446470_ADD44452.1
Actinomycetes_Glycomycetales_Glycomycetaceae_Stackebrandtia albiflava_406432_TWJ07857.1
Actinomycetes_Micromonosporales_Micromonosporaceae_Phytohabitans suffuscus_624315_BCB84145.1
Actinomycetes_Micromonosporales_Micromonosporaceae_Salinispora arenicola_391037_ABV99421.1
Actinomycetes_Micromonosporales_Micromonosporaceae_Micromonospora aurantiaca (nom. illeg.)_644283_ADL48225.1
Actinomycetes_Micromonosporales_Micromonosporaceae_Micromonospora carbonacea_47853_QLD26872.1
Actinomycetes_Kitasatosporales_Streptomycetaceae_Kitasatospora setae_452652_BAJ27332.1
Actinomycetes_Streptosporangiales_Streptosporangiaceae_Streptosporangium roseum_479432_ACZ87357.1
Actinomycetes_Frankiales_Frankiaceae_Pseudofrankia inefficax_298654_ADP80159.1
Actinomycetes_Frankiales_Frankiaceae_Frankia alni_326424_CAJ62295.1
Actinomycetes_Frankiales_Frankiaceae_Frankia casuarinae_106370_ABD11958.1
Actinomycetes_Nakamurellales_Nakamurellaceae_Nakamurella panacisegetis_1090615_SDP44295.1
Actinomycetes_Nakamurellales_Nakamurellaceae_Nakamurella endophytica_1748367_GGM06164.1
Actinomycetes_Nakamurellales_Nakamurellaceae_Nakamurella silvestris_1645681_RIJ67815.1
Actinomycetes_Nakamurellales_Nakamurellaceae_Nakamurella multipartita_479431_ACV78421.1
Actinomycetes_Pseudonocardiales_Pseudonocardiaceae_Kutzneria albida_1449976_AHH95211.1
Actinomycetes_Pseudonocardiales_Pseudonocardiaceae_Actinosynnema mirum_446462_ACU35276.1
Actinomycetes_Pseudonocardiales_Pseudonocardiaceae_Saccharothrix espanaensis_1179773_CCH28895.1
Actinomycetes_Pseudonocardiales_Pseudonocardiaceae_Pseudonocardia dioxanivorans_675635_AEA24358.1
Actinomycetes_Pseudonocardiales_Pseudonocardiaceae_Pseudonocardia thermophila_1848_SHK23856.1
Actinomycetes_Pseudonocardiales_Pseudonocardiaceae_Saccharomonospora viridis_471857_ACU96083.1
Actinomycetes_Actinopolysporales_Actinopolysporaceae_Actinopolyspora erythraea_414996_ASU78007.1
Actinomycetes_Actinopolysporales_Actinopolysporaceae_Actinopolyspora xinjiangensis_405564_SDP64539.1
Actinomycetes_Actinopolysporales_Actinopolysporaceae_Actinopolyspora lacussalsi_995060_SFT52370.1
Actinomycetes_Actinopolysporales_Actinopolysporaceae_Actinopolyspora mzabensis_995066_SDK69749.1
Actinomycetes_Actinopolysporales_Actinopolysporaceae_Actinopolyspora alba_673379_SFE55834.1
Actinomycetes_Mycobacteriales_Hoyosellaceae_Hoyosella levis_2919542_WP_278314807.1
Actinomycetes_Mycobacteriales_Hoyosellaceae_Lolliginicoccus suaedae_2605429_WP_149361368.1
Actinomycetes_Mycobacteriales_Hoyosellaceae_Lolliginicoccus lacisalsi_2742202_MBD8505581.1
Actinomycetes_Mycobacteriales_Hoyosellaceae_Hoyosella rhizosphaerae_1755582_MBN4928013.1
Actinomycetes_Mycobacteriales_Hoyosellaceae_Hoyosella rhizosphaerae_1755582_GGC71709.1
Actinomycetes_Mycobacteriales_Hoyosellaceae_Hoyosella sp. YIM 151337_2992742_MCW4355328.1
Actinomycetes_Mycobacteriales_Hoyosellaceae_Hoyosella subflava_443218_AEF39675.1
Actinomycetes_Mycobacteriales_Hoyosellaceae_Hoyosella altamirensis_616997_WP_064439256.1
Actinomycetes_Mycobacteriales_Hoyosellaceae_Hoyosella altamirensis_616997_MBB3038969.1
Actinomycetes_Mycobacteriales__Tomitella biformata_630403_WP_024793224.1
Actinomycetes_Mycobacteriales__Tomitella fengzijianii_2597660_WP_143909122.1
Actinomycetes_Mycobacteriales__Tomitella fengzijianii_2597660_QDQ97938.1
Actinomycetes_Mycobacteriales__Tomitella gaofuii_2760083_WP_182357610.1
Actinomycetes_Mycobacteriales__Tomitella gaofuii_2760083_WP_182346897.1
Actinomycetes_Mycobacteriales__Tomitella cavernea_1387982_WP_200175664.1
Actinomycetes_Mycobacteriales__Tomitella cavernea_1387982_GAA4818282.1
Actinomycetes_Mycobacteriales_Gordoniaceae_Skermania sp. ID1734_2597516_TSE01161.1
Actinomycetes_Mycobacteriales_Nocardiaceae_Nocardia asteroides_1824_VEG31272.1
Actinomycetes_Mycobacteriales_Nocardiaceae_Nocardia mangyaensis_2213200_APE37537.1
Actinomycetes_Mycobacteriales_Nocardiaceae_Nocardia cyriacigeorgica_135487_AVH21820.1
Actinomycetes_Mycobacteriales_Nocardiaceae_Nocardia brasiliensis_37326_ASF11167.1
Actinomycetes_Mycobacteriales_Nocardiaceae_Antrihabitans cavernicola_2495913_KAA0023380.1
Actinomycetes_Mycobacteriales_Nocardiaceae_Rhodococcus opacus_543736_UDG95188.1
Actinomycetes_Mycobacteriales_Speluncibacteraceae_Speluncibacter jeojiensis_2710754_MDG3014427.1
Actinomycetes_Mycobacteriales_Speluncibacteraceae_Speluncibacter jeojiensis_2710754_MDG3009679.1
Actinomycetes_Mycobacteriales_Nocardiaceae_Nocardia wallacei_480035_BCK55612.1
Actinomycetes_Mycobacteriales_Nocardiaceae_Nocardia terpenica_455432_ATL71891.1
Actinomycetes_Mycobacteriales_Nocardiaceae_Nocardia otitidiscaviarum_1823_QDP79539.1
Actinomycetes_Mycobacteriales_Nocardiaceae_Nocardia yunnanensis_2382165_AYF76452.1
Actinomycetes_Mycobacteriales_Nocardiaceae_Rhodococcus triatomae_300028_QNG21267.1
Actinomycetes_Mycobacteriales_Nocardiaceae_Rhodococcus qingshengii_334542_BCF83904.1
Actinomycetes_Mycobacteriales_Nocardiaceae_Rhodococcus erythropolis_1289591_ALU70467.1
Actinomycetes_Mycobacteriales_Speluncibacteraceae_Speluncibacter jeojiensis_2710754_MDG3013336.1
Actinomycetes_Mycobacteriales_Speluncibacteraceae_Speluncibacter jeojiensis_2710754_MDG3011885.1
Actinomycetes_Mycobacteriales_Nocardiaceae_Rhodococcus ruber_1830_QRE81666.1
Actinomycetes_Mycobacteriales_Nocardiaceae_Rhodococcus aetherivorans_191292_UYF96587.1
Actinomycetes_Mycobacteriales_Nocardiaceae_Rhodococcus coprophilus_38310_SQI39583.1
Actinomycetes_Mycobacteriales_Nocardiaceae_Rhodococcus pyridinivorans_1435356_AHD20294.1
Actinomycetes_Mycobacteriales_Nocardiaceae_Rhodococcus jostii_132919_SEC77716.1
Actinomycetes_Mycobacteriales_Nocardiaceae_Rhodococcus opacus_543736_UDG94880.1
Actinomycetes_Mycobacteriales_Nocardiaceae_Prescottella agglutinans_1644129_RVW10974.1
Actinomycetes_Mycobacteriales_Nocardiaceae_Prescottella soli_1543852_XBK07966.1
Actinomycetes_Mycobacteriales_Nocardiaceae_Prescottella sp. R16_3064529_WP_305091783.1
Actinomycetes_Mycobacteriales_Nocardiaceae_Prescottella subtropica_2545757_WP_137723718.1
Actinomycetes_Mycobacteriales_Nocardiaceae_Prescottella defluvii_1323361_WP_031936302.1
Actinomycetes_Mycobacteriales_Nocardiaceae_Prescottella sp. D32_3029740_WP_145272800.1
Actinomycetes_Mycobacteriales_Nocardiaceae_Prescottella equi_43767_WJJ13483.1
Actinomycetes_Mycobacteriales_Nocardiaceae_Prescottella equi_43767_AVP69172.1
Actinomycetes_Mycobacteriales_Nocardiaceae_Prescottella equi_525370_EGD21847.1
Actinomycetes_Mycobacteriales_Nocardiaceae_Prescottella equi_43767_BCN44680.1
Actinomycetes_Mycobacteriales_Gordoniaceae_Millisia brevis_1219361_WP_066907278.1
Actinomycetes_Mycobacteriales_Nocardiaceae_Rhodococcoides fascians_1051973_AMY55147.1
Actinomycetes_Mycobacteriales_Nocardiaceae_Smaragdicoccus niigatensis_1123258_WP_018161475.1
Actinomycetes_Mycobacteriales_Nocardiaceae_Nocardia brasiliensis_37326_ASF10629.1
Actinomycetes_Mycobacteriales_Nocardiaceae_Nocardia terpenica_455432_ATL66088.1
Actinomycetes_Mycobacteriales_Nocardiaceae_Nocardia wallacei_480035_BCK58073.1
Actinomycetes_Mycobacteriales_Nocardiaceae_Nocardia otitidiscaviarum_1823_QDP81417.1
Actinomycetes_Mycobacteriales_Nocardiaceae_Nocardia seriolae_37332_BAW04695.1
Actinomycetes_Mycobacteriales_Nocardiaceae_Nocardia yunnanensis_2382165_AYF78916.1
Actinomycetes_Mycobacteriales_Nocardiaceae_Nocardia mangyaensis_2213200_APE33499.1
Actinomycetes_Mycobacteriales_Nocardiaceae_Nocardia asteroides_1824_VEG33719.1
Actinomycetes_Mycobacteriales_Nocardiaceae_Antrihabitans cavernicola_2495913_KAA0023032.1
Actinomycetes_Mycobacteriales_Gordoniaceae_Skermania pinensis_1223536_WP_066468963.1
Actinomycetes_Mycobacteriales_Gordoniaceae_Skermania pinensis_39122_QXQ14988.1
Actinomycetes_Mycobacteriales_Nocardiaceae_Antrihabitans stalagmiti_2799499_MBJ8341871.1
Actinomycetes_Mycobacteriales_Nocardiaceae_Antrihabitans stalactiti_2584121_NMN94737.1
Actinomycetes_Mycobacteriales_Nocardiaceae_Antrihabitans auranticaus_2799498_MBJ8344816.1
Actinomycetes_Mycobacteriales_Gordoniaceae_Skermania sp. ID1734_2597516_TSE00119.1
Actinomycetes_Mycobacteriales_Nocardiaceae_Aldersonia sp. NBC_00410_2975954_MCX5042663.1
Actinomycetes_Mycobacteriales_Nocardiaceae_Aldersonia kunmingensis_408066_WP_068269657.1
Actinomycetes_Mycobacteriales_Nocardiaceae_Nocardia wallacei_480035_BCK57418.1
Actinomycetes_Mycobacteriales_Nocardiaceae_Nocardia brasiliensis_37326_ASF08978.1
Actinomycetes_Mycobacteriales_Nocardiaceae_Nocardia terpenica_455432_ATL66762.1
Actinomycetes_Mycobacteriales_Nocardiaceae_Nocardia asteroides_1824_VEG34256.1
Actinomycetes_Mycobacteriales_Nocardiaceae_Nocardia farcinica_247156_BAD56463.1
Actinomycetes_Mycobacteriales_Nocardiaceae_Nocardia cyriacigeorgica_135487_AVH24579.1
Actinomycetes_Mycobacteriales_Nocardiaceae_Nocardia mangyaensis_2213200_APE33898.1
Actinomycetes_Mycobacteriales_Nocardiaceae_Nocardia otitidiscaviarum_1823_QDP78447.1
Actinomycetes_Mycobacteriales_Nocardiaceae_Nocardia seriolae_37332_BAW08758.1
Actinomycetes_Mycobacteriales_Nocardiaceae_Nocardia yunnanensis_2382165_AYF78222.1
Actinomycetes_Mycobacteriales_Segniliparaceae_Segniliparus rotundus_640132_ADG99172.1
Actinomycetes_Mycobacteriales_Segniliparaceae_Segniliparus rugosus_679197_EFV12045.1
Actinomycetes_Mycobacteriales_Tsukamurellaceae_Tsukamurella tyrosinosolvens_57704_AUN43045.1
Actinomycetes_Mycobacteriales_Tsukamurellaceae_Tsukamurella tyrosinosolvens_57704_AUN41182.1
Actinomycetes_Mycobacteriales_Nocardiaceae_Nocardia wallacei_480035_BCK55717.1
Actinomycetes_Mycobacteriales_Nocardiaceae_Nocardia yunnanensis_2382165_AYF79633.1
Actinomycetes_Mycobacteriales_Nocardiaceae_Nocardia otitidiscaviarum_1823_QDP83611.1
Actinomycetes_Mycobacteriales_Nocardiaceae_Williamsia muralis_85044_RKR94924.1
Actinomycetes_Mycobacteriales_Nocardiaceae_Williamsia muralis_85044_PVY33962.1
Actinomycetes_Mycobacteriales_Nocardiaceae_Williamsia sp. 1135_1889262_ORM29069.1
Actinomycetes_Mycobacteriales_Nocardiaceae_Williamsia limnetica_882452_PYE15441.1
Actinomycetes_Mycobacteriales_Nocardiaceae_Williamsia sterculiae_1344003_SIS08858.1
Actinomycetes_Mycobacteriales_Nocardiaceae_Williamsia phyllosphaerae_885042_GGF28768.1
Actinomycetes_Mycobacteriales_Nocardiaceae_Williamsia maris_72806_MCP2177067.1
Actinomycetes_Mycobacteriales_Nocardiaceae_Williamsia herbipolensis_1603258_WUM21132.1
Actinomycetes_Mycobacteriales_Nocardiaceae_Williamsia deligens_321325_MCP2195762.1
Actinomycetes_Mycobacteriales_Nocardiaceae_Williamsia serinedens_391736_MCP2162705.1
Actinomycetes_Mycobacteriales_Gordoniaceae_Jongsikchunia kroppenstedtii_468556_WP_026303751.1
Actinomycetes_Mycobacteriales_Gordoniaceae_Gordonia terrae_2055_VTS57020.1
Actinomycetes_Mycobacteriales_Gordoniaceae_Gordonia rubripertincta_36822_QMU19115.1
Actinomycetes_Mycobacteriales_Gordoniaceae_Gordonia alkanivorans_84096_AZZ81702.1
Actinomycetes_Mycobacteriales_Gordoniaceae_Gordonia insulae_2420509_AZG43582.1
Actinomycetes_Mycobacteriales_Gordoniaceae_Gordonia phthalatica_1136941_ALG85230.1
Actinomycetes_Mycobacteriales_Gordoniaceae_Gordonia hirsuta_1121927_GAC57097.1
Actinomycetes_Mycobacteriales_Gordoniaceae_Gordonia iterans_1004901_AVM01100.1
Actinomycetes_Mycobacteriales_Gordoniaceae_Gordonia bronchialis_526226_ACY22329.1
Actinomycetes_Mycobacteriales_Gordoniaceae_Gordonia polyisoprenivorans_1112204_AFA73906.1
Actinomycetes_Mycobacteriales_Gordoniaceae_Gordonia oryzae_2487349_RPA62145.1
Actinomycetes_Mycobacteriales_Segniliparaceae_Segniliparus rotundus_640132_ADG96787.1
Actinomycetes_Mycobacteriales_Mycobacteriaceae_Mycobacteroides sp. CBMA 271_2606608_MUM21611.1
Actinomycetes_Mycobacteriales_Mycobacteriaceae_Mycobacteroides sp. CBMA 326_1904945_MUM19197.1
Actinomycetes_Mycobacteriales_Mycobacteriaceae_Mycobacteroides salmoniphilum_404941_QCH26154.1
Actinomycetes_Mycobacteriales_Mycobacteriaceae_Mycobacteroides saopaulense_1578165_ALR13560.1
Actinomycetes_Mycobacteriales_Mycobacteriaceae_Mycobacteroides abscessus_36809_QAB10591.1
Actinomycetes_Mycobacteriales_Mycobacteriaceae_Mycobacteroides franklinii_948102_OHU21454.1
Actinomycetes_Mycobacteriales_Mycobacteriaceae_Mycobacteroides immunogenum_83262_AMT73162.1
Actinomycetes_Mycobacteriales_Mycobacteriaceae_Mycobacteroides chelonae_1460372_ANB00527.1
Actinomycetes_Mycobacteriales_Mycobacteriaceae_Mycobacteroides sp. HXVII_1720576_KRQ57921.1
Actinomycetes_Mycobacteriales_Mycobacteriaceae_Mycobacteroides sp. H072_1720568_KRQ29034.1
Actinomycetes_Mycobacteriales_Mycobacteriaceae_Mycolicibacterium vanbaalenii_350058_ABM14539.1
Actinomycetes_Mycobacteriales_Mycobacteriaceae_Mycolicibacterium confluentis_28047_BBZ33084.1
Actinomycetes_Mycobacteriales_Mycobacteriaceae_Mycolicibacterium smegmatis_1772_QKU03332.1
Actinomycetes_Mycobacteriales_Mycobacteriaceae_Mycolicibacterium gadium_1794_BBZ15959.1
Actinomycetes_Mycobacteriales_Mycobacteriaceae_Mycolicibacterium sarraceniae_1534348_BBY60380.1
Actinomycetes_Mycobacteriales_Mycobacteriaceae_Mycobacterium tuberculosis_83332_CCP45026.1
Actinomycetes_Mycobacteriales_Mycobacteriaceae_Mycobacterium marinum_1131442_CDM77383.1
Actinomycetes_Mycobacteriales_Mycobacteriaceae_Mycobacterium basiliense_2094119_VDM89434.1
Actinomycetes_Mycobacteriales_Mycobacteriaceae_Mycolicibacillus parakoreensis_1069221_HLR99388.1
Actinomycetes_Mycobacteriales_Mycobacteriaceae_Mycolicibacillus parakoreensis_1069221_ULN53955.1
Actinomycetes_Mycobacteriales_Mycobacteriaceae_Mycolicibacillus parakoreensis_1069221_MCV7317422.1
Actinomycetes_Mycobacteriales_Mycobacteriaceae_Mycolicibacillus koreensis_1069220_MCV7249307.1
Actinomycetes_Mycobacteriales_Mycobacteriaceae_Mycolicibacillus koreensis_1069220_OSC35547.1
Actinomycetes_Mycobacteriales_Mycobacteriaceae_Mycolicibacillus koreensis_1069220_BBY53219.1
Actinomycetes_Mycobacteriales_Mycobacteriaceae_Mycobacteroides salmoniphilum_404941_QCH23375.1
Actinomycetes_Mycobacteriales_Mycobacteriaceae_Mycobacteroides sp. CBMA 271_2606608_MUM22481.1
Actinomycetes_Mycobacteriales_Mycobacteriaceae_Mycobacteroides sp. CBMA 326_1904945_MUM16020.1
Actinomycetes_Mycobacteriales_Mycobacteriaceae_Mycobacteroides chelonae_1460372_ANA97962.1
Actinomycetes_Mycobacteriales_Mycobacteriaceae_Mycobacteroides sp. HXVII_1720576_KRQ54575.1
Actinomycetes_Mycobacteriales_Mycobacteriaceae_Mycobacteroides sp. H072_1720568_KRQ26433.1
Actinomycetes_Mycobacteriales_Mycobacteriaceae_Mycobacteroides franklinii_948102_OHU30424.1
Actinomycetes_Mycobacteriales_Mycobacteriaceae_Mycobacteroides abscessus_36809_QAB12706.1
Actinomycetes_Mycobacteriales_Mycobacteriaceae_Mycobacteroides immunogenum_83262_AMT70600.1
Actinomycetes_Mycobacteriales_Mycobacteriaceae_Mycobacteroides saopaulense_1578165_ALR11434.1
Actinomycetes_Mycobacteriales_Mycobacteriaceae_Mycolicibacterium hassiacum_1122247_VCT89751.1
Actinomycetes_Mycobacteriales_Mycobacteriaceae_Mycolicibacterium sarraceniae_1534348_BBY60381.1
Actinomycetes_Mycobacteriales_Mycobacteriaceae_Mycolicibacterium gadium_1794_BBZ15960.1
Actinomycetes_Mycobacteriales_Mycobacteriaceae_Mycolicibacterium smegmatis_1772_QKU03331.1
Actinomycetes_Mycobacteriales_Mycobacteriaceae_Mycolicibacterium mageritense_53462_BBX38074.1
Actinomycetes_Mycobacteriales_Mycobacteriaceae_Mycolicibacterium vanbaalenii_350058_ABM14538.1
Actinomycetes_Mycobacteriales_Mycobacteriaceae_Mycolicibacterium duvalii_39688_BBX15954.1
Actinomycetes_Mycobacteriales_Mycobacteriaceae_Mycolicibacterium confluentis_28047_BBZ33085.1
Actinomycetes_Mycobacteriales_Mycobacteriaceae_Mycolicibacterium phocaicum_319706_BBZ54877.1
Actinomycetes_Mycobacteriales_Mycobacteriaceae_Mycolicibacterium fortuitum_1766_WAY17402.1
Actinomycetes_Mycobacteriales_Mycobacteriaceae_Mycobacterium branderi_43348_BBZ13367.1
Actinomycetes_Mycobacteriales_Mycobacteriaceae_Mycobacterium conspicuum_44010_BBZ40192.1
Actinomycetes_Mycobacteriales_Mycobacteriaceae_Mycobacterium kubicae_120959_QNI07574.1
Actinomycetes_Mycobacteriales_Mycobacteriaceae_Mycobacterium florentinum_292462_BBX76259.1
Actinomycetes_Mycobacteriales_Mycobacteriaceae_Mycobacterium paraintracellulare_1138383_BCO83745.1
Actinomycetes_Mycobacteriales_Mycobacteriaceae_Mycobacterium seoulense_386911_BBY01458.1
Actinomycetes_Mycobacteriales_Mycobacteriaceae_Mycobacterium leprae_1769_AWV48159.1
Actinomycetes_Mycobacteriales_Mycobacteriaceae_Mycobacterium tuberculosis_83332_CCP45025.1
Actinomycetes_Mycobacteriales_Mycobacteriaceae_Mycobacterium basiliense_2094119_VDM89433.1
Actinomycetes_Mycobacteriales_Mycobacteriaceae_Mycobacterium marinum_1131442_CDM77382.1
Actinomycetes_Mycobacteriales_Mycobacteriaceae_Mycolicibacter hiberniae_29314_BBZ22666.1
Actinomycetes_Mycobacteriales_Mycobacteriaceae_Mycolicibacter minnesotensis_1118379_BBY35189.1
Actinomycetes_Mycobacteriales_Mycobacteriaceae_Mycolicibacter arupensis_342002_OQZ96840.1
Actinomycetes_Mycobacteriales_Mycobacteriaceae_Mycolicibacter senuensis_386913_GFG69919.1
Actinomycetes_Mycobacteriales_Mycobacteriaceae_Mycolicibacter terrae_1788_SNV68149.1
Actinomycetes_Mycobacteriales_Mycobacteriaceae_Mycolicibacter virginiensis_1795032_ULP49193.1
Actinomycetes_Mycobacteriales_Mycobacteriaceae_Mycolicibacter longobardus_1108812_ORW12320.1
Actinomycetes_Mycobacteriales_Mycobacteriaceae_Mycolicibacter sinensis_875328_AEF35650.1
Actinomycetes_Mycobacteriales_Mycobacteriaceae_Mycolicibacter algericus_1288388_GFG84624.1
Actinomycetes_Mycobacteriales_Mycobacteriaceae_Mycolicibacillus parakoreensis_1069221_HLR99387.1
Actinomycetes_Mycobacteriales_Mycobacteriaceae_Mycolicibacillus parakoreensis_1069221_ULN53956.1
Actinomycetes_Mycobacteriales_Mycobacteriaceae_Mycolicibacillus parakoreensis_1069221_MCV7317421.1
Actinomycetes_Mycobacteriales_Mycobacteriaceae_Mycolicibacter acidiphilus_2835306_MBS9533578.1
Actinomycetes_Mycobacteriales_Mycobacteriaceae_Mycolicibacillus trivialis_1798_WP_085110174.1
Actinomycetes_Mycobacteriales_Mycobacteriaceae_Mycolicibacillus trivialis_1798_ORX03383.1
Actinomycetes_Mycobacteriales_Mycobacteriaceae_Mycolicibacillus koreensis_1069220_MCV7249308.1
Actinomycetes_Mycobacteriales_Mycobacteriaceae_Mycolicibacillus koreensis_1069220_OSC35546.1
Actinomycetes_Mycobacteriales_Mycobacteriaceae_Mycolicibacillus koreensis_1069220_BBY53220.1
100 60 100 100 54 88 100 97 100 93 81 100 95 43 100 47 75 63 100
80 69 100 46 98 100 100 74 79 100 100 81 90 96 36 100 72 47 100 45 100 96 81
100 100 86 100 89 58 74 84 57 92 100 90 100 99 67 100 66 47 100 97 61 100 90 99 100 88 30 100
67 84 31 55 17 100 57 87 100 100 52 100 61 98 93 58 100 32 75 100 94 41
95 100 100 64 63 96 100 81 63 54 100 79 100 100 91 96 92 90
49 100 100 100 100 96 60 58 100 94 80 99 99 55 100 100 100 100 62
100 92 71 100 100 59 100 98 100 99 100 100 85 100 77 100
100 100 86 98 64 71 63 73 100 100 100 89 97
84 100 100 97 62 100 97 99 100 67 100 57 75 100 93 42 93 100 43 63 65
54 90 65 99 91 100 85 65 100 47 100 90 57 100 80 94 41 41 63 70 98 90 96 82 60 49 75 84 95 99 100
100 100 90 100 84 76 100 95 90 100 99 56 100 78 55 100 58 99 85 85 99 84 100 93 89 85 98 44
100 100 98 96 72 51 98 100 30 77 100 65 68 100 96 90 100 98 64 97 100 100 100 100
86 100 100 71 97 64 96 70 99 100
78 86 97 100 67 96 95 47 100 77
70 99 98 79 85 71 97 72 84 69
97 87 79 95 22 22 19 30 19 100 100 96 100 100 99 100

**Supplementary Figure 5.** Maximum-likelihood phylogeny of Kas homologues in Actinobacteria. The tree illustrates the evolutionary relationships of β-ketoacyl-ACP synthases, including the KasA and KasB paralogues characterized in M. tuberculosis. The phylogeny reveals lineage-specific duplications within Mycobacteriales, including independent expansions in Mycobacteriaceae, Nocardiaceae, and Speluncibacteraceae. This tree corresponds to the complete phylogeny underlying Figure 5a.

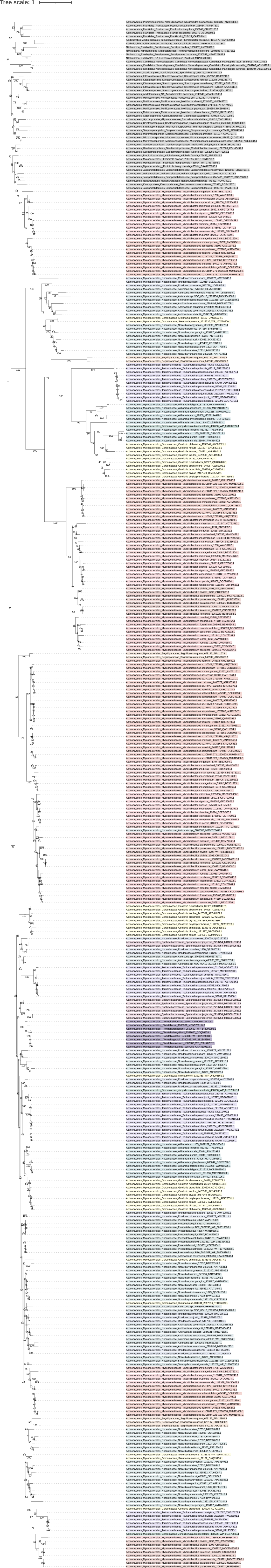


Tree scale: 1
Actinomycetes_Propionibacteriales_Nocardioidaceae_Nocardioides dokdonensis_1300347_ANH39356.1
Actinomycetes_Frankiales_Frankiaceae_Pseudofrankia inefficax_298654_ADP84780.1
Actinomycetes_Frankiales_Frankiaceae_Parafrankia irregularis_795642_CUU60183.1
Actinomycetes_Frankiales_Frankiaceae_Frankia casuarinae_106370_ABD09694.1
Actinomycetes_Frankiales_Frankiaceae_Frankia alni_326424_CAJ59344.1
Acidimicrobiia_Acidimicrobiales_Ilumatobacteraceae_Ilumatobacter coccineus_1313172_BAN03984.1
Acidimicrobiia_Acidimicrobiales_Iamiaceae_Actinomarinicola tropica_2789776_QGG93734.1
Nitriliruptoria_Euzebyales_Euzebyaceae_Euzebya pacifica_1608957_AXV06320.1
Nitriliruptoria_Nitriliruptorales_Nitriliruptoraceae_Profundirhabdus halotolerans_2604685_MTV25766.1
Nitriliruptoria_Euzebyales_Euzebyaceae_Euzebyaceae bacterium_2740542_MBA2729632.1
Nitriliruptoria_Euzebyales_NA_Euzebyales bacterium_2740540_MBA3620838.1
Actinomycetes_Candidatus Nanopelagicales_Candidatus Nanopelagicaceae_Candidatus Planktophila lacus_1884913_ASY10751.1
Actinomycetes_Candidatus Nanopelagicales_Candidatus Nanopelagicaceae_Candidatus Planktophila versatilis_1884905_ASY18705.1
Actinomycetes_Candidatus Nanopelagicales_Candidatus Nanopelagicaceae_Candidatus Planktophila sulfonica_1884904_ASY16096.1
Actinomycetes_Sporichthyales_Sporichthyaceae_Sporichthya sp._65475_MBA3744416.1
Actinomycetes_Kitasatosporales_Streptomycetaceae_Kitasatospora setae_452652_BAJ31210.1
Actinomycetes_Kitasatosporales_Streptomycetaceae_Streptomyces noursei_316284_ANZ18677.1
Actinomycetes_Kitasatosporales_Streptomycetaceae_Streptomyces microflavus_1303692_AGK81373.1
Actinomycetes_Kitasatosporales_Streptomycetaceae_Streptomyces ambofaciens_278992_AKZ59414.1
Actinomycetes_Kitasatosporales_Streptomycetaceae_Streptomyces fradiae_1319510_QEV14970.1
Actinomycetes_Acidothermales_NA_Acidothermales bacterium_2740546_MBA3619508.1
Actinomycetes_Motilibacterales_Vallicoccaceae_Vallicoccus soli_2339232_RJK96346.1
Actinomycetes_Motilibacterales_Motilibacteraceae_Motilibacter deserti_2714956_NHC14537.1
Actinomycetes_Motilibacterales_Motilibacteraceae_Motilibacter aurantiacus_2714955_NHC47486.1
Actinomycetes_Motilibacterales_Motilibacteraceae_Motilibacter peucedani_598650_RKS80109.1
Actinomycetes_Motilibacterales_Motilibacteraceae_Motilibacter rhizosphaerae_598652_RZS91457.1
Actinomycetes_Catenulisporales_Catenulisporaceae_Catenulispora acidiphila_479433_ACU71092.1
Actinomycetes_Glycomycetales_Glycomycetaceae_Stackebrandtia albiflava_406432_TWJ15703.1
Actinomycetes_Cryptosporangiales_Cryptosporangiaceae_Cryptosporangium phraense_2593070_TQS45460.1
Actinomycetes_Streptosporangiales_Thermomonosporaceae_Thermomonospora curvata_471852_ACY99113.1
Actinomycetes_Streptosporangiales_Streptosporangiaceae_Streptosporangium roseum_479432_ACZ84891.1
Actinomycetes_Micromonosporales_Micromonosporaceae_Salinispora arenicola_391037_ABV97697.1
Actinomycetes_Micromonosporales_Micromonosporaceae_Micromonospora carbonacea_47853_QLD26333.1
Actinomycetes_Micromonosporales_Micromonosporaceae_Micromonospora aurantiaca (nom. illeg.)_644283_ADL45844.1
Actinomycetes_Geodermatophilales_Geodermatophilaceae_Trujillonella endophytica_673521_SEO99708.1
Actinomycetes_Geodermatophilales_Geodermatophilaceae_Modestobacter caceresii_1522368_KGH46454.1
Actinomycetes_Geodermatophilales_Geodermatophilaceae_Klenkia soli_1052260_SDN75255.1
Actinomycetes_Propionibacteriales_Kribbellaceae_Kribbella flavida_479435_ADB36018.1
Actinomycetes_Mycobacteriales__Fodinicola acaciae_2681555_WP_163513778.1
Actinomycetes_Mycobacteriales__Fodinicola feengrottensis_435914_WP_279579893.1
Actinomycetes_Mycobacteriales__Fodinicola feengrottensis_435914_GAA1678888.1
Actinomycetes_Jatrophihabitantales_Jatrophihabitantaceae_Jatrophihabitans endophyticus_1206085_SHG74654.1
Actinomycetes_Nakamurellales_Nakamurellaceae_Nakamurella panacisegetis_1090615_SDO78018.1
Actinomycetes_Jatrophihabitantales_Jatrophihabitantaceae_Jatrophihabitans sp. GAS493_1907575_SOD70802.1
Actinomycetes_Nakamurellales_Nakamurellaceae_Nakamurella multipartita_479431_ACV77401.1
Actinomycetes_Kineosporiales_Kineosporiaceae_Pseudokineococcus lusitanus_763993_ROP42977.1
Actinomycetes_Jatrophihabitantales_Jatrophihabitantaceae_Jatrophihabitans sp._1932789_TAM83738.1
Actinomycetes_Mycobacteriales_Mycobacteriaceae_Mycolicibacterium gadium_1794_BBZ17619.1
Actinomycetes_Mycobacteriales_Mycobacteriaceae_Mycolicibacterium fortuitum_1766_WAY19239.1
Actinomycetes_Mycobacteriales_Mycobacteriaceae_Mycolicibacterium vanbaalenii_350058_ABM16690.1
Actinomycetes_Mycobacteriales_Mycobacteriaceae_Mycolicibacterium phocaicum_319706_BBZ55442.1
Actinomycetes_Mycobacteriales_Mycobacteriaceae_Mycolicibacter acidiphilus_2835306_MBS9534591.1
Actinomycetes_Mycobacteriales_Mycobacteriaceae_Mycolicibacter senuensis_386913_GFG70677.1
Actinomycetes_Mycobacteriales_Mycobacteriaceae_Mycolicibacter algericus_1288388_GFG83686.1
Actinomycetes_Mycobacteriales_Mycobacteriaceae_Mycolicibacter sinensis_875328_AEF34873.1
Actinomycetes_Mycobacteriales_Mycobacteriaceae_Mycolicibacter longobardus_1108812_ORW13439.1
Actinomycetes_Mycobacteriales_Mycobacteriaceae_Mycolicibacter hiberniae_29314_BBZ21946.1
Actinomycetes_Mycobacteriales_Mycobacteriaceae_Mycolicibacter virginiensis_1795032_ULP48470.1
Actinomycetes_Mycobacteriales_Mycobacteriaceae_Mycolicibacter minnesotensis_1118379_BBY34438.1
Actinomycetes_Mycobacteriales_Mycobacteriaceae_Mycolicibacter arupensis_342002_OQZ94909.1
Actinomycetes_Mycobacteriales_Mycobacteriaceae_Mycolicibacterium mageritense_53462_BBX31539.1
Actinomycetes_Mycobacteriales_Mycobacteriaceae_Mycobacteroides immunogenum_83262_AMT73741.1
Actinomycetes_Mycobacteriales_Mycobacteriaceae_Mycobacteroides abscessus_36809_QAB12976.1
Actinomycetes_Mycobacteriales_Mycobacteriaceae_Mycobacteroides saopaulense_1578165_ALR14030.1
Actinomycetes_Mycobacteriales_Mycobacteriaceae_Mycobacteroides franklinii_948102_OHU26893.1
Actinomycetes_Mycobacteriales_Mycobacteriaceae_Mycobacteroides sp. HXVII_1720576_KRQ54897.1
Actinomycetes_Mycobacteriales_Mycobacteriaceae_Mycobacteroides sp. H072_1720568_KRQ25255.1
Actinomycetes_Mycobacteriales_Mycobacteriaceae_Mycobacteroides chelonae_1460372_ANA98173.1
Actinomycetes_Mycobacteriales_Mycobacteriaceae_Mycobacteroides salmoniphilum_404941_QCH23609.1
Actinomycetes_Mycobacteriales_Mycobacteriaceae_Mycobacteroides sp. CBMA 271_2606608_MUM22699.1
Actinomycetes_Mycobacteriales_Mycobacteriaceae_Mycobacteroides sp. CBMA 326_1904945_MUM18737.1
Actinomycetes_Mycobacteriales_Nocardiaceae_Rhodococcoides fascians_1051973_AMY54348.1
Actinomycetes_Mycobacteriales_Nocardiaceae_Rhodococcus jostii_132919_SEE40146.1
Actinomycetes_Mycobacteriales_Nocardiaceae_Rhodococcus opacus_543736_UDG99453.1
Actinomycetes_Mycobacteriales_Nocardiaceae_Aldersonia sp._2768362_HEY5853768.1
Actinomycetes_Mycobacteriales_Nocardiaceae_Aldersonia kunmingensis_408066_WP_068280794.1
Actinomycetes_Mycobacteriales_Nocardiaceae_Aldersonia sp. NBC_00410_2975954_MCX5043866.1
Actinomycetes_Mycobacteriales_Nocardiaceae_Smaragdicoccus niigatensis_1123258_WP_018158884.1
Actinomycetes_Mycobacteriales_Nocardiaceae_Antrihabitans auranticaus_2799498_MBJ8343759.1
Actinomycetes_Mycobacteriales_Nocardiaceae_Antrihabitans stalagmiti_2799499_MBJ8342706.1
Actinomycetes_Mycobacteriales_Nocardiaceae_Antrihabitans cavernicola_2495913_KAA0024341.1
Actinomycetes_Mycobacteriales_Nocardiaceae_Antrihabitans stalactiti_2584121_NMN96789.1
Actinomycetes_Mycobacteriales_Gordoniaceae_Skermania pinensis_39122_QXQ15924.1
Actinomycetes_Mycobacteriales_Gordoniaceae_Skermania pinensis_1223536_WP_157079800.1
Actinomycetes_Mycobacteriales_Nocardiaceae_Nocardia mangyaensis_2213200_APE36776.1
Actinomycetes_Mycobacteriales_Nocardiaceae_Nocardia farcinica_247156_BAD59664.1
Actinomycetes_Mycobacteriales_Nocardiaceae_Nocardia cyriacigeorgica_135487_AVH22322.1
Actinomycetes_Mycobacteriales_Nocardiaceae_Nocardia brasiliensis_37326_ASF11784.1
Actinomycetes_Mycobacteriales_Nocardiaceae_Nocardia wallacei_480035_BCK53360.1
Actinomycetes_Mycobacteriales_Nocardiaceae_Nocardia terpenica_455432_ATL70425.1
Actinomycetes_Mycobacteriales_Nocardiaceae_Nocardia otitidiscaviarum_1823_QDP77784.1
Actinomycetes_Mycobacteriales_Nocardiaceae_Nocardia seriolae_37332_BAW09723.1
Actinomycetes_Mycobacteriales_Nocardiaceae_Nocardia yunnanensis_2382165_AYF72786.1
Actinomycetes_Mycobacteriales_Segniliparaceae_Segniliparus rugosus_679197_EFV12256.1
Actinomycetes_Mycobacteriales_Segniliparaceae_Segniliparus rotundus_640132_ADG99027.1
Actinomycetes_Mycobacteriales_Tsukamurellaceae_Tsukamurella spumae_44753_NKY20038.1
Actinomycetes_Mycobacteriales_Tsukamurellaceae_Tsukamurella pulmonis_47312_SUP23240.1
Actinomycetes_Mycobacteriales_Tsukamurellaceae_Tsukamurella pseudospumae_239498_KXP03875.1
Actinomycetes_Mycobacteriales_Tsukamurellaceae_Tsukamurella sputi_2591848_TWS23602.1
Actinomycetes_Mycobacteriales_Tsukamurellaceae_Tsukamurella ocularis_1970234_MCS3780789.1
Actinomycetes_Mycobacteriales_Tsukamurellaceae_Tsukamurella tyrosinosolvens_57704_AUN39596.1
Actinomycetes_Mycobacteriales_Tsukamurellaceae_Tsukamurella tyrosinosolvens_57704_KZL97045.1
Actinomycetes_Mycobacteriales_Tsukamurellaceae_Tsukamurella asaccharolytica_2592067_TWS19004.1
Actinomycetes_Mycobacteriales_Tsukamurellaceae_Tsukamurella conjunctivitidis_2592068_TWS29047.1
Actinomycetes_Mycobacteriales_Tsukamurellaceae_Tsukamurella strandjordii_147577_MDP0400419.1
Actinomycetes_Mycobacteriales_Tsukamurellaceae_Tsukamurella paurometabola_521096_ADG79716.1
Actinomycetes_Mycobacteriales_Nocardiaceae_Williamsia deligens_321325_MCP2192408.1
Actinomycetes_Mycobacteriales_Nocardiaceae_Williamsia serinedens_391736_MCP2160437.1
Actinomycetes_Mycobacteriales_Nocardiaceae_Williamsia herbipolensis_1603258_WUM20092.1
Actinomycetes_Mycobacteriales_Nocardiaceae_Williamsia maris_72806_MCP2174428.1
Actinomycetes_Mycobacteriales_Nocardiaceae_Williamsia phyllosphaerae_885042_GGF32473.1
Actinomycetes_Mycobacteriales_Nocardiaceae_Williamsia sterculiae_1344003_SIR78813.1
Actinomycetes_Mycobacteriales_Gordoniaceae_Jongsikchunia kroppenstedtii_468556_WP_051092727.1
Actinomycetes_Mycobacteriales_Nocardiaceae_Williamsia limnetica_882452_PYE14564.1
Actinomycetes_Mycobacteriales_Nocardiaceae_Williamsia sp. 1135_1889262_ORM37713.1
Actinomycetes_Mycobacteriales_Nocardiaceae_Williamsia muralis_85044_RKR96255.1
Actinomycetes_Mycobacteriales_Nocardiaceae_Williamsia muralis_85044_PVY31450.1
Actinomycetes_Mycobacteriales_Gordoniaceae_Gordonia phthalatica_1136941_ALG86621.1
Actinomycetes_Mycobacteriales_Gordoniaceae_Gordonia hirsuta_1121927_GAC58216.1
Actinomycetes_Mycobacteriales_Gordoniaceae_Gordonia iterans_1004901_AVL99924.1
Actinomycetes_Mycobacteriales_Gordoniaceae_Gordonia insulae_2420509_AZG44982.1
Actinomycetes_Mycobacteriales_Gordoniaceae_Gordonia terrae_2055_VTS43603.1
Actinomycetes_Mycobacteriales_Gordoniaceae_Gordonia rubripertincta_36822_QMU20440.1
Actinomycetes_Mycobacteriales_Gordoniaceae_Gordonia alkanivorans_84096_AZZ82995.1
Actinomycetes_Mycobacteriales_Gordoniaceae_Gordonia bronchialis_526226_ACY20934.1
Actinomycetes_Mycobacteriales_Gordoniaceae_Gordonia oryzae_2487349_RPA65272.1
Actinomycetes_Mycobacteriales_Gordoniaceae_Gordonia polyisoprenivorans_1112204_AFA72598.1
Actinomycetes_Mycobacteriales_Mycobacteriaceae_Mycobacteroides franklinii_948102_OHU30880.1
Actinomycetes_Mycobacteriales_Mycobacteriaceae_Mycobacteroides sp. CBMA 326_1904945_MUM17506.1
Actinomycetes_Mycobacteriales_Mycobacteriaceae_Mycobacteroides sp. CBMA 271_2606608_MUM21983.1
Actinomycetes_Mycobacteriales_Mycobacteriaceae_Mycobacteroides sp. CBMA 326_1904945_MUM15711.1
Actinomycetes_Mycobacteriales_Mycobacteriaceae_Mycobacteroides abscessus_36809_QAB12098.1
Actinomycetes_Mycobacteriales_Mycobacteriaceae_Mycobacteroides saopaulense_1578165_ALR11004.1
Actinomycetes_Mycobacteriales_Mycobacteriaceae_Mycobacteroides immunogenum_83262_AMT70066.1
Actinomycetes_Mycobacteriales_Mycobacteriaceae_Mycobacteroides salmoniphilum_404941_QCH22853.1
Actinomycetes_Mycobacteriales_Mycobacteriaceae_Mycobacteroides chelonae_1460372_ANA97386.1
Actinomycetes_Mycobacteriales_Mycobacteriaceae_Mycobacteroides sp. H072_1720568_KRQ23758.1
Actinomycetes_Mycobacteriales_Mycobacteriaceae_Mycobacteroides sp. HXVII_1720576_KRQ57433.1
Actinomycetes_Mycobacteriales_Mycobacteriaceae_Mycolicibacterium confluentis_28047_BBZ32159.1
Actinomycetes_Mycobacteriales_Mycobacteriaceae_Mycolicibacterium hassiacum_1122247_VCT91512.1
Actinomycetes_Mycobacteriales_Mycobacteriaceae_Mycolicibacterium gadium_1794_BBZ18637.1
Actinomycetes_Mycobacteriales_Mycobacteriaceae_Mycolicibacterium duvalii_39688_BBX15193.1
Actinomycetes_Mycobacteriales_Mycobacteriaceae_Mycolicibacterium vanbaalenii_350058_ABM15428.1
Actinomycetes_Mycobacteriales_Mycobacteriaceae_Mycolicibacterium sarraceniae_1534348_BBY59543.1
Actinomycetes_Mycobacteriales_Mycobacteriaceae_Mycolicibacterium phocaicum_319706_BBZ55612.1
Actinomycetes_Mycobacteriales_Mycobacteriaceae_Mycolicibacterium fortuitum_1766_WAY18187.1
Actinomycetes_Mycobacteriales_Mycobacteriaceae_Mycolicibacterium smegmatis_1772_QKU04116.1
Actinomycetes_Mycobacteriales_Mycobacteriaceae_Mycolicibacterium mageritense_53462_BBX31304.1
Actinomycetes_Mycobacteriales_Mycobacteriaceae_Mycolicibacter acidiphilus_2835306_MBS9534676.1
Actinomycetes_Mycobacteriales_Mycobacteriaceae_Mycolicibacter hiberniae_29314_BBZ22181.1
Actinomycetes_Mycobacteriales_Mycobacteriaceae_Mycolicibacter senuensis_386913_GFG70508.1
Actinomycetes_Mycobacteriales_Mycobacteriaceae_Mycolicibacter sinensis_875328_AEF35040.1
Actinomycetes_Mycobacteriales_Mycobacteriaceae_Mycolicibacter algericus_1288388_GFG83855.1
Actinomycetes_Mycobacteriales_Mycobacteriaceae_Mycolicibacter longobardus_1108812_ORW12215.1
Actinomycetes_Mycobacteriales_Mycobacteriaceae_Mycolicibacter virginiensis_1795032_ULP48650.1
Actinomycetes_Mycobacteriales_Mycobacteriaceae_Mycolicibacter arupensis_342002_OQZ98164.1
Actinomycetes_Mycobacteriales_Mycobacteriaceae_Mycolicibacter minnesotensis_1118379_BBY34625.1
Actinomycetes_Mycobacteriales_Mycobacteriaceae_Mycolicibacillus trivialis_1798_WP_085109646.1
Actinomycetes_Mycobacteriales_Mycobacteriaceae_Mycolicibacillus trivialis_1798_ORX05805.1
Actinomycetes_Mycobacteriales_Mycobacteriaceae_Mycolicibacillus parakoreensis_1069221_MCV7315112.1
Actinomycetes_Mycobacteriales_Mycobacteriaceae_Mycolicibacillus parakoreensis_1069221_ULN53539.1
Actinomycetes_Mycobacteriales_Mycobacteriaceae_Mycolicibacillus parakoreensis_1069221_HLR98822.1
Actinomycetes_Mycobacteriales_Mycobacteriaceae_Mycolicibacillus koreensis_1069220_MCV7249671.1
Actinomycetes_Mycobacteriales_Mycobacteriaceae_Mycolicibacillus koreensis_1069220_OSC27259.1
Actinomycetes_Mycobacteriales_Mycobacteriaceae_Mycolicibacillus koreensis_1069220_BBY56783.1
Actinomycetes_Mycobacteriales_Mycobacteriaceae_Mycobacterium branderi_43348_BBZ12530.1
Actinomycetes_Mycobacteriales_Mycobacteriaceae_Mycobacterium conspicuum_44010_BBZ41164.1
Actinomycetes_Mycobacteriales_Mycobacteriaceae_Mycobacterium florentinum_292462_BBX80948.1
Actinomycetes_Mycobacteriales_Mycobacteriaceae_Mycobacterium paraintracellulare_1138383_BCO82926.1
Actinomycetes_Mycobacteriales_Mycobacteriaceae_Mycobacterium seoulense_386911_BBY02212.1
Actinomycetes_Mycobacteriales_Mycobacteriaceae_Mycobacterium marinum_1131442_CDM78331.1
Actinomycetes_Mycobacteriales_Mycobacteriaceae_Mycobacterium leprae_1769_AWV48360.1
Actinomycetes_Mycobacteriales_Mycobacteriaceae_Mycobacterium kubicae_120959_QNI08268.1
Actinomycetes_Mycobacteriales_Mycobacteriaceae_Mycobacterium tuberculosis_83332_CCP43847.1
Actinomycetes_Mycobacteriales_Mycobacteriaceae_Mycobacterium basiliense_2094119_VDM90234.1
Actinomycetes_Mycobacteriales_Segniliparaceae_Segniliparus rugosus_679197_EFV11678.1
Actinomycetes_Mycobacteriales_Segniliparaceae_Segniliparus rotundus_640132_ADG96603.1
Actinomycetes_Mycobacteriales_Mycobacteriaceae_Mycobacteroides franklinii_948102_OHU21660.1
Actinomycetes_Mycobacteriales_Mycobacteriaceae_Mycobacteroides sp. HXVII_1720576_KRQ57149.1
Actinomycetes_Mycobacteriales_Mycobacteriaceae_Mycobacteroides saopaulense_1578165_ALR13361.1
Actinomycetes_Mycobacteriales_Mycobacteriaceae_Mycobacteroides immunogenum_83262_AMT71161.1
Actinomycetes_Mycobacteriales_Mycobacteriaceae_Mycobacteroides abscessus_36809_QAB13344.1
Actinomycetes_Mycobacteriales_Mycobacteriaceae_Mycobacteroides sp. HXVII_1720576_KRQ61071.1
Actinomycetes_Mycobacteriales_Mycobacteriaceae_Mycobacteroides chelonae_1460372_ANA98534.1
Actinomycetes_Mycobacteriales_Mycobacteriaceae_Mycobacteroides sp. H072_1720568_KRQ23376.1
Actinomycetes_Mycobacteriales_Mycobacteriaceae_Mycobacteroides franklinii_948102_OHU19212.1
Actinomycetes_Mycobacteriales_Mycobacteriaceae_Mycobacteroides salmoniphilum_404941_QCH23990.1
Actinomycetes_Mycobacteriales_Mycobacteriaceae_Mycobacteroides salmoniphilum_404941_QCH24872.1
Actinomycetes_Mycobacteriales_Mycobacteriaceae_Mycobacteroides chelonae_1460372_ANA99300.1
Actinomycetes_Mycobacteriales_Mycobacteriaceae_Mycobacteroides sp. HXVII_1720576_KRQ61599.1
Actinomycetes_Mycobacteriales_Mycobacteriaceae_Mycobacteroides sp. H072_1720568_KRQ30349.1
Actinomycetes_Mycobacteriales_Mycobacteriaceae_Mycobacteroides saopaulense_1578165_ALR12547.1
Actinomycetes_Mycobacteriales_Mycobacteriaceae_Mycobacteroides immunogenum_83262_AMT71838.1
Actinomycetes_Mycobacteriales_Mycobacteriaceae_Mycobacteroides abscessus_36809_QAB09398.1
Actinomycetes_Mycobacteriales_Mycobacteriaceae_Mycobacteroides franklinii_948102_OHU22492.1
Actinomycetes_Mycobacteriales_Mycobacteriaceae_Mycobacteroides immunogenum_83262_AMT69691.1
Actinomycetes_Mycobacteriales_Mycobacteriaceae_Mycobacteroides abscessus_36809_QAB11634.1
Actinomycetes_Mycobacteriales_Mycobacteriaceae_Mycobacteroides saopaulense_1578165_ALR10657.1
Actinomycetes_Mycobacteriales_Mycobacteriaceae_Mycobacteroides sp. HXVII_1720576_KRQ62457.1
Actinomycetes_Mycobacteriales_Mycobacteriaceae_Mycobacteroides chelonae_1460372_ANA96948.1
Actinomycetes_Mycobacteriales_Mycobacteriaceae_Mycobacteroides sp. H072_1720568_KRQ30643.1
Actinomycetes_Mycobacteriales_Mycobacteriaceae_Mycobacteroides franklinii_948102_OHU31244.1
Actinomycetes_Mycobacteriales_Mycobacteriaceae_Mycobacteroides salmoniphilum_404941_QCH22435.1
Actinomycetes_Mycobacteriales_Mycobacteriaceae_Mycobacteroides sp. CBMA 271_2606608_MUM24447.1
Actinomycetes_Mycobacteriales_Mycobacteriaceae_Mycobacteroides sp. CBMA 326_1904945_MUM15836.1
Actinomycetes_Mycobacteriales_Mycobacteriaceae_Mycolicibacterium gadium_1794_BBZ19204.1
Actinomycetes_Mycobacteriales_Mycobacteriaceae_Mycolicibacterium vanbaalenii_350058_ABM15856.1
Actinomycetes_Mycobacteriales_Mycobacteriaceae_Mycolicibacterium duvalii_39688_BBX20243.1
Actinomycetes_Mycobacteriales_Mycobacteriaceae_Mycolicibacterium sarraceniae_1534348_BBY57802.1
Actinomycetes_Mycobacteriales_Mycobacteriaceae_Mycolicibacterium confluentis_28047_BBZ31723.1
Actinomycetes_Mycobacteriales_Mycobacteriaceae_Mycolicibacterium phocaicum_319706_BBZ56066.1
Actinomycetes_Mycobacteriales_Mycobacteriaceae_Mycolicibacterium mageritense_53462_BBX31975.1
Actinomycetes_Mycobacteriales_Mycobacteriaceae_Mycolicibacterium smegmatis_1772_QKU04565.1
Actinomycetes_Mycobacteriales_Mycobacteriaceae_Mycolicibacterium fortuitum_1766_WAY20547.1
Actinomycetes_Mycobacteriales_Mycobacteriaceae_Mycolicibacter acidiphilus_2835306_MBS9532408.1
Actinomycetes_Mycobacteriales_Mycobacteriaceae_Mycolicibacter senuensis_386913_GFG72397.1
Actinomycetes_Mycobacteriales_Mycobacteriaceae_Mycolicibacter algericus_1288388_GFG86628.1
Actinomycetes_Mycobacteriales_Mycobacteriaceae_Mycolicibacter sinensis_875328_AEF37526.1
Actinomycetes_Mycobacteriales_Mycobacteriaceae_Mycolicibacter longobardus_1108812_ORW11292.1
Actinomycetes_Mycobacteriales_Mycobacteriaceae_Mycolicibacter hiberniae_29314_BBZ24505.1
Actinomycetes_Mycobacteriales_Mycobacteriaceae_Mycolicibacter virginiensis_1795032_ULP47006.1
Actinomycetes_Mycobacteriales_Mycobacteriaceae_Mycolicibacter minnesotensis_1118379_BBY32997.1
Actinomycetes_Mycobacteriales_Mycobacteriaceae_Mycolicibacter arupensis_342002_ORA00265.1
Actinomycetes_Mycobacteriales_Mycobacteriaceae_Mycolicibacterium hassiacum_1122247_VCT91859.1
Actinomycetes_Mycobacteriales_Nocardiaceae_Aldersonia sp._2768362_MBD0322489.1
Actinomycetes_Mycobacteriales_Mycobacteriaceae_Mycobacterium basiliense_2094119_VDM89706.1
Actinomycetes_Mycobacteriales_Mycobacteriaceae_Mycobacterium seoulense_386911_BBY01692.1
Actinomycetes_Mycobacteriales_Mycobacteriaceae_Mycobacterium marinum_1131442_CDM77748.1
Actinomycetes_Mycobacteriales_Mycobacteriaceae_Mycolicibacillus parakoreensis_1069221_ULN53323.1
Actinomycetes_Mycobacteriales_Mycobacteriaceae_Mycolicibacillus parakoreensis_1069221_MCV7314322.1
Actinomycetes_Mycobacteriales_Mycobacteriaceae_Mycolicibacillus trivialis_1798_WP_085110396.1
Actinomycetes_Mycobacteriales_Mycobacteriaceae_Mycolicibacillus trivialis_1798_ORX03204.1
Actinomycetes_Mycobacteriales_Mycobacteriaceae_Mycolicibacillus koreensis_1069220_MCV7247316.1
Actinomycetes_Mycobacteriales_Mycobacteriaceae_Mycolicibacillus koreensis_1069220_OSC34394.1
Actinomycetes_Mycobacteriales_Mycobacteriaceae_Mycolicibacillus koreensis_1069220_BBY56507.1
Actinomycetes_Mycobacteriales_Mycobacteriaceae_Mycobacterium leprae_1769_AWV48515.1
Actinomycetes_Mycobacteriales_Mycobacteriaceae_Mycobacterium kubicae_120959_QNI08643.1
Actinomycetes_Mycobacteriales_Mycobacteriaceae_Mycobacterium basiliense_2094119_VDM90640.1
Actinomycetes_Mycobacteriales_Mycobacteriaceae_Mycobacterium tuberculosis_83332_CCP43572.1
Actinomycetes_Mycobacteriales_Mycobacteriaceae_Mycobacterium marinum_1131442_CDM78801.1
Actinomycetes_Mycobacteriales_Mycobacteriaceae_Mycobacterium branderi_43348_BBZ12034.1
Actinomycetes_Mycobacteriales_Mycobacteriaceae_Mycobacterium paraintracellulare_1138383_BCO82503.1
Actinomycetes_Mycobacteriales_Mycobacteriaceae_Mycobacterium florentinum_292462_BBX80479.1
Actinomycetes_Mycobacteriales_Mycobacteriaceae_Mycobacterium conspicuum_44010_BBZ41641.1
Actinomycetes_Mycobacteriales_Mycobacteriaceae_Mycobacterium seoulense_386911_BBY02776.1
Actinomycetes_Mycobacteriales_Gordoniaceae_Gordonia rubripertincta_36822_QMU19467.1
Actinomycetes_Mycobacteriales_Gordoniaceae_Gordonia alkanivorans_84096_AZZ83744.1
Actinomycetes_Mycobacteriales_Gordoniaceae_Gordonia insulae_2420509_AZG44079.1
Actinomycetes_Mycobacteriales_Gordoniaceae_Gordonia bronchialis_526226_ACY21390.1
Actinomycetes_Mycobacteriales_Gordoniaceae_Gordonia oryzae_2487349_RPA63380.1
Actinomycetes_Mycobacteriales_Gordoniaceae_Gordonia polyisoprenivorans_1112204_AFA73078.1
Actinomycetes_Mycobacteriales_Gordoniaceae_Gordonia phthalatica_1136941_ALG84556.1
Actinomycetes_Mycobacteriales_Gordoniaceae_Gordonia hirsuta_1121927_GAC58669.1
Actinomycetes_Mycobacteriales_Gordoniaceae_Gordonia iterans_1004901_AVM00425.1
Actinomycetes_Mycobacteriales_Nocardiaceae_Rhodococcus triatomae_300028_QNG17756.1
Actinomycetes_Mycobacteriales_Speluncibacteraceae_Speluncibacter jeojiensis_2710754_MDG3016745.1
Actinomycetes_Mycobacteriales_Speluncibacteraceae_Speluncibacter jeojiensis_2710754_MDG3009545.1
Actinomycetes_Mycobacteriales_Nocardiaceae_Rhodococcus ruber_1830_QRE80075.1
Actinomycetes_Mycobacteriales_Nocardiaceae_Rhodococcus aetherivorans_191292_UYF93157.1
Actinomycetes_Mycobacteriales_Nocardiaceae_Aldersonia sp._2768362_HEY5857417.1
Actinomycetes_Mycobacteriales_Nocardiaceae_Aldersonia kunmingensis_408066_WP_068272553.1
Actinomycetes_Mycobacteriales_Nocardiaceae_Aldersonia sp. NBC_00410_2975954_MCX5042255.1
Actinomycetes_Mycobacteriales_Tsukamurellaceae_Tsukamurella paurometabola_521096_ADG80713.1
Actinomycetes_Mycobacteriales_Tsukamurellaceae_Tsukamurella strandjordii_147577_MDP0399700.1
Actinomycetes_Mycobacteriales_Tsukamurellaceae_Tsukamurella sputi_2591848_TWS23936.1
Actinomycetes_Mycobacteriales_Tsukamurellaceae_Tsukamurella conjunctivitidis_2592068_TWS27592.1
Actinomycetes_Mycobacteriales_Tsukamurellaceae_Tsukamurella pseudospumae_239498_KXP14034.1
Actinomycetes_Mycobacteriales_Tsukamurellaceae_Tsukamurella spumae_44753_NKY17668.1
Actinomycetes_Mycobacteriales_Tsukamurellaceae_Tsukamurella ocularis_1970234_MCS3779194.1
Actinomycetes_Mycobacteriales_Tsukamurellaceae_Tsukamurella tyrosinosolvens_57704_AUN42623.1
Actinomycetes_Mycobacteriales_Tsukamurellaceae_Tsukamurella tyrosinosolvens_57704_KZL95036.1
Actinomycetes_Mycobacteriales_Speluncibacteraceae_Speluncibacter jeojiensis_2710754_MDG3015029.1
Actinomycetes_Mycobacteriales_Speluncibacteraceae_Speluncibacter jeojiensis_2710754_MDG3011615.1
Actinomycetes_Mycobacteriales_Speluncibacteraceae_Speluncibacter jeojiensis_2710754_MDG3013859.1
Actinomycetes_Mycobacteriales_Speluncibacteraceae_Speluncibacter jeojiensis_2710754_MDG3010885.1
Actinomycetes_Mycobacteriales_Speluncibacteraceae_Speluncibacter jeojiensis_2710754_MDG3013794.1
Actinomycetes_Mycobacteriales_Speluncibacteraceae_Speluncibacter jeojiensis_2710754_MDG3010822.1
Actinomycetes_Mycobacteriales__Tomitella biformata_630403_WP_024794206.1
Actinomycetes_Mycobacteriales__Tomitella sp._1968901_MDN5758114.1
Actinomycetes_Mycobacteriales__Tomitella fengzijianii_2597660_WP_143906993.1
Actinomycetes_Mycobacteriales__Tomitella fengzijianii_2597660_QDQ96874.1
Actinomycetes_Mycobacteriales__Tomitella gaofuii_2760083_WP_182359388.1
Actinomycetes_Mycobacteriales__Tomitella gaofuii_2760083_WP_182345966.1
Actinomycetes_Mycobacteriales__Tomitella cavernea_1387982_WP_200170787.1
Actinomycetes_Mycobacteriales__Tomitella cavernea_1387982_GAA4809332.1
Actinomycetes_Mycobacteriales_Nocardiaceae_Rhodococcoides fascians_1051973_AMY53178.1
Actinomycetes_Mycobacteriales_Nocardiaceae_Rhodococcoides fascians_1051973_AMY51998.1
Actinomycetes_Mycobacteriales_Nocardiaceae_Rhodococcus triatomae_300028_QNG18062.1
Actinomycetes_Mycobacteriales_Nocardiaceae_Nocardia mangyaensis_2213200_APE38215.1
Actinomycetes_Mycobacteriales_Nocardiaceae_Nocardia otitidiscaviarum_1823_QDP83357.1
Actinomycetes_Mycobacteriales_Nocardiaceae_Nocardia cyriacigeorgica_135487_AVH23779.1
Actinomycetes_Mycobacteriales_Nocardiaceae_Nocardia brasiliensis_37326_ASF07627.1
Actinomycetes_Mycobacteriales_Gordoniaceae_Millisia brevis_1219361_WP_066908651.1
Actinomycetes_Mycobacteriales_Nocardiaceae_Rhodococcus pyridinivorans_1435356_AHD22763.1
Actinomycetes_Mycobacteriales_Nocardiaceae_Rhodococcus ruber_1830_QRE79904.1
Actinomycetes_Mycobacteriales_Nocardiaceae_Rhodococcus aetherivorans_191292_UYF93401.1
Actinomycetes_Mycobacteriales_Gordoniaceae_Jongsikchunia kroppenstedtii_468556_WP_018178013.1
Actinomycetes_Mycobacteriales_Tsukamurellaceae_Tsukamurella pseudospumae_239498_KXP05055.1
Actinomycetes_Mycobacteriales_Tsukamurellaceae_Tsukamurella strandjordii_147577_MDP0398181.1
Actinomycetes_Mycobacteriales_Tsukamurellaceae_Tsukamurella paurometabola_521096_ADG80114.1
Actinomycetes_Mycobacteriales_Tsukamurellaceae_Tsukamurella strandjordii_147577_MDP0398182.1
Actinomycetes_Mycobacteriales_Tsukamurellaceae_Tsukamurella paurometabola_521096_ADG80115.1
Actinomycetes_Mycobacteriales_Tsukamurellaceae_Tsukamurella spumae_44753_NKY19409.1
Actinomycetes_Mycobacteriales_Tsukamurellaceae_Tsukamurella pseudospumae_239498_KXP05234.1
Actinomycetes_Mycobacteriales_Tsukamurellaceae_Tsukamurella asaccharolytica_2592067_TWS21051.1
Actinomycetes_Mycobacteriales_Tsukamurellaceae_Tsukamurella ocularis_1970234_MCS3779138.1
Actinomycetes_Mycobacteriales_Tsukamurellaceae_Tsukamurella ocularis_1970234_MCS3778592.1
Actinomycetes_Mycobacteriales_Tsukamurellaceae_Tsukamurella conjunctivitidis_2592068_TWS30743.1
Actinomycetes_Mycobacteriales_Tsukamurellaceae_Tsukamurella sputi_2591848_TWS23302.1
Actinomycetes_Mycobacteriales_Tsukamurellaceae_Tsukamurella tyrosinosolvens_57704_AUN43195.1
Actinomycetes_Mycobacteriales_Tsukamurellaceae_Tsukamurella tyrosinosolvens_57704_KZL99056.1
Actinomycetes_Mycobacteriales_Nocardiaceae_Williamsia sp. 1135_1889262_ORM30542.1
Actinomycetes_Mycobacteriales_Nocardiaceae_Williamsia limnetica_882452_PYE14950.1
Actinomycetes_Mycobacteriales_Nocardiaceae_Williamsia muralis_85044_PVY28397.1
Actinomycetes_Mycobacteriales_Nocardiaceae_Williamsia muralis_85044_RKR96866.1
Actinomycetes_Mycobacteriales_Nocardiaceae_Williamsia maris_72806_MCP2175088.1
Actinomycetes_Mycobacteriales_Nocardiaceae_Williamsia phyllosphaerae_885042_GGF37790.1
Actinomycetes_Mycobacteriales_Nocardiaceae_Williamsia herbipolensis_1603258_WUM19576.1
Actinomycetes_Mycobacteriales_Nocardiaceae_Williamsia deligens_321325_MCP2192890.1
Actinomycetes_Mycobacteriales_Nocardiaceae_Williamsia serinedens_391736_MCP2160973.1
Actinomycetes_Mycobacteriales_Nocardiaceae_Williamsia sterculiae_1344003_SIS17106.1
Actinomycetes_Mycobacteriales_Gordoniaceae_Gordonia alkanivorans_84096_AZZ81079.1
Actinomycetes_Mycobacteriales_Gordoniaceae_Gordonia rubripertincta_36822_QMU21108.1
Actinomycetes_Mycobacteriales_Gordoniaceae_Gordonia bronchialis_526226_ACY23094.1
Actinomycetes_Mycobacteriales_Gordoniaceae_Gordonia insulae_2420509_AZG45695.1
Actinomycetes_Mycobacteriales_Gordoniaceae_Gordonia oryzae_2487349_RPA60093.1
Actinomycetes_Mycobacteriales_Gordoniaceae_Gordonia polyisoprenivorans_1112204_AFA75051.1
Actinomycetes_Mycobacteriales_Gordoniaceae_Gordonia iterans_1004901_AVL99666.1
Actinomycetes_Mycobacteriales_Gordoniaceae_Gordonia hirsuta_1121927_GAC58797.1
Actinomycetes_Mycobacteriales_Gordoniaceae_Gordonia phthalatica_1136941_ALG83765.1
Actinomycetes_Mycobacteriales_Nocardiaceae_Rhodococcoides fascians_1051973_AMY52848.1
Actinomycetes_Mycobacteriales_Nocardiaceae_Rhodococcoides fascians_1051973_AMY52111.1
Actinomycetes_Mycobacteriales_Nocardiaceae_Prescottella equi_43767_AVP67288.1
Actinomycetes_Mycobacteriales_Nocardiaceae_Prescottella equi_525370_EGD24009.1
Actinomycetes_Mycobacteriales_Nocardiaceae_Prescottella sp. D32_3029740_WP_005515338.1
Actinomycetes_Mycobacteriales_Nocardiaceae_Prescottella equi_43767_WJJ10856.1
Actinomycetes_Mycobacteriales_Nocardiaceae_Prescottella equi_43767_BCN42660.1
Actinomycetes_Mycobacteriales_Nocardiaceae_Prescottella agglutinans_1644129_RVW07500.1
Actinomycetes_Mycobacteriales_Nocardiaceae_Prescottella defluvii_1323361_WP_031936426.1
Actinomycetes_Mycobacteriales_Nocardiaceae_Prescottella soli_1543852_XBK09884.1
Actinomycetes_Mycobacteriales_Nocardiaceae_Prescottella subtropica_2545757_WP_137723363.1
Actinomycetes_Mycobacteriales_Nocardiaceae_Prescottella sp. R16_3064529_WP_305093980.1
Actinomycetes_Mycobacteriales_Nocardiaceae_Antrihabitans cavernicola_2495913_KAA0024844.1
Actinomycetes_Mycobacteriales_Gordoniaceae_Gordonia phthalatica_1136941_ALG83777.1
Actinomycetes_Mycobacteriales_Nocardiaceae_Nocardia seriolae_37332_BAW08317.1
Actinomycetes_Mycobacteriales_Nocardiaceae_Nocardia yunnanensis_2382165_AYF79631.1
Actinomycetes_Mycobacteriales_Nocardiaceae_Nocardia mangyaensis_2213200_APE33085.1
Actinomycetes_Mycobacteriales_Nocardiaceae_Nocardia farcinica_247156_BAD55453.1
Actinomycetes_Mycobacteriales_Nocardiaceae_Nocardia brasiliensis_37326_ASF10268.1
Actinomycetes_Mycobacteriales_Nocardiaceae_Nocardia cyriacigeorgica_135487_AVH20969.1
Actinomycetes_Mycobacteriales_Nocardiaceae_Nocardia wallacei_480035_BCK52849.1
Actinomycetes_Mycobacteriales_Nocardiaceae_Nocardia terpenica_455432_ATL71499.1
Actinomycetes_Mycobacteriales_Nocardiaceae_Nocardia otitidiscaviarum_1823_QDP81998.1
Actinomycetes_Mycobacteriales_Nocardiaceae_Nocardia seriolae_37332_BAW10137.1
Actinomycetes_Mycobacteriales_Nocardiaceae_Nocardia yunnanensis_2382165_AYF73354.1
Actinomycetes_Mycobacteriales_Gordoniaceae_Skermania sp. ID1734_2597516_TSD96569.1
Actinomycetes_Mycobacteriales_Nocardiaceae_Aldersonia sp._2768362_HEY5853104.1
Actinomycetes_Mycobacteriales_Nocardiaceae_Aldersonia sp. NBC_00410_2975954_MCX5043460.1
Actinomycetes_Mycobacteriales_Nocardiaceae_Rhodococcus triatomae_300028_QNG17619.1
Actinomycetes_Mycobacteriales_Nocardiaceae_Rhodococcus jostii_132919_SED25205.1
Actinomycetes_Mycobacteriales_Nocardiaceae_Rhodococcus opacus_543736_UDG98481.1
Actinomycetes_Mycobacteriales_Nocardiaceae_Antrihabitans cavernicola_2495913_KAA0021841.1
Actinomycetes_Mycobacteriales_Nocardiaceae_Antrihabitans stalagmiti_2799499_MBJ8340440.1
Actinomycetes_Mycobacteriales_Nocardiaceae_Antrihabitans stalactiti_2584121_NMN97152.1
Actinomycetes_Mycobacteriales_Nocardiaceae_Antrihabitans auranticaus_2799498_MBJ8344519.1
Actinomycetes_Mycobacteriales_Nocardiaceae_Aldersonia kunmingensis_408066_WP_068272734.1
Actinomycetes_Mycobacteriales_Nocardiaceae_Aldersonia sp._2768362_HEY5852657.1
Actinomycetes_Mycobacteriales_Nocardiaceae_Antrihabitans auranticaus_2799498_MBJ8344275.1
Actinomycetes_Mycobacteriales_Nocardiaceae_Rhodococcus qingshengii_334542_BCF85069.1
Actinomycetes_Mycobacteriales_Nocardiaceae_Rhodococcus erythropolis_1289591_ALU69404.1
Actinomycetes_Mycobacteriales_Nocardiaceae_Nocardia brasiliensis_37326_ASF08100.1
Actinomycetes_Mycobacteriales_Nocardiaceae_Smaragdicoccus niigatensis_1123258_WP_018159845.1
Actinomycetes_Mycobacteriales_Nocardiaceae_Smaragdicoccus niigatensis_1123258_WP_018160350.1
Actinomycetes_Mycobacteriales_Mycobacteriaceae_Mycolicibacterium fortuitum_1766_WAY20469.1
Actinomycetes_Mycobacteriales_Mycobacteriaceae_Mycolicibacterium mageritense_53462_BBX37833.1
Actinomycetes_Mycobacteriales_Mycobacteriaceae_Mycolicibacter longobardus_1108812_ORW07246.1
Actinomycetes_Mycobacteriales_Mycobacteriaceae_Mycolicibacter arupensis_342002_ORA00374.1
Actinomycetes_Mycobacteriales_Mycobacteriaceae_Mycolicibacter minnesotensis_1118379_BBY35627.1
Actinomycetes_Mycobacteriales_Mycobacteriaceae_Mycobacteroides sp. H072_1720568_KRQ28866.1
Actinomycetes_Mycobacteriales_Mycobacteriaceae_Mycobacteroides chelonae_1460372_ANB00338.1
Actinomycetes_Mycobacteriales_Mycobacteriaceae_Mycobacteroides salmoniphilum_404941_QCH25971.1
Actinomycetes_Mycobacteriales_Mycobacteriaceae_Mycobacteroides abscessus_36809_QAB10400.1
Actinomycetes_Mycobacteriales_Mycobacteriaceae_Mycobacteroides immunogenum_83262_AMT72989.1
Actinomycetes_Mycobacteriales_Mycobacteriaceae_Mycobacteroides saopaulense_1578165_ALR13398.1
Actinomycetes_Mycobacteriales_Mycobacteriaceae_Mycobacteroides franklinii_948102_OHU21627.1
Actinomycetes_Mycobacteriales_Mycobacteriaceae_Mycobacteroides sp. CBMA 271_2606608_MUM21438.1
Actinomycetes_Mycobacteriales_Mycobacteriaceae_Mycobacteroides sp. CBMA 326_1904945_MUM19467.1
Actinomycetes_Mycobacteriales_Segniliparaceae_Segniliparus rugosus_679197_EFV14801.1
Actinomycetes_Mycobacteriales_Segniliparaceae_Segniliparus rugosus_679197_ERG69430.1
Actinomycetes_Mycobacteriales_Segniliparaceae_Segniliparus rotundus_640132_ADG96737.1
Actinomycetes_Mycobacteriales_Nocardiaceae_Nocardia seriolae_37332_BAW04831.1
Actinomycetes_Mycobacteriales_Nocardiaceae_Nocardia wallacei_480035_BCK56091.1
Actinomycetes_Mycobacteriales_Nocardiaceae_Nocardia seriolae_37332_BAW08012.1
Actinomycetes_Mycobacteriales_Nocardiaceae_Nocardia seriolae_37332_BAW07679.1
Actinomycetes_Mycobacteriales_Nocardiaceae_Nocardia otitidiscaviarum_1823_QDP79062.1
Actinomycetes_Mycobacteriales_Nocardiaceae_Nocardia brasiliensis_37326_ASF12648.1
Actinomycetes_Mycobacteriales_Nocardiaceae_Nocardia terpenica_455432_ATL67455.1
Actinomycetes_Mycobacteriales_Gordoniaceae_Skermania pinensis_1223536_WP_066473972.1
Actinomycetes_Mycobacteriales_Gordoniaceae_Skermania pinensis_39122_QXQ13436.1
Actinomycetes_Mycobacteriales_Nocardiaceae_Nocardia mangyaensis_2213200_APE33498.1
Actinomycetes_Mycobacteriales_Nocardiaceae_Nocardia seriolae_37332_BAW04694.1
Actinomycetes_Mycobacteriales_Nocardiaceae_Nocardia yunnanensis_2382165_AYF74290.1
Actinomycetes_Mycobacteriales_Nocardiaceae_Nocardia terpenica_455432_ATL66087.1
Actinomycetes_Mycobacteriales_Nocardiaceae_Nocardia wallacei_480035_BCK58074.1
Actinomycetes_Mycobacteriales_Nocardiaceae_Nocardia mangyaensis_2213200_APE38036.1
Actinomycetes_Mycobacteriales_Nocardiaceae_Nocardia terpenica_455432_ATL65929.1
Actinomycetes_Mycobacteriales_Nocardiaceae_Nocardia otitidiscaviarum_1823_QDP81570.1
Actinomycetes_Mycobacteriales_Nocardiaceae_Nocardia wallacei_480035_BCK58276.1
Actinomycetes_Mycobacteriales_Nocardiaceae_Nocardia yunnanensis_2382165_AYF75019.1
Actinomycetes_Mycobacteriales_Nocardiaceae_Nocardia seriolae_37332_BAW04515.1
Actinomycetes_Mycobacteriales_Nocardiaceae_Nocardia yunnanensis_2382165_AYF74144.1
Actinomycetes_Mycobacteriales_Nocardiaceae_Nocardia cyriacigeorgica_135487_AVH24622.1
Actinomycetes_Mycobacteriales_Gordoniaceae_Gordonia bronchialis_526226_ACY21200.1
Actinomycetes_Mycobacteriales_Tsukamurellaceae_Tsukamurella asaccharolytica_2592067_TWS20277.1
Actinomycetes_Mycobacteriales_Tsukamurellaceae_Tsukamurella conjunctivitidis_2592068_TWS25501.1
Actinomycetes_Mycobacteriales_Tsukamurellaceae_Tsukamurella sputi_2591848_TWS24900.1
Actinomycetes_Mycobacteriales_Tsukamurellaceae_Tsukamurella pseudospumae_239498_KXP15232.1
Actinomycetes_Mycobacteriales_Tsukamurellaceae_Tsukamurella tyrosinosolvens_57704_AUN40442.1
Actinomycetes_Mycobacteriales_Tsukamurellaceae_Tsukamurella tyrosinosolvens_57704_KZL95723.1
Actinomycetes_Mycobacteriales_Gordoniaceae_Jongsikchunia kroppenstedtii_468556_WP_018179608.1
Actinomycetes_Mycobacteriales_Mycobacteriaceae_Mycolicibacter acidiphilus_2835306_MBS9534711.1
Actinomycetes_Mycobacteriales_Mycobacteriaceae_Mycolicibacillus trivialis_1798_WP_085109668.1
Actinomycetes_Mycobacteriales_Mycobacteriaceae_Mycolicibacillus trivialis_1798_ORX05828.1
Actinomycetes_Mycobacteriales_Mycobacteriaceae_Mycolicibacillus koreensis_1069220_MCV7249703.1
Actinomycetes_Mycobacteriales_Mycobacteriaceae_Mycolicibacillus koreensis_1069220_OSC32984.1
Actinomycetes_Mycobacteriales_Mycobacteriaceae_Mycolicibacillus koreensis_1069220_BBY56815.1
Actinomycetes_Mycobacteriales_Mycobacteriaceae_Mycolicibacillus parakoreensis_1069221_MCV7315080.1
Actinomycetes_Mycobacteriales_Mycobacteriaceae_Mycolicibacillus parakoreensis_1069221_ULN53566.1
Actinomycetes_Mycobacteriales_Mycobacteriaceae_Mycolicibacillus parakoreensis_1069221_HLR99366.1

**Supplementary Figure 6.** Maximum-likelihood phylogeny of Des homologues in Actinobacteria. The tree shows the evolutionary relationships of desaturase homologues and their diversification across Mycobacteriales and other actinobacterial lineages. Multiple paralogues occur within Mycobacteriales, including lineage-specific expansions. This tree corresponds to the complete phylogeny underlying Figure 5b.

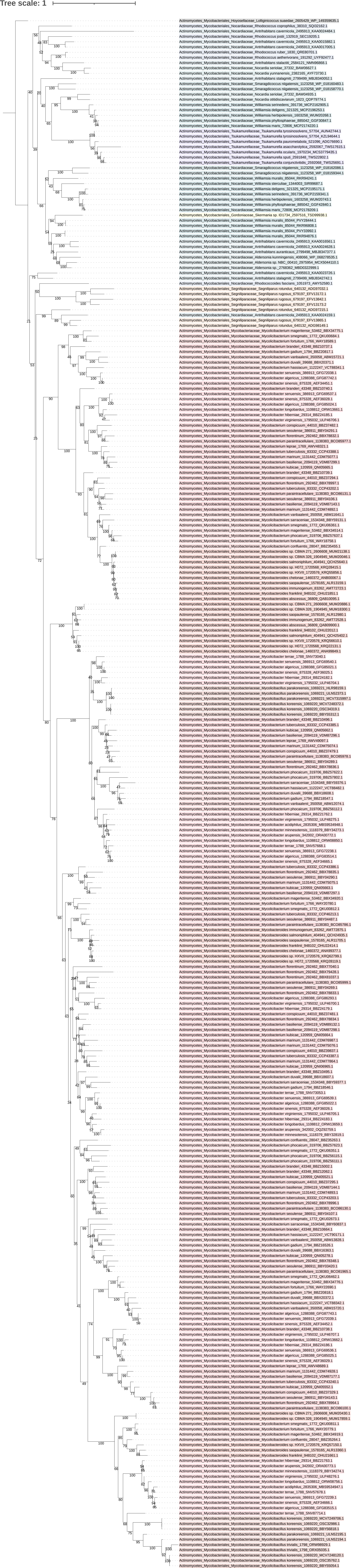

Tree scale: 1
Actinomycetes_Mycobacteriales_Hoyosellaceae_Lolliginicoccus suaedae_2605429_WP_149359635.1
Actinomycetes_Mycobacteriales_Nocardiaceae_Rhodococcus coprophilus_38310_SQI32162.1
Actinomycetes_Mycobacteriales_Nocardiaceae_Antrihabitans cavernicola_2495913_KAA0024484.1
Actinomycetes_Mycobacteriales_Nocardiaceae_Rhodococcus jostii_132919_SEC19205.1
Actinomycetes_Mycobacteriales_Nocardiaceae_Antrihabitans cavernicola_2495913_KAA0015882.1
Actinomycetes_Mycobacteriales_Nocardiaceae_Antrihabitans cavernicola_2495913_KAA0017005.1
Actinomycetes_Mycobacteriales_Nocardiaceae_Rhodococcus ruber_1830_QRE80701.1
Actinomycetes_Mycobacteriales_Nocardiaceae_Rhodococcus aetherivorans_191292_UYF92477.1
Actinomycetes_Mycobacteriales_Nocardiaceae_Antrihabitans stalactiti_2584121_NMN96868.1
Actinomycetes_Mycobacteriales_Nocardiaceae_Nocardia seriolae_37332_BAW06627.1
Actinomycetes_Mycobacteriales_Nocardiaceae_Nocardia yunnanensis_2382165_AYF73730.1
Actinomycetes_Mycobacteriales_Nocardiaceae_Antrihabitans stalagmiti_2799499_MBJ8340052.1
Actinomycetes_Mycobacteriales_Nocardiaceae_Smaragdicoccus niigatensis_1123258_WP_018160483.1
Actinomycetes_Mycobacteriales_Nocardiaceae_Smaragdicoccus niigatensis_1123258_WP_018158770.1
Actinomycetes_Mycobacteriales_Nocardiaceae_Nocardia seriolae_37332_BAW04935.1
Actinomycetes_Mycobacteriales_Nocardiaceae_Nocardia otitidiscaviarum_1823_QDP79774.1
Actinomycetes_Mycobacteriales_Nocardiaceae_Williamsia serinedens_391736_MCP2162905.1
Actinomycetes_Mycobacteriales_Nocardiaceae_Williamsia deligens_321325_MCP2196253.1
Actinomycetes_Mycobacteriales_Nocardiaceae_Williamsia herbipolensis_1603258_WUM20268.1
Actinomycetes_Mycobacteriales_Nocardiaceae_Williamsia phyllosphaerae_885042_GGF30847.1
Actinomycetes_Mycobacteriales_Nocardiaceae_Williamsia maris_72806_MCP2174220.1
Actinomycetes_Mycobacteriales_Tsukamurellaceae_Tsukamurella tyrosinosolvens_57704_AUN42744.1
Actinomycetes_Mycobacteriales_Tsukamurellaceae_Tsukamurella tyrosinosolvens_57704_KZL94644.1
Actinomycetes_Mycobacteriales_Tsukamurellaceae_Tsukamurella paurometabola_521096_ADG76690.1
Actinomycetes_Mycobacteriales_Tsukamurellaceae_Tsukamurella asaccharolytica_2592067_TWS17615.1
Actinomycetes_Mycobacteriales_Tsukamurellaceae_Tsukamurella ocularis_1970234_MCS3779435.1
Actinomycetes_Mycobacteriales_Tsukamurellaceae_Tsukamurella sputi_2591848_TWS22802.1
Actinomycetes_Mycobacteriales_Tsukamurellaceae_Tsukamurella conjunctivitidis_2592068_TWS25691.1
Actinomycetes_Mycobacteriales_Nocardiaceae_Smaragdicoccus niigatensis_1123258_WP_018162086.1
Actinomycetes_Mycobacteriales_Nocardiaceae_Smaragdicoccus niigatensis_1123258_WP_018159344.1
Actinomycetes_Mycobacteriales_Nocardiaceae_Williamsia muralis_85044_RKR94241.1
Actinomycetes_Mycobacteriales_Nocardiaceae_Williamsia sterculiae_1344003_SIR99687.1
Actinomycetes_Mycobacteriales_Nocardiaceae_Williamsia deligens_321325_MCP2195171.1
Actinomycetes_Mycobacteriales_Nocardiaceae_Williamsia serinedens_391736_MCP2159341.1
Actinomycetes_Mycobacteriales_Nocardiaceae_Williamsia herbipolensis_1603258_WUM20743.1
Actinomycetes_Mycobacteriales_Nocardiaceae_Williamsia phyllosphaerae_885042_GGF42840.1
Actinomycetes_Mycobacteriales_Nocardiaceae_Williamsia maris_72806_MCP2178209.1
Actinomycetes_Mycobacteriales_Gordoniaceae_Skermania sp. ID1734_2597516_TSD99938.1
Actinomycetes_Mycobacteriales_Nocardiaceae_Williamsia muralis_85044_PVY28444.1
Actinomycetes_Mycobacteriales_Nocardiaceae_Williamsia muralis_85044_RKR96808.1
Actinomycetes_Mycobacteriales_Nocardiaceae_Williamsia muralis_85044_PVY33992.1
Actinomycetes_Mycobacteriales_Nocardiaceae_Williamsia muralis_85044_RKR94876.1
Actinomycetes_Mycobacteriales_Nocardiaceae_Antrihabitans cavernicola_2495913_KAA0016561.1
Actinomycetes_Mycobacteriales_Nocardiaceae_Antrihabitans cavernicola_2495913_KAA0024628.1
Actinomycetes_Mycobacteriales_Nocardiaceae_Antrihabitans auranticaus_2799498_MBJ8347377.1
Actinomycetes_Mycobacteriales_Nocardiaceae_Aldersonia kunmingensis_408066_WP_068278535.1
Actinomycetes_Mycobacteriales_Nocardiaceae_Aldersonia sp. NBC_00410_2975954_MCX5044110.1
Actinomycetes_Mycobacteriales_Nocardiaceae_Aldersonia sp._2768362_MBD0322999.1
Actinomycetes_Mycobacteriales_Nocardiaceae_Antrihabitans cavernicola_2495913_KAA0023726.1
Actinomycetes_Mycobacteriales_Nocardiaceae_Antrihabitans stalagmiti_2799499_MBJ8342742.1
Actinomycetes_Mycobacteriales_Nocardiaceae_Rhodococcoides fascians_1051973_AMY52580.1
Actinomycetes_Mycobacteriales_Segniliparaceae_Segniliparus rotundus_640132_ADG97032.1
Actinomycetes_Mycobacteriales_Segniliparaceae_Segniliparus rugosus_679197_EFV13172.1
Actinomycetes_Mycobacteriales_Segniliparaceae_Segniliparus rugosus_679197_EFV13842.1
Actinomycetes_Mycobacteriales_Segniliparaceae_Segniliparus rugosus_679197_EFV13173.2
Actinomycetes_Mycobacteriales_Segniliparaceae_Segniliparus rotundus_640132_ADG97215.1
Actinomycetes_Mycobacteriales_Nocardiaceae_Antrihabitans cavernicola_2495913_KAA0024159.1
Actinomycetes_Mycobacteriales_Segniliparaceae_Segniliparus rugosus_679197_EFV13865.1
Actinomycetes_Mycobacteriales_Segniliparaceae_Segniliparus rotundus_640132_ADG98149.1
Actinomycetes_Mycobacteriales_Mycobacteriaceae_Mycolicibacterium mageritense_53462_BBX34775.1
Actinomycetes_Mycobacteriales_Mycobacteriaceae_Mycolicibacterium smegmatis_1772_QKU00684.1
Actinomycetes_Mycobacteriales_Mycobacteriaceae_Mycolicibacterium fortuitum_1766_WAY18589.1
Actinomycetes_Mycobacteriales_Mycobacteriaceae_Mycobacterium branderi_43348_BBZ10737.1
Actinomycetes_Mycobacteriales_Mycobacteriaceae_Mycolicibacterium gadium_1794_BBZ20817.1
Actinomycetes_Mycobacteriales_Mycobacteriaceae_Mycolicibacterium vanbaalenii_350058_ABM15721.1
Actinomycetes_Mycobacteriales_Mycobacteriaceae_Mycolicibacterium duvalii_39688_BBX20371.1
Actinomycetes_Mycobacteriales_Mycobacteriaceae_Mycolicibacterium hassiacum_1122247_VCT88341.1
Actinomycetes_Mycobacteriales_Mycobacteriaceae_Mycolicibacter senuensis_386913_GFG72038.1
Actinomycetes_Mycobacteriales_Mycobacteriaceae_Mycolicibacter algericus_1288388_GFG87742.1
Actinomycetes_Mycobacteriales_Mycobacteriaceae_Mycolicibacter sinensis_875328_AEF34451.1
Actinomycetes_Mycobacteriales_Mycobacteriaceae_Mycobacterium branderi_43348_BBZ10740.1
Actinomycetes_Mycobacteriales_Mycobacteriaceae_Mycolicibacter senuensis_386913_GFG69537.1
Actinomycetes_Mycobacteriales_Mycobacteriaceae_Mycolicibacter sinensis_875328_AEF36028.1
Actinomycetes_Mycobacteriales_Mycobacteriaceae_Mycolicibacter algericus_1288388_GFG85024.1
Actinomycetes_Mycobacteriales_Mycobacteriaceae_Mycolicibacter longobardus_1108812_ORW13661.1
Actinomycetes_Mycobacteriales_Mycobacteriaceae_Mycolicibacter hiberniae_29314_BBZ24185.1
Actinomycetes_Mycobacteriales_Mycobacteriaceae_Mycolicibacter virginiensis_1795032_ULP46706.1
Actinomycetes_Mycobacteriales_Mycobacteriaceae_Mycobacterium conspicuum_44010_BBZ37482.1
Actinomycetes_Mycobacteriales_Mycobacteriaceae_Mycobacterium seoulense_386911_BBY04291.1
Actinomycetes_Mycobacteriales_Mycobacteriaceae_Mycobacterium florentinum_292462_BBX78832.1
Actinomycetes_Mycobacteriales_Mycobacteriaceae_Mycobacterium paraintracellulare_1138383_BCO85977.1
Actinomycetes_Mycobacteriales_Mycobacteriaceae_Mycobacterium leprae_1769_AWV48321.1
Actinomycetes_Mycobacteriales_Mycobacteriaceae_Mycobacterium tuberculosis_83332_CCP43388.1
Actinomycetes_Mycobacteriales_Mycobacteriaceae_Mycobacterium marinum_1131442_CDM75077.1
Actinomycetes_Mycobacteriales_Mycobacteriaceae_Mycobacterium basiliense_2094119_VDM87299.1
Actinomycetes_Mycobacteriales_Mycobacteriaceae_Mycobacterium kubicae_120959_QNI05665.1
Actinomycetes_Mycobacteriales_Mycobacteriaceae_Mycobacterium branderi_43348_BBZ10739.1
Actinomycetes_Mycobacteriales_Mycobacteriaceae_Mycobacterium conspicuum_44010_BBZ37294.1
Actinomycetes_Mycobacteriales_Mycobacteriaceae_Mycobacterium florentinum_292462_BBX78997.1
Actinomycetes_Mycobacteriales_Mycobacteriaceae_Mycobacterium tuberculosis_83332_CCP43202.1
Actinomycetes_Mycobacteriales_Mycobacteriaceae_Mycobacterium paraintracellulare_1138383_BCO86131.1
Actinomycetes_Mycobacteriales_Mycobacteriaceae_Mycobacterium seoulense_386911_BBY04106.1
Actinomycetes_Mycobacteriales_Mycobacteriaceae_Mycobacterium basiliense_2094119_VDM87143.1
Actinomycetes_Mycobacteriales_Mycobacteriaceae_Mycobacterium marinum_1131442_CDM74892.1
Actinomycetes_Mycobacteriales_Mycobacteriaceae_Mycolicibacterium vanbaalenii_350058_ABM11641.1
Actinomycetes_Mycobacteriales_Mycobacteriaceae_Mycolicibacterium sarraceniae_1534348_BBY59131.1
Actinomycetes_Mycobacteriales_Mycobacteriaceae_Mycolicibacterium smegmatis_1772_QKU06361.1
Actinomycetes_Mycobacteriales_Mycobacteriaceae_Mycolicibacterium mageritense_53462_BBX34514.1
Actinomycetes_Mycobacteriales_Mycobacteriaceae_Mycolicibacterium phocaicum_319706_BBZ57637.1
Actinomycetes_Mycobacteriales_Mycobacteriaceae_Mycolicibacterium fortuitum_1766_WAY18758.1
Actinomycetes_Mycobacteriales_Mycobacteriaceae_Mycolicibacterium confluentis_28047_BBZ35455.1
Actinomycetes_Mycobacteriales_Mycobacteriaceae_Mycobacteroides sp. CBMA 271_2606608_MUM21138.1
Actinomycetes_Mycobacteriales_Mycobacteriaceae_Mycobacteroides sp. CBMA 326_1904945_MUM20046.1
Actinomycetes_Mycobacteriales_Mycobacteriaceae_Mycobacteroides salmoniphilum_404941_QCH25640.1
Actinomycetes_Mycobacteriales_Mycobacteriaceae_Mycobacteroides sp. H072_1720568_KRQ28415.1
Actinomycetes_Mycobacteriales_Mycobacteriaceae_Mycobacteroides sp. HXVII_1720576_KRQ55856.1
Actinomycetes_Mycobacteriales_Mycobacteriaceae_Mycobacteroides chelonae_1460372_ANB00067.1
Actinomycetes_Mycobacteriales_Mycobacteriaceae_Mycobacteroides saopaulense_1578165_ALR13159.1
Actinomycetes_Mycobacteriales_Mycobacteriaceae_Mycobacteroides immunogenum_83262_AMT72723.1
Actinomycetes_Mycobacteriales_Mycobacteriaceae_Mycobacteroides franklinii_948102_OHU21851.1
Actinomycetes_Mycobacteriales_Mycobacteriaceae_Mycobacteroides abscessus_36809_QAB10095.1
Actinomycetes_Mycobacteriales_Mycobacteriaceae_Mycobacteroides sp. CBMA 271_2606608_MUM20886.1
Actinomycetes_Mycobacteriales_Mycobacteriaceae_Mycobacteroides sp. CBMA 326_1904945_MUM18300.1
Actinomycetes_Mycobacteriales_Mycobacteriaceae_Mycobacteroides saopaulense_1578165_ALR12980.1
Actinomycetes_Mycobacteriales_Mycobacteriaceae_Mycobacteroides immunogenum_83262_AMT72528.1
Actinomycetes_Mycobacteriales_Mycobacteriaceae_Mycobacteroides abscessus_36809_QAB09900.1
Actinomycetes_Mycobacteriales_Mycobacteriaceae_Mycobacteroides franklinii_948102_OHU22012.1
Actinomycetes_Mycobacteriales_Mycobacteriaceae_Mycobacteroides salmoniphilum_404941_QCH25402.1
Actinomycetes_Mycobacteriales_Mycobacteriaceae_Mycobacteroides sp. HXVII_1720576_KRQ56610.1
Actinomycetes_Mycobacteriales_Mycobacteriaceae_Mycobacteroides sp. H072_1720568_KRQ22131.1
Actinomycetes_Mycobacteriales_Mycobacteriaceae_Mycobacteroides chelonae_1460372_ANA99849.1
Actinomycetes_Mycobacteriales_Mycobacteriaceae_Mycolicibacter terrae_1788_SNV73040.1
Actinomycetes_Mycobacteriales_Mycobacteriaceae_Mycolicibacter senuensis_386913_GFG69540.1
Actinomycetes_Mycobacteriales_Mycobacteriaceae_Mycolicibacter algericus_1288388_GFG85021.1
Actinomycetes_Mycobacteriales_Mycobacteriaceae_Mycolicibacter sinensis_875328_AEF36025.1
Actinomycetes_Mycobacteriales_Mycobacteriaceae_Mycolicibacter hiberniae_29314_BBZ24182.1
Actinomycetes_Mycobacteriales_Mycobacteriaceae_Mycolicibacter virginiensis_1795032_ULP46704.1
Actinomycetes_Mycobacteriales_Mycobacteriaceae_Mycolicibacillus parakoreensis_1069221_HLR98159.1
Actinomycetes_Mycobacteriales_Mycobacteriaceae_Mycolicibacillus parakoreensis_1069221_ULN52373.1
Actinomycetes_Mycobacteriales_Mycobacteriaceae_Mycolicibacillus parakoreensis_1069221_MCV7315997.1
Actinomycetes_Mycobacteriales_Mycobacteriaceae_Mycolicibacillus koreensis_1069220_MCV7248372.1
Actinomycetes_Mycobacteriales_Mycobacteriaceae_Mycolicibacillus koreensis_1069220_OSC34319.1
Actinomycetes_Mycobacteriales_Mycobacteriaceae_Mycolicibacillus koreensis_1069220_BBY55312.1
Actinomycetes_Mycobacteriales_Mycobacteriaceae_Mycobacterium branderi_43348_BBZ10496.1
Actinomycetes_Mycobacteriales_Mycobacteriaceae_Mycobacterium tuberculosis_83332_CCP43385.1
Actinomycetes_Mycobacteriales_Mycobacteriaceae_Mycobacterium kubicae_120959_QNI05662.1
Actinomycetes_Mycobacteriales_Mycobacteriaceae_Mycobacterium basiliense_2094119_VDM87296.1
Actinomycetes_Mycobacteriales_Mycobacteriaceae_Mycobacterium leprae_1769_AWV49097.1
Actinomycetes_Mycobacteriales_Mycobacteriaceae_Mycobacterium marinum_1131442_CDM75074.1
Actinomycetes_Mycobacteriales_Mycobacteriaceae_Mycobacterium conspicuum_44010_BBZ37479.1
Actinomycetes_Mycobacteriales_Mycobacteriaceae_Mycobacterium paraintracellulare_1138383_BCO85978.1
Actinomycetes_Mycobacteriales_Mycobacteriaceae_Mycobacterium seoulense_386911_BBY04289.1
Actinomycetes_Mycobacteriales_Mycobacteriaceae_Mycobacterium florentinum_292462_BBX78836.1
Actinomycetes_Mycobacteriales_Mycobacteriaceae_Mycolicibacterium phocaicum_319706_BBZ57622.1
Actinomycetes_Mycobacteriales_Mycobacteriaceae_Mycolicibacterium phocaicum_319706_BBZ57802.1
Actinomycetes_Mycobacteriales_Mycobacteriaceae_Mycolicibacterium sarraceniae_1534348_BBY59376.1
Actinomycetes_Mycobacteriales_Mycobacteriaceae_Mycolicibacterium hassiacum_1122247_VCT88482.1
Actinomycetes_Mycobacteriales_Mycobacteriaceae_Mycolicibacterium duvalii_39688_BBX18608.1
Actinomycetes_Mycobacteriales_Mycobacteriaceae_Mycolicibacterium gadium_1794_BBZ18547.1
Actinomycetes_Mycobacteriales_Mycobacteriaceae_Mycolicibacterium vanbaalenii_350058_ABM12074.1
Actinomycetes_Mycobacteriales_Mycobacteriaceae_Mycolicibacterium phocaicum_319706_BBZ56112.1
Actinomycetes_Mycobacteriales_Mycobacteriaceae_Mycolicibacter hiberniae_29314_BBZ21762.1
Actinomycetes_Mycobacteriales_Mycobacteriaceae_Mycolicibacter virginiensis_1795032_ULP48275.1
Actinomycetes_Mycobacteriales_Mycobacteriaceae_Mycolicibacter acidiphilus_2835306_MBS9534948.1
Actinomycetes_Mycobacteriales_Mycobacteriaceae_Mycolicibacter minnesotensis_1118379_BBY34273.1
Actinomycetes_Mycobacteriales_Mycobacteriaceae_Mycolicibacter arupensis_342002_ORA00772.1
Actinomycetes_Mycobacteriales_Mycobacteriaceae_Mycolicibacter longobardus_1108812_ORW08850.1
Actinomycetes_Mycobacteriales_Mycobacteriaceae_Mycolicibacter terrae_1788_SNV57668.1
Actinomycetes_Mycobacteriales_Mycobacteriaceae_Mycolicibacter senuensis_386913_GFG72238.1
Actinomycetes_Mycobacteriales_Mycobacteriaceae_Mycolicibacter algericus_1288388_GFG83514.1
Actinomycetes_Mycobacteriales_Mycobacteriaceae_Mycolicibacter sinensis_875328_AEF34665.1
Actinomycetes_Mycobacteriales_Mycobacteriaceae_Mycobacterium tuberculosis_83332_CCP43386.1
Actinomycetes_Mycobacteriales_Mycobacteriaceae_Mycobacterium florentinum_292462_BBX78835.1
Actinomycetes_Mycobacteriales_Mycobacteriaceae_Mycobacterium seoulense_386911_BBY04290.1
Actinomycetes_Mycobacteriales_Mycobacteriaceae_Mycobacterium marinum_1131442_CDM75075.1
Actinomycetes_Mycobacteriales_Mycobacteriaceae_Mycobacterium kubicae_120959_QNI05663.1
Actinomycetes_Mycobacteriales_Mycobacteriaceae_Mycobacterium basiliense_2094119_VDM87297.1
Actinomycetes_Mycobacteriales_Mycobacteriaceae_Mycolicibacterium mageritense_53462_BBX34920.1
Actinomycetes_Mycobacteriales_Mycobacteriaceae_Mycolicibacterium fortuitum_1766_WAY20780.1
Actinomycetes_Mycobacteriales_Mycobacteriaceae_Mycolicibacterium smegmatis_1772_QKU00812.1
Actinomycetes_Mycobacteriales_Mycobacteriaceae_Mycobacterium tuberculosis_83332_CCP46213.1
Actinomycetes_Mycobacteriales_Mycobacteriaceae_Mycobacterium seoulense_386911_BBY04487.1
Actinomycetes_Mycobacteriales_Mycobacteriaceae_Mycobacterium paraintracellulare_1138383_BCO85786.1
Actinomycetes_Mycobacteriales_Mycobacteriaceae_Mycobacteroides immunogenum_83262_AMT72875.1
Actinomycetes_Mycobacteriales_Mycobacteriaceae_Mycobacteroides salmoniphilum_404941_QCH24935.1
Actinomycetes_Mycobacteriales_Mycobacteriaceae_Mycobacteroides saopaulense_1578165_ALR11705.1
Actinomycetes_Mycobacteriales_Mycobacteriaceae_Mycobacteroides franklinii_948102_OHU22414.1
Actinomycetes_Mycobacteriales_Mycobacteriaceae_Mycobacteroides chelonae_1460372_ANA99377.1
Actinomycetes_Mycobacteriales_Mycobacteriaceae_Mycobacteroides sp. HXVII_1720576_KRQ62799.1
Actinomycetes_Mycobacteriales_Mycobacteriaceae_Mycobacteroides sp. H072_1720568_KRQ28119.1
Actinomycetes_Mycobacteriales_Mycobacteriaceae_Mycobacterium florentinum_292462_BBX77040.1
Actinomycetes_Mycobacteriales_Mycobacteriaceae_Mycobacterium florentinum_292462_BBX79428.1
Actinomycetes_Mycobacteriales_Mycobacteriaceae_Mycobacterium florentinum_292462_BBX81037.1
Actinomycetes_Mycobacteriales_Mycobacteriaceae_Mycobacterium paraintracellulare_1138383_BCO85999.1
Actinomycetes_Mycobacteriales_Mycobacteriaceae_Mycobacterium seoulense_386911_BBY04269.1
Actinomycetes_Mycobacteriales_Mycobacteriaceae_Mycobacterium florentinum_292462_BBX78833.1
Actinomycetes_Mycobacteriales_Mycobacteriaceae_Mycolicibacter algericus_1288388_GFG86293.1
Actinomycetes_Mycobacteriales_Mycobacteriaceae_Mycolicibacter virginiensis_1795032_ULP46700.1
Actinomycetes_Mycobacteriales_Mycobacteriaceae_Mycolicibacter hiberniae_29314_BBZ24179.1
Actinomycetes_Mycobacteriales_Mycobacteriaceae_Mycobacterium conspicuum_44010_BBZ37481.1
Actinomycetes_Mycobacteriales_Mycobacteriaceae_Mycobacterium florentinum_292462_BBX78834.1
Actinomycetes_Mycobacteriales_Mycobacteriaceae_Mycobacterium basiliense_2094119_VDM89132.1
Actinomycetes_Mycobacteriales_Mycobacteriaceae_Mycobacterium basiliense_2094119_VDM87298.1
Actinomycetes_Mycobacteriales_Mycobacteriaceae_Mycobacterium kubicae_120959_QNI05664.1
Actinomycetes_Mycobacteriales_Mycobacteriaceae_Mycobacterium marinum_1131442_CDM76987.1
Actinomycetes_Mycobacteriales_Mycobacteriaceae_Mycobacterium marinum_1131442_CDM75076.1
Actinomycetes_Mycobacteriales_Mycobacteriaceae_Mycobacterium conspicuum_44010_BBZ39837.1
Actinomycetes_Mycobacteriales_Mycobacteriaceae_Mycobacterium tuberculosis_83332_CCP43387.1
Actinomycetes_Mycobacteriales_Mycobacteriaceae_Mycobacterium marinum_1131442_CDM77864.1
Actinomycetes_Mycobacteriales_Mycobacteriaceae_Mycobacterium kubicae_120959_QNI06965.1
Actinomycetes_Mycobacteriales_Mycobacteriaceae_Mycobacterium branderi_43348_BBZ10495.1
Actinomycetes_Mycobacteriales_Mycobacteriaceae_Mycolicibacterium duvalii_39688_BBX18607.1
Actinomycetes_Mycobacteriales_Mycobacteriaceae_Mycolicibacterium sarraceniae_1534348_BBY59377.1
Actinomycetes_Mycobacteriales_Mycobacteriaceae_Mycolicibacterium gadium_1794_BBZ18546.1
Actinomycetes_Mycobacteriales_Mycobacteriaceae_Mycolicibacter terrae_1788_SNV73053.1
Actinomycetes_Mycobacteriales_Mycobacteriaceae_Mycolicibacter senuensis_386913_GFG69539.1
Actinomycetes_Mycobacteriales_Mycobacteriaceae_Mycolicibacter algericus_1288388_GFG85022.1
Actinomycetes_Mycobacteriales_Mycobacteriaceae_Mycolicibacter sinensis_875328_AEF36026.1
Actinomycetes_Mycobacteriales_Mycobacteriaceae_Mycolicibacter virginiensis_1795032_ULP46705.1
Actinomycetes_Mycobacteriales_Mycobacteriaceae_Mycolicibacter hiberniae_29314_BBZ24183.1
Actinomycetes_Mycobacteriales_Mycobacteriaceae_Mycolicibacter longobardus_1108812_ORW13659.1
Actinomycetes_Mycobacteriales_Mycobacteriaceae_Mycolicibacter arupensis_342002_OQZ92759.1
Actinomycetes_Mycobacteriales_Mycobacteriaceae_Mycolicibacter minnesotensis_1118379_BBY32819.1
Actinomycetes_Mycobacteriales_Mycobacteriaceae_Mycolicibacterium confluentis_28047_BBZ35263.1
Actinomycetes_Mycobacteriales_Mycobacteriaceae_Mycolicibacterium phocaicum_319706_BBZ57623.1
Actinomycetes_Mycobacteriales_Mycobacteriaceae_Mycolicibacterium smegmatis_1772_QKU06351.1
Actinomycetes_Mycobacteriales_Mycobacteriaceae_Mycolicibacterium phocaicum_319706_BBZ56115.1
Actinomycetes_Mycobacteriales_Mycobacteriaceae_Mycolicibacterium phocaicum_319706_BBZ56111.1
Actinomycetes_Mycobacteriales_Mycobacteriaceae_Mycobacterium branderi_43348_BBZ15002.1
Actinomycetes_Mycobacteriales_Mycobacteriaceae_Mycobacterium branderi_43348_BBZ12062.1
Actinomycetes_Mycobacteriales_Mycobacteriaceae_Mycobacterium kubicae_120959_QNI05521.1
Actinomycetes_Mycobacteriales_Mycobacteriaceae_Mycobacterium conspicuum_44010_BBZ37295.1
Actinomycetes_Mycobacteriales_Mycobacteriaceae_Mycobacterium basiliense_2094119_VDM87144.1
Actinomycetes_Mycobacteriales_Mycobacteriaceae_Mycobacterium marinum_1131442_CDM74893.1
Actinomycetes_Mycobacteriales_Mycobacteriaceae_Mycobacterium tuberculosis_83332_CCP43203.1
Actinomycetes_Mycobacteriales_Mycobacteriaceae_Mycobacterium florentinum_292462_BBX78996.1
Actinomycetes_Mycobacteriales_Mycobacteriaceae_Mycobacterium paraintracellulare_1138383_BCO86130.1
Actinomycetes_Mycobacteriales_Mycobacteriaceae_Mycobacterium seoulense_386911_BBY04107.1
Actinomycetes_Mycobacteriales_Mycobacteriaceae_Mycolicibacterium smegmatis_1772_QKU02673.1
Actinomycetes_Mycobacteriales_Mycobacteriaceae_Mycolicibacterium sarraceniae_1534348_BBY60837.1
Actinomycetes_Mycobacteriales_Mycobacteriaceae_Mycobacterium branderi_43348_BBZ10664.1
Actinomycetes_Mycobacteriales_Mycobacteriaceae_Mycolicibacterium hassiacum_1122247_VCT90171.1
Actinomycetes_Mycobacteriales_Mycobacteriaceae_Mycolicibacterium vanbaalenii_350058_ABM13828.1
Actinomycetes_Mycobacteriales_Mycobacteriaceae_Mycolicibacterium gadium_1794_BBZ16526.1
Actinomycetes_Mycobacteriales_Mycobacteriaceae_Mycolicibacterium duvalii_39688_BBX16363.1
Actinomycetes_Mycobacteriales_Mycobacteriaceae_Mycobacterium kubicae_120959_QNI05278.1
Actinomycetes_Mycobacteriales_Mycobacteriaceae_Mycobacterium florentinum_292462_BBX78348.1
Actinomycetes_Mycobacteriales_Mycobacteriaceae_Mycobacterium seoulense_386911_BBY03420.1
Actinomycetes_Mycobacteriales_Mycobacteriaceae_Mycobacterium paraintracellulare_1138383_BCO81965.1
Actinomycetes_Mycobacteriales_Mycobacteriaceae_Mycolicibacterium smegmatis_1772_QKU06462.1
Actinomycetes_Mycobacteriales_Mycobacteriaceae_Mycolicibacterium mageritense_53462_BBX34776.1
Actinomycetes_Mycobacteriales_Mycobacteriaceae_Mycolicibacterium fortuitum_1766_WAY22690.1
Actinomycetes_Mycobacteriales_Mycobacteriaceae_Mycolicibacterium gadium_1794_BBZ20818.1
Actinomycetes_Mycobacteriales_Mycobacteriaceae_Mycolicibacterium duvalii_39688_BBX20372.1
Actinomycetes_Mycobacteriales_Mycobacteriaceae_Mycolicibacterium hassiacum_1122247_VCT88342.1
Actinomycetes_Mycobacteriales_Mycobacteriaceae_Mycolicibacterium vanbaalenii_350058_ABM15720.1
Actinomycetes_Mycobacteriales_Mycobacteriaceae_Mycolicibacter algericus_1288388_GFG87743.1
Actinomycetes_Mycobacteriales_Mycobacteriaceae_Mycolicibacter senuensis_386913_GFG72039.1
Actinomycetes_Mycobacteriales_Mycobacteriaceae_Mycolicibacter sinensis_875328_AEF34452.1
Actinomycetes_Mycobacteriales_Mycobacteriaceae_Mycobacterium branderi_43348_BBZ10738.1
Actinomycetes_Mycobacteriales_Mycobacteriaceae_Mycolicibacter virginiensis_1795032_ULP46707.1
Actinomycetes_Mycobacteriales_Mycobacteriaceae_Mycolicibacter longobardus_1108812_ORW13662.1
Actinomycetes_Mycobacteriales_Mycobacteriaceae_Mycolicibacter hiberniae_29314_BBZ24186.1
Actinomycetes_Mycobacteriales_Mycobacteriaceae_Mycolicibacter senuensis_386913_GFG69536.1
Actinomycetes_Mycobacteriales_Mycobacteriaceae_Mycolicibacter algericus_1288388_GFG85025.1
Actinomycetes_Mycobacteriales_Mycobacteriaceae_Mycolicibacter sinensis_875328_AEF36029.1
Actinomycetes_Mycobacteriales_Mycobacteriaceae_Mycobacterium leprae_1769_AWV48689.1
Actinomycetes_Mycobacteriales_Mycobacteriaceae_Mycobacterium marinum_1131442_CDM74928.1
Actinomycetes_Mycobacteriales_Mycobacteriaceae_Mycobacterium basiliense_2094119_VDM87177.1
Actinomycetes_Mycobacteriales_Mycobacteriaceae_Mycobacterium tuberculosis_83332_CCP43240.1
Actinomycetes_Mycobacteriales_Mycobacteriaceae_Mycobacterium kubicae_120959_QNI05552.1
Actinomycetes_Mycobacteriales_Mycobacteriaceae_Mycobacterium conspicuum_44010_BBZ37329.1
Actinomycetes_Mycobacteriales_Mycobacteriaceae_Mycobacterium seoulense_386911_BBY04143.1
Actinomycetes_Mycobacteriales_Mycobacteriaceae_Mycobacterium florentinum_292462_BBX78964.1
Actinomycetes_Mycobacteriales_Mycobacteriaceae_Mycobacterium paraintracellulare_1138383_BCO86100.1
Actinomycetes_Mycobacteriales_Mycobacteriaceae_Mycobacteroides sp. CBMA 271_2606608_MUM20430.1
Actinomycetes_Mycobacteriales_Mycobacteriaceae_Mycobacteroides sp. CBMA 326_1904945_MUM17859.1
Actinomycetes_Mycobacteriales_Mycobacteriaceae_Mycolicibacterium smegmatis_1772_QKU00811.1
Actinomycetes_Mycobacteriales_Mycobacteriaceae_Mycolicibacterium fortuitum_1766_WAY20779.1
Actinomycetes_Mycobacteriales_Mycobacteriaceae_Mycolicibacterium mageritense_53462_BBX34919.1
Actinomycetes_Mycobacteriales_Mycobacteriaceae_Mycolicibacterium confluentis_28047_BBZ35264.1
Actinomycetes_Mycobacteriales_Mycobacteriaceae_Mycobacteroides sp. HXVII_1720576_KRQ57150.1
Actinomycetes_Mycobacteriales_Mycobacteriaceae_Mycobacteroides saopaulense_1578165_ALR13360.1
Actinomycetes_Mycobacteriales_Mycobacteriaceae_Mycobacteroides franklinii_948102_OHU21661.1
Actinomycetes_Mycobacteriales_Mycobacteriaceae_Mycolicibacter hiberniae_29314_BBZ21763.1
Actinomycetes_Mycobacteriales_Mycobacteriaceae_Mycolicibacter arupensis_342002_ORA00773.1
Actinomycetes_Mycobacteriales_Mycobacteriaceae_Mycolicibacter minnesotensis_1118379_BBY34274.1
Actinomycetes_Mycobacteriales_Mycobacteriaceae_Mycolicibacter virginiensis_1795032_ULP48276.1
Actinomycetes_Mycobacteriales_Mycobacteriaceae_Mycolicibacter longobardus_1108812_ORW08756.1
Actinomycetes_Mycobacteriales_Mycobacteriaceae_Mycolicibacter acidiphilus_2835306_MBS9534947.1
Actinomycetes_Mycobacteriales_Mycobacteriaceae_Mycolicibacter terrae_1788_SNV57678.1
Actinomycetes_Mycobacteriales_Mycobacteriaceae_Mycolicibacter senuensis_386913_GFG72239.1
Actinomycetes_Mycobacteriales_Mycobacteriaceae_Mycolicibacter sinensis_875328_AEF34666.1
Actinomycetes_Mycobacteriales_Mycobacteriaceae_Mycolicibacter algericus_1288388_GFG83515.1
Actinomycetes_Mycobacteriales_Mycobacteriaceae_Mycolicibacter terrae_1788_SNV87714.1
Actinomycetes_Mycobacteriales_Mycobacteriaceae_Mycolicibacillus koreensis_1069220_MCV7249706.1
Actinomycetes_Mycobacteriales_Mycobacteriaceae_Mycolicibacillus koreensis_1069220_OSC32986.1
Actinomycetes_Mycobacteriales_Mycobacteriaceae_Mycolicibacillus koreensis_1069220_BBY56818.1
Actinomycetes_Mycobacteriales_Mycobacteriaceae_Mycolicibacillus parakoreensis_1069221_ULN52195.1
Actinomycetes_Mycobacteriales_Mycobacteriaceae_Mycolicibacillus parakoreensis_1069221_ULN52194.1
Actinomycetes_Mycobacteriales_Mycobacteriaceae_Mycolicibacillus trivialis_1798_ORW98929.1
Actinomycetes_Mycobacteriales_Mycobacteriaceae_Mycolicibacillus trivialis_1798_ORX05035.1
Actinomycetes_Mycobacteriales_Mycobacteriaceae_Mycolicibacillus koreensis_1069220_MCV7248120.1
Actinomycetes_Mycobacteriales_Mycobacteriaceae_Mycolicibacillus koreensis_1069220_OSC35762.1
Actinomycetes_Mycobacteriales_Mycobacteriaceae_Mycolicibacillus koreensis_1069220_BBY55054.1
56 48 83 100 52 100 94 100 100
40 20 100 99 95 40 100 41 38 65 94 100 100 56 39 39 96 98
100 52 43 68 100 100 81 66 75 94 100 54 100 59 100 25 68 68 100
75 50 100 100 100 99 21 89 99
100 81 98 46 99 100 97 53 100 100 100
90 100 100 63 100 92 47 80 100 97 25 86 81 100 100 78 89 75
81 90 93 94 98 56 77 81 69 76 100 96 100 66 77 100 72 100 63 90 80 62 95 82 70
100 91 62 88 100 59 91 100 65
98 100 100 40 100 35 100 100 100 100 100 80 100 99 66 45 25 23 47 93 80
81 91 100 47 96 66 76 59 87 78 98 84 43 79 64 72 62 75 100
100 50 99 41 58 99 73 66 100 94 73 100 48 46 52 88 63 100
29 47 100 86 48 51 100 92 55 63 56 94 77 77 49 60 80 78 28 85 90
97 42 99 84 100 34 99 100 99 40 96 57 100
49 61 84 96 93 100 65 55 98 60 43 38 89 100
99 54 49 89 35 48 80 45 100 95 78
100 71 100 100 91 41 40 93 100 59 74
91 100 73 70 95 99 100 100 99 90 49 98 77 100 100 83
100 100 95 85 100 79 100 88 54 85 66 100 82 96 70 100 80 94 85
68 100 75 95 100 100 92 100

**Supplementary Figure 7.** Maximum-likelihood phylogeny of mycolic acid methyltransferases and cyclopropane synthases in Mycobacteriales. The tree shows the evolutionary diversification of enzymes associated with mycolic acid modifications, including homologues of MmaA1–MmaA4, CmaA1, CmaA2, PcaA, and UmaA. A major lineage-specific expansion is observed within Mycobacteriaceae. This tree corresponds to the complete phylogeny underlying Figure 5c.

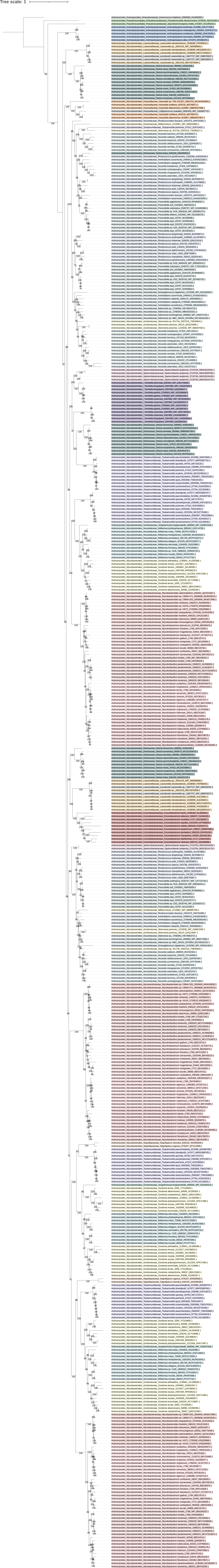

Tree scale: 1
Actinomycetes_Kineosporiales_Kineosporiaceae_Kineococcus indalonis_2696566_NAZ86385.1
Actinomycetes_Pseudonocardiales_Pseudonocardiaceae_Pseudonocardia dioxanivorans_675635_AEA22464.1
Actinomycetes_Pseudonocardiales_Pseudonocardiaceae_Saccharomonospora viridis_471857_ACU95222.1
Actinomycetes_Actinopolysporales_Actinopolysporaceae_Actinopolyspora erythraea_414996_ASU77105.1
Actinomycetes_Actinopolysporales_Actinopolysporaceae_Actinopolyspora xinjiangensis_405564_SDP93173.1
Actinomycetes_Actinopolysporales_Actinopolysporaceae_Actinopolyspora mzabensis_995066_SDK29382.1
Actinomycetes_Actinopolysporales_Actinopolysporaceae_Actinopolyspora lacussalsi_995060_SFT69929.1
Actinomycetes_Actinopolysporales_Actinopolysporaceae_Actinopolyspora alba_673379_SFD86376.1
Actinomycetes_Mycobacteriales_Lawsonellaceae_Lawsonella clevelandensis_1528099_PZP89031.1
Actinomycetes_Mycobacteriales_Lawsonellaceae_Lawsonella sp._2041415_WP_290598564.1
Actinomycetes_Mycobacteriales_Lawsonellaceae_Lawsonella clevelandensis_1528099_MEQ3835122.1
Actinomycetes_Mycobacteriales_Lawsonellaceae_Lawsonella clevelandensis_1528099_MDU7193910.1
Actinomycetes_Mycobacteriales_Lawsonellaceae_uncultured Lawsonella sp._1847727_WP_298576557.1
Actinomycetes_Mycobacteriales_Lawsonellaceae_uncultured Lawsonella sp._1847727_WP_296239527.1
Actinomycetes_Mycobacteriales_Lawsonellaceae_Lawsonella sp._2041415_MDY2979454.1
Actinomycetes_Mycobacteriales_Dietziaceae_Dietzia timorensis_499555_ANI91058.1
Actinomycetes_Mycobacteriales_Dietziaceae_Dietzia lutea_546160_AWH93630.1
Actinomycetes_Mycobacteriales_Dietziaceae_Dietzia psychralcaliphila_139021_AWH94411.1
Actinomycetes_Mycobacteriales_Dietziaceae_Dietzia natronolimnaea_161920_PAY24736.1
Actinomycetes_Mycobacteriales_Dietziaceae_Dietzia cercidiphylli_498199_MCT1514582.1
Actinomycetes_Mycobacteriales_Dietziaceae_Dietzia aerolata_595984_MBB0969296.1
Actinomycetes_Mycobacteriales_Dietziaceae_Dietzia aurantiaca_983873_MCD2264080.1
Actinomycetes_Mycobacteriales_Dietziaceae_Dietzia maris_37915_MCZ4539890.1
Actinomycetes_Mycobacteriales_Dietziaceae_Dietzia kunjamensis_498198_SMO57828.1
Actinomycetes_Mycobacteriales_Dietziaceae_Dietzia lutea_546160_AWH91121.1
Actinomycetes_Mycobacteriales_Dietziaceae_Dietzia cinnamea_321318_WVF63816.1
Actinomycetes_Mycobacteriales_Hoyosellaceae_Hoyosella sp. YIM 151337_2992742_MCW4354854.1
Actinomycetes_Mycobacteriales_Hoyosellaceae_Hoyosella subflava_443218_AEF38571.1
Actinomycetes_Mycobacteriales_Hoyosellaceae_Hoyosella altamirensis_616997_MBB3037966.1
Actinomycetes_Mycobacteriales_Hoyosellaceae_Lolliginicoccus suaedae_2605429_WP_149360773.1
Actinomycetes_Mycobacteriales_Hoyosellaceae_Hoyosella subflava_443218_AEF38570.1
Actinomycetes_Mycobacteriales_Hoyosellaceae_Hoyosella altamirensis_616997_MBB3037967.1
Actinomycetes_Mycobacteriales_Nocardiaceae_Rhodococcoides fascians_1051973_AMY53381.1
Actinomycetes_Mycobacteriales_Gordoniaceae_Millisia brevis_1219361_WP_066910066.1
Actinomycetes_Mycobacteriales_Tsukamurellaceae_Tsukamurella pulmonis_47312_SUP13431.1
Actinomycetes_Mycobacteriales_Gordoniaceae_Skermania sp. ID1734_2597516_TSD96117.1
Actinomycetes_Mycobacteriales_Nocardiaceae_Nocardia farcinica_247156_BAD56627.1
Actinomycetes_Mycobacteriales_Nocardiaceae_Nocardia wallacei_480035_BCK57020.1
Actinomycetes_Mycobacteriales_Nocardiaceae_Nocardia terpenica_455432_ATL66949.1
Actinomycetes_Mycobacteriales_Nocardiaceae_Nocardia otitidiscaviarum_1823_QDP83307.1
Actinomycetes_Mycobacteriales_Nocardiaceae_Nocardia seriolae_37332_BAW05722.1
Actinomycetes_Mycobacteriales_Nocardiaceae_Nocardia yunnanensis_2382165_AYF75615.1
Actinomycetes_Mycobacteriales_Dietziaceae_Dietzia lutea_546160_AWH90919.1
Actinomycetes_Mycobacteriales_Nocardiaceae_Rhodococcus pyridinivorans_1435356_AHD20429.1
Actinomycetes_Mycobacteriales_Nocardiaceae_Antrihabitans cavernicola_2495913_KAA0022384.1
Actinomycetes_Mycobacteriales_Nocardiaceae_Antrihabitans stalagmiti_2799499_MBJ8341648.1
Actinomycetes_Mycobacteriales_Nocardiaceae_Nocardia brasiliensis_37326_ASF08832.1
Actinomycetes_Mycobacteriales_Nocardiaceae_Nocardia cyriacigeorgica_135487_AVH24407.1
Actinomycetes_Mycobacteriales_Nocardiaceae_Nocardia mangyaensis_2213200_APE38162.1
Actinomycetes_Mycobacteriales_Nocardiaceae_Nocardia asteroides_1824_VEG34507.1
Actinomycetes_Mycobacteriales_Nocardiaceae_Rhodococcus qingshengii_334542_BCF83674.1
Actinomycetes_Mycobacteriales_Nocardiaceae_Rhodococcus erythropolis_1289591_ALU70688.1
Actinomycetes_Mycobacteriales_Nocardiaceae_Rhodococcus triatomae_300028_QNG18151.1
Actinomycetes_Mycobacteriales_Nocardiaceae_Rhodococcus jostii_132919_SEC99221.1
Actinomycetes_Mycobacteriales_Nocardiaceae_Rhodococcus opacus_543736_UDH01011.1
Actinomycetes_Mycobacteriales_Nocardiaceae_Rhodococcoides fascians_1051973_AMY54332.1
Actinomycetes_Mycobacteriales_Nocardiaceae_Antrihabitans cavernicola_2495913_KAA0023955.1
Actinomycetes_Mycobacteriales_Nocardiaceae_Prescottella agglutinans_1644129_RVW08357.1
Actinomycetes_Mycobacteriales_Nocardiaceae_Prescottella soli_1543852_XBK09154.1
Actinomycetes_Mycobacteriales_Nocardiaceae_Prescottella subtropica_2545757_WP_241665966.1
Actinomycetes_Mycobacteriales_Nocardiaceae_Prescottella sp. R16_3064529_WP_305095170.1
Actinomycetes_Mycobacteriales_Nocardiaceae_Prescottella defluvii_1323361_WP_031938378.1
Actinomycetes_Mycobacteriales_Nocardiaceae_Prescottella equi_43767_WJJ09908.1
Actinomycetes_Mycobacteriales_Nocardiaceae_Prescottella equi_43767_AVP68186.1
Actinomycetes_Mycobacteriales_Nocardiaceae_Prescottella equi_525370_EGD25233.1
Actinomycetes_Mycobacteriales_Nocardiaceae_Prescottella sp. D32_3029740_WP_337456650.1
Actinomycetes_Mycobacteriales_Nocardiaceae_Prescottella equi_43767_BCN43531.1
Actinomycetes_Mycobacteriales_Nocardiaceae_Rhodococcus qingshengii_334542_BCF80674.1
Actinomycetes_Mycobacteriales_Nocardiaceae_Rhodococcus erythropolis_1289591_ALU67997.1
Actinomycetes_Mycobacteriales_Nocardiaceae_Rhodococcus triatomae_300028_QNG21618.1
Actinomycetes_Mycobacteriales_Nocardiaceae_Rhodococcus opacus_543736_UDG97671.1
Actinomycetes_Mycobacteriales_Nocardiaceae_Rhodococcus jostii_132919_SED63925.1
Actinomycetes_Mycobacteriales_Nocardiaceae_Rhodococcus aetherivorans_191292_UYF94160.1
Actinomycetes_Mycobacteriales_Nocardiaceae_Rhodococcus ruber_1830_QRE79368.1
Actinomycetes_Mycobacteriales_Nocardiaceae_Rhodococcus coprophilus_38310_SQI33149.1
Actinomycetes_Mycobacteriales_Nocardiaceae_Rhodococcus pyridinivorans_1435356_AHD22304.1
Actinomycetes_Mycobacteriales_Nocardiaceae_Prescottella sp. R16_3064529_WP_305093415.1
Actinomycetes_Mycobacteriales_Nocardiaceae_Prescottella subtropica_2545757_WP_170312821.1
Actinomycetes_Mycobacteriales_Nocardiaceae_Prescottella soli_1543852_XBK05938.1
Actinomycetes_Mycobacteriales_Nocardiaceae_Prescottella agglutinans_1644129_RVW06900.1
Actinomycetes_Mycobacteriales_Nocardiaceae_Prescottella equi_525370_EGD23776.1
Actinomycetes_Mycobacteriales_Nocardiaceae_Prescottella sp. D32_3029740_WP_337455720.1
Actinomycetes_Mycobacteriales_Nocardiaceae_Prescottella equi_43767_BCN41920.1
Actinomycetes_Mycobacteriales_Nocardiaceae_Prescottella equi_43767_WJJ11554.1
Actinomycetes_Mycobacteriales_Nocardiaceae_Prescottella equi_43767_AVP66652.1
Actinomycetes_Mycobacteriales_Nocardiaceae_Smaragdicoccus niigatensis_1123258_WP_018159340.1
Actinomycetes_Mycobacteriales_Nocardiaceae_Antrihabitans cavernicola_2495913_KAA0024634.1
Actinomycetes_Mycobacteriales_Nocardiaceae_Antrihabitans stalactiti_2584121_NMN98591.1
Actinomycetes_Mycobacteriales_Nocardiaceae_Antrihabitans stalagmiti_2799499_MBJ8339941.1
Actinomycetes_Mycobacteriales_Nocardiaceae_Antrihabitans auranticaus_2799498_MBJ8346239.1
Actinomycetes_Mycobacteriales_Nocardiaceae_Aldersonia sp._2768362_HEY5853720.1
Actinomycetes_Mycobacteriales_Nocardiaceae_Aldersonia sp._2768362_MBD0322011.1
Actinomycetes_Mycobacteriales_Nocardiaceae_Aldersonia kunmingensis_408066_WP_245672729.1
Actinomycetes_Mycobacteriales_Nocardiaceae_Aldersonia sp. NBC_00410_2975954_MCX5042230.1
Actinomycetes_Mycobacteriales_Gordoniaceae_Skermania sp. ID1734_2597516_TSE00843.1
Actinomycetes_Mycobacteriales_Gordoniaceae_Skermania pinensis_39122_QXQ15588.1
Actinomycetes_Mycobacteriales_Gordoniaceae_Skermania pinensis_1223536_WP_066467063.1
Actinomycetes_Mycobacteriales_Nocardiaceae_Nocardia brasiliensis_37326_ASF13310.1
Actinomycetes_Mycobacteriales_Nocardiaceae_Nocardia cyriacigeorgica_135487_AVH25056.1
Actinomycetes_Mycobacteriales_Nocardiaceae_Nocardia farcinica_247156_BAD55035.1
Actinomycetes_Mycobacteriales_Nocardiaceae_Nocardia mangyaensis_2213200_APE32760.1
Actinomycetes_Mycobacteriales_Nocardiaceae_Nocardia asteroides_1824_VEG32383.1
Actinomycetes_Mycobacteriales_Nocardiaceae_Nocardia otitidiscaviarum_1823_QDP82458.1
Actinomycetes_Mycobacteriales_Nocardiaceae_Nocardia yunnanensis_2382165_AYF76547.1
Actinomycetes_Mycobacteriales_Nocardiaceae_Nocardia seriolae_37332_BAW03433.1
Actinomycetes_Mycobacteriales_Nocardiaceae_Nocardia wallacei_480035_BCK52362.1
Actinomycetes_Mycobacteriales_Nocardiaceae_Nocardia terpenica_455432_ATL64999.1
Actinomycetes_Mycobacteriales_Nocardiaceae_Nocardia yunnanensis_2382165_AYF79339.1
Actinomycetes_Mycobacteriales_Nocardiaceae_Nocardia asteroides_1824_VEG37310.1
Actinomycetes_Mycobacteriales_Speluncibacteraceae_Speluncibacter jeojiensis_2710754_MDG3014541.1
Actinomycetes_Mycobacteriales_Speluncibacteraceae_Speluncibacter jeojiensis_2710754_MDG3009790.1
Actinomycetes_Mycobacteriales_Speluncibacteraceae_Speluncibacter jeojiensis_2710754_MDG3010428.1
Actinomycetes_Mycobacteriales_Speluncibacteraceae_Speluncibacter jeojiensis_2710754_MDG3014175.1
Actinomycetes_Mycobacteriales__Tomitella biformata_630403_WP_235174828.1
Actinomycetes_Mycobacteriales__Tomitella fengzijianii_2597660_WP_233267083.1
Actinomycetes_Mycobacteriales__Tomitella fengzijianii_2597660_QDQ98947.1
Actinomycetes_Mycobacteriales__Tomitella gaofuii_2760083_WP_182348848.1
Actinomycetes_Mycobacteriales__Tomitella gaofuii_2760083_WP_235681305.1
Actinomycetes_Mycobacteriales__Tomitella cavernea_1387982_WP_307810639.1
Actinomycetes_Mycobacteriales__Tomitella cavernea_1387982_GAA4805337.1
Actinomycetes_Mycobacteriales__Tomitella gaofuii_2760083_WP_182347062.1
Actinomycetes_Mycobacteriales__Tomitella gaofuii_2760083_WP_182358765.1
Actinomycetes_Mycobacteriales__Tomitella cavernea_1387982_WP_200176035.1
Actinomycetes_Mycobacteriales__Tomitella cavernea_1387982_GAA4803967.1
Actinomycetes_Mycobacteriales__Tomitella fengzijianii_2597660_WP_143905583.1
Actinomycetes_Mycobacteriales__Tomitella fengzijianii_2597660_QDQ96166.1
Actinomycetes_Mycobacteriales_Dietziaceae_Dietzia timorensis_499555_ANI91603.1
Actinomycetes_Mycobacteriales_Dietziaceae_Dietzia aurantiaca_983873_MCD2264433.1
Actinomycetes_Mycobacteriales_Dietziaceae_Dietzia aerolata_595984_MBB0967384.1
Actinomycetes_Mycobacteriales_Dietziaceae_Dietzia psychralcaliphila_139021_AWH94763.1
Actinomycetes_Mycobacteriales_Dietziaceae_Dietzia natronolimnaea_161920_PAY22095.1
Actinomycetes_Mycobacteriales_Dietziaceae_Dietzia cercidiphylli_498199_MCT1516827.1
Actinomycetes_Mycobacteriales_Dietziaceae_Dietzia maris_37915_MCZ4541395.1
Actinomycetes_Mycobacteriales_Dietziaceae_Dietzia kunjamensis_498198_SMO50624.1
Actinomycetes_Mycobacteriales_Dietziaceae_Dietzia lutea_546160_AWH91475.1
Actinomycetes_Mycobacteriales_Dietziaceae_Dietzia cinnamea_321318_WVF64231.1
Actinomycetes_Mycobacteriales_Tsukamurellaceae_Tsukamurella paurometabola_521096_ADG78401.1
Actinomycetes_Mycobacteriales_Tsukamurellaceae_Tsukamurella strandjordii_147577_MDP0397731.1
Actinomycetes_Mycobacteriales_Tsukamurellaceae_Tsukamurella spumae_44753_NKY18133.1
Actinomycetes_Mycobacteriales_Tsukamurellaceae_Tsukamurella pseudospumae_239498_KXP12555.1
Actinomycetes_Mycobacteriales_Tsukamurellaceae_Tsukamurella pulmonis_47312_SUP21260.1
Actinomycetes_Mycobacteriales_Tsukamurellaceae_Tsukamurella ocularis_1970234_MCS3780151.1
Actinomycetes_Mycobacteriales_Tsukamurellaceae_Tsukamurella asaccharolytica_2592067_TWS20180.1
Actinomycetes_Mycobacteriales_Tsukamurellaceae_Tsukamurella sputi_2591848_TWS25100.1
Actinomycetes_Mycobacteriales_Tsukamurellaceae_Tsukamurella conjunctivitidis_2592068_TWS28743.1
Actinomycetes_Mycobacteriales_Tsukamurellaceae_Tsukamurella tyrosinosolvens_57704_AUN42954.1
Actinomycetes_Mycobacteriales_Tsukamurellaceae_Tsukamurella tyrosinosolvens_57704_KZL95496.1
Actinomycetes_Mycobacteriales_Tsukamurellaceae_Tsukamurella strandjordii_147577_MDP0399707.1
Actinomycetes_Mycobacteriales_Tsukamurellaceae_Tsukamurella paurometabola_521096_ADG80706.1
Actinomycetes_Mycobacteriales_Tsukamurellaceae_Tsukamurella spumae_44753_NKY17675.1
Actinomycetes_Mycobacteriales_Tsukamurellaceae_Tsukamurella pseudospumae_239498_KXP13973.1
Actinomycetes_Mycobacteriales_Tsukamurellaceae_Tsukamurella pulmonis_47312_SUP26050.1
Actinomycetes_Mycobacteriales_Tsukamurellaceae_Tsukamurella sputi_2591848_TWS23942.1
Actinomycetes_Mycobacteriales_Tsukamurellaceae_Tsukamurella ocularis_1970234_MCS3779188.1
Actinomycetes_Mycobacteriales_Tsukamurellaceae_Tsukamurella asaccharolytica_2592067_TWS20864.1
Actinomycetes_Mycobacteriales_Tsukamurellaceae_Tsukamurella tyrosinosolvens_57704_AUN42617.1
Actinomycetes_Mycobacteriales_Tsukamurellaceae_Tsukamurella tyrosinosolvens_57704_KZL95029.1
Actinomycetes_Mycobacteriales_Gordoniaceae_Jongsikchunia kroppenstedtii_468556_WP_245557035.1
Actinomycetes_Mycobacteriales_Nocardiaceae_Williamsia phyllosphaerae_885042_GGF14796.1
Actinomycetes_Mycobacteriales_Nocardiaceae_Williamsia maris_72806_MCP2176282.1
Actinomycetes_Mycobacteriales_Nocardiaceae_Williamsia herbipolensis_1603258_WUM18342.1
Actinomycetes_Mycobacteriales_Nocardiaceae_Williamsia serinedens_391736_MCP2159731.1
Actinomycetes_Mycobacteriales_Nocardiaceae_Williamsia deligens_321325_MCP2193977.1
Actinomycetes_Mycobacteriales_Nocardiaceae_Williamsia sterculiae_1344003_SIS22089.1
Actinomycetes_Mycobacteriales_Nocardiaceae_Williamsia limnetica_882452_PYE18466.1
Actinomycetes_Mycobacteriales_Nocardiaceae_Williamsia sp. 1135_1889262_ORM34752.1
Actinomycetes_Mycobacteriales_Nocardiaceae_Williamsia muralis_85044_RKR97687.1
Actinomycetes_Mycobacteriales_Nocardiaceae_Williamsia muralis_85044_PVY27743.1
Actinomycetes_Mycobacteriales_Gordoniaceae_Gordonia phthalatica_1136941_ALG83386.1
Actinomycetes_Mycobacteriales_Gordoniaceae_Gordonia hirsuta_1121927_GAC58021.1
Actinomycetes_Mycobacteriales_Gordoniaceae_Gordonia iterans_1004901_AVL99285.1
Actinomycetes_Mycobacteriales_Gordoniaceae_Gordonia oryzae_2487349_RPA59519.1
Actinomycetes_Mycobacteriales_Gordoniaceae_Gordonia polyisoprenivorans_1112204_AFA71501.1
Actinomycetes_Mycobacteriales_Gordoniaceae_Gordonia insulae_2420509_AZG46832.1
Actinomycetes_Mycobacteriales_Gordoniaceae_Gordonia bronchialis_526226_ACY19590.1
Actinomycetes_Mycobacteriales_Gordoniaceae_Gordonia terrae_2055_VTS19070.1
Actinomycetes_Mycobacteriales_Gordoniaceae_Gordonia rubripertincta_36822_QMU21963.1
Actinomycetes_Mycobacteriales_Gordoniaceae_Gordonia alkanivorans_84096_AZZ80295.1
Actinomycetes_Mycobacteriales_Mycobacteriaceae_Mycobacteroides salmoniphilum_404941_QCH21937.1
Actinomycetes_Mycobacteriales_Mycobacteriaceae_Mycobacteroides sp. CBMA 271_2606608_MUM23524.1
Actinomycetes_Mycobacteriales_Mycobacteriaceae_Mycobacteroides sp. CBMA 326_1904945_MUM17995.1
Actinomycetes_Mycobacteriales_Mycobacteriaceae_Mycobacteroides chelonae_1460372_ANA96456.1
Actinomycetes_Mycobacteriales_Mycobacteriaceae_Mycobacteroides sp. HXVII_1720576_KRQ59460.1
Actinomycetes_Mycobacteriales_Mycobacteriaceae_Mycobacteroides sp. H072_1720568_KRQ29984.1
Actinomycetes_Mycobacteriales_Mycobacteriaceae_Mycobacteroides saopaulense_1578165_ALR10255.1
Actinomycetes_Mycobacteriales_Mycobacteriaceae_Mycobacteroides franklinii_948102_OHU21046.1
Actinomycetes_Mycobacteriales_Mycobacteriaceae_Mycobacteroides abscessus_36809_QAB11100.1
Actinomycetes_Mycobacteriales_Mycobacteriaceae_Mycobacteroides immunogenum_83262_AMT69185.1
Actinomycetes_Mycobacteriales_Mycobacteriaceae_Mycolicibacterium phocaicum_319706_BBZ56979.1
Actinomycetes_Mycobacteriales_Mycobacteriaceae_Mycolicibacterium fortuitum_1766_WAY19265.1
Actinomycetes_Mycobacteriales_Mycobacteriaceae_Mycolicibacterium mageritense_53462_BBX33567.1
Actinomycetes_Mycobacteriales_Mycobacteriaceae_Mycolicibacterium hassiacum_1122247_VCT92772.1
Actinomycetes_Mycobacteriales_Mycobacteriaceae_Mycolicibacterium gadium_1794_BBZ19714.1
Actinomycetes_Mycobacteriales_Mycobacteriaceae_Mycolicibacterium smegmatis_1772_QKU05094.1
Actinomycetes_Mycobacteriales_Mycobacteriaceae_Mycolicibacterium vanbaalenii_350058_ABM16395.1
Actinomycetes_Mycobacteriales_Mycobacteriaceae_Mycolicibacterium duvalii_39688_BBX19735.1
Actinomycetes_Mycobacteriales_Mycobacteriaceae_Mycolicibacterium confluentis_28047_BBZ36696.1
Actinomycetes_Mycobacteriales_Mycobacteriaceae_Mycolicibacterium sarraceniae_1534348_BBY58214.1
Actinomycetes_Mycobacteriales_Mycobacteriaceae_Mycolicibacillus trivialis_1798_WP_085109231.1
Actinomycetes_Mycobacteriales_Mycobacteriaceae_Mycolicibacillus trivialis_1798_ORX06649.1
Actinomycetes_Mycobacteriales_Mycobacteriaceae_Mycolicibacillus parakoreensis_1069221_HLR99301.1
Actinomycetes_Mycobacteriales_Mycobacteriaceae_Mycolicibacillus parakoreensis_1069221_ULN53017.1
Actinomycetes_Mycobacteriales_Mycobacteriaceae_Mycolicibacillus parakoreensis_1069221_MCV7314670.1
Actinomycetes_Mycobacteriales_Mycobacteriaceae_Mycolicibacillus koreensis_1069220_MCV7249610.1
Actinomycetes_Mycobacteriales_Mycobacteriaceae_Mycolicibacillus koreensis_1069220_OSC33533.1
Actinomycetes_Mycobacteriales_Mycobacteriaceae_Mycolicibacillus koreensis_1069220_BBY56049.1
Actinomycetes_Mycobacteriales_Mycobacteriaceae_Mycolicibacter acidiphilus_2835306_MBS9535975.1
Actinomycetes_Mycobacteriales_Mycobacteriaceae_Mycolicibacter longobardus_1108812_ORW10429.1
Actinomycetes_Mycobacteriales_Mycobacteriaceae_Mycolicibacter terrae_1788_SNV94844.1
Actinomycetes_Mycobacteriales_Mycobacteriaceae_Mycolicibacter senuensis_386913_GFG71234.1
Actinomycetes_Mycobacteriales_Mycobacteriaceae_Mycolicibacter sinensis_875328_AEF38102.1
Actinomycetes_Mycobacteriales_Mycobacteriaceae_Mycolicibacter algericus_1288388_GFG87107.1
Actinomycetes_Mycobacteriales_Mycobacteriaceae_Mycolicibacter minnesotensis_1118379_BBY33485.1
Actinomycetes_Mycobacteriales_Mycobacteriaceae_Mycolicibacter arupensis_342002_OQZ96259.1
Actinomycetes_Mycobacteriales_Mycobacteriaceae_Mycolicibacter virginiensis_1795032_ULP50068.1
Actinomycetes_Mycobacteriales_Mycobacteriaceae_Mycolicibacter hiberniae_29314_BBZ25268.1
Actinomycetes_Mycobacteriales_Mycobacteriaceae_Mycobacterium branderi_43348_BBZ11520.1
Actinomycetes_Mycobacteriales_Mycobacteriaceae_Mycobacterium basiliense_2094119_VDM91176.1
Actinomycetes_Mycobacteriales_Mycobacteriaceae_Mycobacterium marinum_1131442_CDM79363.1
Actinomycetes_Mycobacteriales_Mycobacteriaceae_Mycobacterium kubicae_120959_QNI09074.1
Actinomycetes_Mycobacteriales_Mycobacteriaceae_Mycobacterium tuberculosis_83332_CCP46622.1
Actinomycetes_Mycobacteriales_Mycobacteriaceae_Mycobacterium leprae_1769_AWV47106.1
Actinomycetes_Mycobacteriales_Mycobacteriaceae_Mycobacterium florentinum_292462_BBX79879.1
Actinomycetes_Mycobacteriales_Mycobacteriaceae_Mycobacterium seoulense_386911_BBY03291.1
Actinomycetes_Mycobacteriales_Mycobacteriaceae_Mycobacterium conspicuum_44010_BBZ42241.1
Actinomycetes_Mycobacteriales_Mycobacteriaceae_Mycobacterium paraintracellulare_1138383_BCO82061.1
Actinomycetes_Mycobacteriales_Dietziaceae_Dietzia timorensis_499555_ANI91056.1
Actinomycetes_Mycobacteriales_Dietziaceae_Dietzia aurantiaca_983873_MCD2264079.1
Actinomycetes_Mycobacteriales_Dietziaceae_Dietzia aerolata_595984_MBB0969295.1
Actinomycetes_Mycobacteriales_Dietziaceae_Dietzia natronolimnaea_161920_PAY24618.1
Actinomycetes_Mycobacteriales_Dietziaceae_Dietzia psychralcaliphila_139021_AWH94410.1
Actinomycetes_Mycobacteriales_Dietziaceae_Dietzia cercidiphylli_498199_MCT1514581.1
Actinomycetes_Mycobacteriales_Dietziaceae_Dietzia maris_37915_MCZ4539891.1
Actinomycetes_Mycobacteriales_Dietziaceae_Dietzia kunjamensis_498198_SMO57838.1
Actinomycetes_Mycobacteriales_Dietziaceae_Dietzia cinnamea_321318_WVF63815.1
Actinomycetes_Mycobacteriales_Dietziaceae_Dietzia lutea_546160_AWH91120.1
Actinomycetes_Mycobacteriales_Lawsonellaceae_Lawsonella sp._2041415_WP_290598566.1
Actinomycetes_Mycobacteriales_Lawsonellaceae_Lawsonella clevelandensis_1528099_PZP89030.1
Actinomycetes_Mycobacteriales_Lawsonellaceae_uncultured Lawsonella sp._1847727_WP_296239781.1
Actinomycetes_Mycobacteriales_Lawsonellaceae_Lawsonella sp._2041415_MDY2979296.1
Actinomycetes_Mycobacteriales_Lawsonellaceae_uncultured Lawsonella sp._1847727_WP_298576577.1
Actinomycetes_Mycobacteriales_Lawsonellaceae_Lawsonella clevelandensis_1528099_ALE19641.1
Actinomycetes_Mycobacteriales_Lawsonellaceae_Lawsonella clevelandensis_1528099_ALE34620.1
Actinomycetes_Mycobacteriales_Lawsonellaceae_Lawsonella clevelandensis_1528099_MDU7193070.1
Actinomycetes_Mycobacteriales_Lawsonellaceae_Lawsonella clevelandensis_1528099_VHO00484.1
Actinomycetes_Mycobacteriales_Lawsonellaceae_Lawsonella clevelandensis_1528099_MEQ3835151.1
Actinomycetes_Mycobacteriales_Corynebacteriaceae_Corynebacterium lactis_1408189_ALA66464.1
Actinomycetes_Mycobacteriales_Corynebacteriaceae_Corynebacterium jeikeium_306537_CAI36235.1
Actinomycetes_Mycobacteriales_Corynebacteriaceae_Corynebacterium variabile_1727_GEC86907.1
Actinomycetes_Mycobacteriales_Corynebacteriaceae_Corynebacterium aquilae_1431546_APT83803.1
Actinomycetes_Mycobacteriales_Corynebacteriaceae_Corynebacterium otitidis_883169_EJZ81371.1
Actinomycetes_Mycobacteriales_Corynebacteriaceae_Corynebacterium glutamicum_196627_BAB97580.1
Actinomycetes_Mycobacteriales_Corynebacteriaceae_Corynebacterium genitalium_585529_EFK55234.1
Actinomycetes_Mycobacteriales_Corynebacteriaceae_Corynebacterium macginleyi_38290_QRJ60138.1
Actinomycetes_Mycobacteriales_Corynebacteriaceae_Corynebacterium diphtheriae_1717_UJM21948.1
Actinomycetes_Mycobacteriales_Corynebacteriaceae_Corynebacterium ulcerans_945711_AEG80688.1
Actinomycetes_Mycobacteriales_Speluncibacteraceae_Speluncibacter jeojiensis_2710754_MDG3010429.1
Actinomycetes_Mycobacteriales_Speluncibacteraceae_Speluncibacter jeojiensis_2710754_MDG3014176.1
Actinomycetes_Mycobacteriales_Nocardiaceae_Rhodococcus erythropolis_1289591_ALU67998.1
Actinomycetes_Mycobacteriales_Nocardiaceae_Rhodococcus qingshengii_334542_BCF80673.1
Actinomycetes_Mycobacteriales_Nocardiaceae_Rhodococcus triatomae_300028_QNG20921.1
Actinomycetes_Mycobacteriales_Nocardiaceae_Rhodococcus jostii_132919_SED63962.1
Actinomycetes_Mycobacteriales_Nocardiaceae_Rhodococcus opacus_543736_UDG97670.1
Actinomycetes_Mycobacteriales_Nocardiaceae_Rhodococcus pyridinivorans_1435356_AHD22303.1
Actinomycetes_Mycobacteriales_Nocardiaceae_Rhodococcus coprophilus_38310_SQI33150.1
Actinomycetes_Mycobacteriales_Nocardiaceae_Rhodococcus aetherivorans_191292_UYF94161.1
Actinomycetes_Mycobacteriales_Nocardiaceae_Rhodococcus ruber_1830_QRE79367.1
Actinomycetes_Mycobacteriales_Nocardiaceae_Prescottella subtropica_2545757_WP_137722740.1
Actinomycetes_Mycobacteriales_Nocardiaceae_Prescottella sp. R16_3064529_WP_305093414.1
Actinomycetes_Mycobacteriales_Nocardiaceae_Prescottella soli_1543852_XBK05939.1
Actinomycetes_Mycobacteriales_Nocardiaceae_Prescottella agglutinans_1644129_RVW06901.1
Actinomycetes_Mycobacteriales_Nocardiaceae_Prescottella equi_43767_AVP66651.1
Actinomycetes_Mycobacteriales_Nocardiaceae_Prescottella equi_43767_BCN41919.1
Actinomycetes_Mycobacteriales_Nocardiaceae_Prescottella equi_525370_EGD23777.1
Actinomycetes_Mycobacteriales_Nocardiaceae_Prescottella sp. D32_3029740_WP_022593372.1
Actinomycetes_Mycobacteriales_Nocardiaceae_Prescottella equi_43767_WJJ11555.1
Actinomycetes_Mycobacteriales_Gordoniaceae_Millisia brevis_1219361_WP_066905706.1
Actinomycetes_Mycobacteriales_Nocardiaceae_Rhodococcoides fascians_1051973_AMY53380.1
Actinomycetes_Mycobacteriales_Nocardiaceae_Antrihabitans cavernicola_2495913_KAA0024635.1
Actinomycetes_Mycobacteriales_Nocardiaceae_Antrihabitans auranticaus_2799498_MBJ8346240.1
Actinomycetes_Mycobacteriales_Nocardiaceae_Antrihabitans stalagmiti_2799499_MBJ8339940.1
Actinomycetes_Mycobacteriales_Nocardiaceae_Antrihabitans stalactiti_2584121_NMN98592.1
Actinomycetes_Mycobacteriales_Gordoniaceae_Skermania pinensis_1223536_WP_246601000.1
Actinomycetes_Mycobacteriales_Gordoniaceae_Skermania pinensis_39122_QXQ14067.1
Actinomycetes_Mycobacteriales_Nocardiaceae_Aldersonia sp._2768362_HEY5853721.1
Actinomycetes_Mycobacteriales_Nocardiaceae_Aldersonia kunmingensis_408066_WP_068272585.1
Actinomycetes_Mycobacteriales_Nocardiaceae_Aldersonia sp. NBC_00410_2975954_MCX5042231.1
Actinomycetes_Mycobacteriales_Nocardiaceae_Smaragdicoccus niigatensis_1123258_WP_245541463.1
Actinomycetes_Mycobacteriales_Gordoniaceae_Skermania sp. ID1734_2597516_TSE00844.1
Actinomycetes_Mycobacteriales_Nocardiaceae_Nocardia wallacei_480035_BCK52361.1
Actinomycetes_Mycobacteriales_Nocardiaceae_Nocardia terpenica_455432_ATL64998.1
Actinomycetes_Mycobacteriales_Nocardiaceae_Nocardia otitidiscaviarum_1823_QDP82459.1
Actinomycetes_Mycobacteriales_Nocardiaceae_Nocardia yunnanensis_2382165_AYF76548.1
Actinomycetes_Mycobacteriales_Nocardiaceae_Nocardia seriolae_37332_BAW03432.1
Actinomycetes_Mycobacteriales_Nocardiaceae_Nocardia mangyaensis_2213200_APE32759.1
Actinomycetes_Mycobacteriales_Nocardiaceae_Nocardia asteroides_1824_VEG32379.1
Actinomycetes_Mycobacteriales_Nocardiaceae_Nocardia brasiliensis_37326_ASF10673.1
Actinomycetes_Mycobacteriales_Nocardiaceae_Nocardia farcinica_247156_BAD55034.1
Actinomycetes_Mycobacteriales_Nocardiaceae_Nocardia cyriacigeorgica_135487_AVH21369.1
Actinomycetes_Mycobacteriales_Mycobacteriaceae_Mycobacteroides sp. CBMA 326_1904945_MUM18000.1
Actinomycetes_Mycobacteriales_Mycobacteriaceae_Mycobacteroides sp. CBMA 271_2606608_MUM23519.1
Actinomycetes_Mycobacteriales_Mycobacteriaceae_Mycobacteroides salmoniphilum_404941_QCH21933.1
Actinomycetes_Mycobacteriales_Mycobacteriaceae_Mycobacteroides sp. H072_1720568_KRQ29987.1
Actinomycetes_Mycobacteriales_Mycobacteriaceae_Mycobacteroides chelonae_1460372_ANA96453.1
Actinomycetes_Mycobacteriales_Mycobacteriaceae_Mycobacteroides sp. HXVII_1720576_KRQ59457.1
Actinomycetes_Mycobacteriales_Mycobacteriaceae_Mycobacteroides saopaulense_1578165_ALR10252.1
Actinomycetes_Mycobacteriales_Mycobacteriaceae_Mycobacteroides franklinii_948102_OHU21050.1
Actinomycetes_Mycobacteriales_Mycobacteriaceae_Mycobacteroides immunogenum_83262_AMT69183.1
Actinomycetes_Mycobacteriales_Mycobacteriaceae_Mycobacteroides abscessus_36809_QAB11096.1
Actinomycetes_Mycobacteriales_Mycobacteriaceae_Mycolicibacillus trivialis_1798_WP_272937745.1
Actinomycetes_Mycobacteriales_Mycobacteriaceae_Mycolicibacillus trivialis_1798_ORX06651.1
Actinomycetes_Mycobacteriales_Mycobacteriaceae_Mycolicibacillus koreensis_1069220_MCV7249608.1
Actinomycetes_Mycobacteriales_Mycobacteriaceae_Mycolicibacillus koreensis_1069220_OSC33534.1
Actinomycetes_Mycobacteriales_Mycobacteriaceae_Mycolicibacillus koreensis_1069220_BBY56047.1
Actinomycetes_Mycobacteriales_Mycobacteriaceae_Mycolicibacillus parakoreensis_1069221_HLR99299.1
Actinomycetes_Mycobacteriales_Mycobacteriaceae_Mycolicibacillus parakoreensis_1069221_ULN53015.1
Actinomycetes_Mycobacteriales_Mycobacteriaceae_Mycolicibacillus parakoreensis_1069221_MCV7314672.1
Actinomycetes_Mycobacteriales_Mycobacteriaceae_Mycolicibacterium gadium_1794_BBZ19716.1
Actinomycetes_Mycobacteriales_Mycobacteriaceae_Mycolicibacterium hassiacum_1122247_VCT92770.1
Actinomycetes_Mycobacteriales_Mycobacteriaceae_Mycolicibacterium phocaicum_319706_BBZ56975.1
Actinomycetes_Mycobacteriales_Mycobacteriaceae_Mycolicibacterium fortuitum_1766_WAY19267.1
Actinomycetes_Mycobacteriales_Mycobacteriaceae_Mycolicibacterium sarraceniae_1534348_BBY58216.1
Actinomycetes_Mycobacteriales_Mycobacteriaceae_Mycolicibacterium confluentis_28047_BBZ36694.1
Actinomycetes_Mycobacteriales_Mycobacteriaceae_Mycolicibacterium mageritense_53462_BBX33032.1
Actinomycetes_Mycobacteriales_Mycobacteriaceae_Mycolicibacterium mageritense_53462_BBX33565.1
Actinomycetes_Mycobacteriales_Mycobacteriaceae_Mycolicibacterium smegmatis_1772_QKU06901.1
Actinomycetes_Mycobacteriales_Mycobacteriaceae_Mycolicibacterium duvalii_39688_BBX19733.1
Actinomycetes_Mycobacteriales_Mycobacteriaceae_Mycolicibacterium vanbaalenii_350058_ABM16397.1
Actinomycetes_Mycobacteriales_Mycobacteriaceae_Mycolicibacter acidiphilus_2835306_MBS9535971.1
Actinomycetes_Mycobacteriales_Mycobacteriaceae_Mycolicibacter terrae_1788_SNV94863.1
Actinomycetes_Mycobacteriales_Mycobacteriaceae_Mycolicibacter algericus_1288388_GFG87111.1
Actinomycetes_Mycobacteriales_Mycobacteriaceae_Mycolicibacter senuensis_386913_GFG71239.1
Actinomycetes_Mycobacteriales_Mycobacteriaceae_Mycolicibacter sinensis_875328_AEF38105.1
Actinomycetes_Mycobacteriales_Mycobacteriaceae_Mycolicibacter longobardus_1108812_ORW10432.1
Actinomycetes_Mycobacteriales_Mycobacteriaceae_Mycolicibacter hiberniae_29314_BBZ25265.1
Actinomycetes_Mycobacteriales_Mycobacteriaceae_Mycolicibacter virginiensis_1795032_ULP47438.1
Actinomycetes_Mycobacteriales_Mycobacteriaceae_Mycolicibacter minnesotensis_1118379_BBY33489.1
Actinomycetes_Mycobacteriales_Mycobacteriaceae_Mycolicibacter arupensis_342002_OQZ96256.1
Actinomycetes_Mycobacteriales_Mycobacteriaceae_Mycobacterium branderi_43348_BBZ11511.1
Actinomycetes_Mycobacteriales_Mycobacteriaceae_Mycobacterium leprae_1769_AWV47103.1
Actinomycetes_Mycobacteriales_Mycobacteriaceae_Mycobacterium tuberculosis_83332_CCP46624.1
Actinomycetes_Mycobacteriales_Mycobacteriaceae_Mycobacterium kubicae_120959_QNI09076.1
Actinomycetes_Mycobacteriales_Mycobacteriaceae_Mycobacterium basiliense_2094119_VDM91179.1
Actinomycetes_Mycobacteriales_Mycobacteriaceae_Mycobacterium marinum_1131442_CDM79365.1
Actinomycetes_Mycobacteriales_Mycobacteriaceae_Mycobacterium paraintracellulare_1138383_BCO82056.1
Actinomycetes_Mycobacteriales_Mycobacteriaceae_Mycobacterium conspicuum_44010_BBZ42235.1
Actinomycetes_Mycobacteriales_Mycobacteriaceae_Mycobacterium florentinum_292462_BBX79870.1
Actinomycetes_Mycobacteriales_Mycobacteriaceae_Mycobacterium seoulense_386911_BBY03296.1
Actinomycetes_Mycobacteriales_Segniliparaceae_Segniliparus rotundus_640132_ADG99209.1
Actinomycetes_Mycobacteriales_Segniliparaceae_Segniliparus rugosus_679197_EFV12006.2
Actinomycetes_Mycobacteriales_Tsukamurellaceae_Tsukamurella paurometabola_521096_ADG80708.1
Actinomycetes_Mycobacteriales_Tsukamurellaceae_Tsukamurella strandjordii_147577_MDP0399705.1
Actinomycetes_Mycobacteriales_Tsukamurellaceae_Tsukamurella spumae_44753_NKY17673.1
Actinomycetes_Mycobacteriales_Tsukamurellaceae_Tsukamurella pseudospumae_239498_KXP13971.1
Actinomycetes_Mycobacteriales_Tsukamurellaceae_Tsukamurella pulmonis_47312_SUP26056.1
Actinomycetes_Mycobacteriales_Tsukamurellaceae_Tsukamurella sputi_2591848_TWS23941.1
Actinomycetes_Mycobacteriales_Tsukamurellaceae_Tsukamurella conjunctivitidis_2592068_TWS27587.1
Actinomycetes_Mycobacteriales_Tsukamurellaceae_Tsukamurella ocularis_1970234_MCS3779190.1
Actinomycetes_Mycobacteriales_Tsukamurellaceae_Tsukamurella asaccharolytica_2592067_TWS20865.1
Actinomycetes_Mycobacteriales_Tsukamurellaceae_Tsukamurella tyrosinosolvens_57704_AUN42619.1
Actinomycetes_Mycobacteriales_Tsukamurellaceae_Tsukamurella tyrosinosolvens_57704_KZL95031.1
Actinomycetes_Mycobacteriales_Gordoniaceae_Jongsikchunia kroppenstedtii_468556_WP_018180410.1
Actinomycetes_Mycobacteriales_Gordoniaceae_Gordonia terrae_2055_VTS18949.1
Actinomycetes_Mycobacteriales_Gordoniaceae_Gordonia alkanivorans_84096_AZZ80301.1
Actinomycetes_Mycobacteriales_Gordoniaceae_Gordonia rubripertincta_36822_QMU21959.1
Actinomycetes_Mycobacteriales_Gordoniaceae_Gordonia phthalatica_1136941_ALG84936.1
Actinomycetes_Mycobacteriales_Gordoniaceae_Gordonia polyisoprenivorans_1112204_AFA71498.1
Actinomycetes_Mycobacteriales_Gordoniaceae_Gordonia oryzae_2487349_RPA59518.1
Actinomycetes_Mycobacteriales_Gordoniaceae_Gordonia insulae_2420509_AZG46833.1
Actinomycetes_Mycobacteriales_Gordoniaceae_Gordonia bronchialis_526226_ACY19589.1
Actinomycetes_Mycobacteriales_Nocardiaceae_Williamsia sterculiae_1344003_SIS22084.1
Actinomycetes_Mycobacteriales_Nocardiaceae_Williamsia phyllosphaerae_885042_GGF14813.1
Actinomycetes_Mycobacteriales_Nocardiaceae_Williamsia maris_72806_MCP2176280.1
Actinomycetes_Mycobacteriales_Nocardiaceae_Williamsia herbipolensis_1603258_WUM22368.1
Actinomycetes_Mycobacteriales_Nocardiaceae_Williamsia deligens_321325_MCP2193975.1
Actinomycetes_Mycobacteriales_Nocardiaceae_Williamsia serinedens_391736_MCP2159733.1
Actinomycetes_Mycobacteriales_Nocardiaceae_Williamsia sp. 1135_1889262_ORM34754.1
Actinomycetes_Mycobacteriales_Nocardiaceae_Williamsia limnetica_882452_PYE18468.1
Actinomycetes_Mycobacteriales_Nocardiaceae_Williamsia muralis_85044_RKR97689.1
Actinomycetes_Mycobacteriales_Nocardiaceae_Williamsia muralis_85044_PVY27741.1
Actinomycetes_Mycobacteriales_Gordoniaceae_Gordonia phthalatica_1136941_ALG86499.1
Actinomycetes_Mycobacteriales_Gordoniaceae_Gordonia hirsuta_1121927_GAC58023.1
Actinomycetes_Mycobacteriales_Gordoniaceae_Gordonia iterans_1004901_AVL99284.1
Actinomycetes_Mycobacteriales_Gordoniaceae_Gordonia insulae_2420509_AZG46836.1
Actinomycetes_Mycobacteriales_Gordoniaceae_Gordonia oryzae_2487349_RPA59561.1
Actinomycetes_Mycobacteriales_Gordoniaceae_Gordonia polyisoprenivorans_1112204_AFA71495.1
Actinomycetes_Mycobacteriales_Gordoniaceae_Gordonia bronchialis_526226_ACY19586.1
Actinomycetes_Mycobacteriales_Gordoniaceae_Gordonia terrae_2055_VTS19018.1
Actinomycetes_Mycobacteriales_Gordoniaceae_Gordonia rubripertincta_36822_QMU21962.1
Actinomycetes_Mycobacteriales_Gordoniaceae_Gordonia alkanivorans_84096_AZZ80297.1
Actinomycetes_Mycobacteriales_Segniliparaceae_Segniliparus rugosus_679197_ERG69382.1
Actinomycetes_Mycobacteriales_Segniliparaceae_Segniliparus rotundus_640132_ADG99208.1
Actinomycetes_Mycobacteriales_Tsukamurellaceae_Tsukamurella paurometabola_521096_ADG80707.1
Actinomycetes_Mycobacteriales_Tsukamurellaceae_Tsukamurella strandjordii_147577_MDP0399706.1
Actinomycetes_Mycobacteriales_Tsukamurellaceae_Tsukamurella pseudospumae_239498_KXP13972.1
Actinomycetes_Mycobacteriales_Tsukamurellaceae_Tsukamurella spumae_44753_NKY17674.1
Actinomycetes_Mycobacteriales_Tsukamurellaceae_Tsukamurella pulmonis_47312_SUP26053.1
Actinomycetes_Mycobacteriales_Tsukamurellaceae_Tsukamurella sputi_2591848_TWS24457.1
Actinomycetes_Mycobacteriales_Tsukamurellaceae_Tsukamurella conjunctivitidis_2592068_TWS27625.1
Actinomycetes_Mycobacteriales_Tsukamurellaceae_Tsukamurella ocularis_1970234_MCS3779189.1
Actinomycetes_Mycobacteriales_Tsukamurellaceae_Tsukamurella asaccharolytica_2592067_TWS20989.1
Actinomycetes_Mycobacteriales_Tsukamurellaceae_Tsukamurella tyrosinosolvens_57704_AUN42618.1
Actinomycetes_Mycobacteriales_Tsukamurellaceae_Tsukamurella tyrosinosolvens_57704_KZL95030.1
Actinomycetes_Mycobacteriales_Gordoniaceae_Gordonia terrae_2055_VTS18965.1
Actinomycetes_Mycobacteriales_Gordoniaceae_Gordonia alkanivorans_84096_AZZ80300.1
Actinomycetes_Mycobacteriales_Gordoniaceae_Gordonia rubripertincta_36822_QMU23195.1
Actinomycetes_Mycobacteriales_Gordoniaceae_Gordonia phthalatica_1136941_ALG84935.1
Actinomycetes_Mycobacteriales_Gordoniaceae_Gordonia bronchialis_526226_ACY19588.1
Actinomycetes_Mycobacteriales_Gordoniaceae_Gordonia insulae_2420509_AZG46834.1
Actinomycetes_Mycobacteriales_Gordoniaceae_Gordonia oryzae_2487349_RPA59517.1
Actinomycetes_Mycobacteriales_Gordoniaceae_Gordonia polyisoprenivorans_1112204_AFA71497.1
Actinomycetes_Mycobacteriales_Gordoniaceae_Jongsikchunia kroppenstedtii_468556_WP_245557036.1
Actinomycetes_Mycobacteriales_Nocardiaceae_Williamsia sterculiae_1344003_SIS22086.1
Actinomycetes_Mycobacteriales_Nocardiaceae_Williamsia phyllosphaerae_885042_GGF14803.1
Actinomycetes_Mycobacteriales_Nocardiaceae_Williamsia maris_72806_MCP2176281.1
Actinomycetes_Mycobacteriales_Nocardiaceae_Williamsia herbipolensis_1603258_WUM18343.1
Actinomycetes_Mycobacteriales_Nocardiaceae_Williamsia serinedens_391736_MCP2159732.1
Actinomycetes_Mycobacteriales_Nocardiaceae_Williamsia deligens_321325_MCP2193976.1
Actinomycetes_Mycobacteriales_Nocardiaceae_Williamsia sp. 1135_1889262_ORM34753.1
Actinomycetes_Mycobacteriales_Nocardiaceae_Williamsia limnetica_882452_PYE18467.1
Actinomycetes_Mycobacteriales_Nocardiaceae_Williamsia muralis_85044_RKR97688.1
Actinomycetes_Mycobacteriales_Nocardiaceae_Williamsia muralis_85044_PVY27742.1
Actinomycetes_Mycobacteriales_Gordoniaceae_Gordonia phthalatica_1136941_ALG86500.1
Actinomycetes_Mycobacteriales_Gordoniaceae_Gordonia iterans_1004901_AVM01947.1
Actinomycetes_Mycobacteriales_Gordoniaceae_Gordonia hirsuta_1121927_GAC58022.1
Actinomycetes_Mycobacteriales_Gordoniaceae_Gordonia oryzae_2487349_RPA59515.1
Actinomycetes_Mycobacteriales_Gordoniaceae_Gordonia polyisoprenivorans_1112204_AFA71496.1
Actinomycetes_Mycobacteriales_Gordoniaceae_Gordonia insulae_2420509_AZG46835.1
Actinomycetes_Mycobacteriales_Gordoniaceae_Gordonia bronchialis_526226_ACY19587.1
Actinomycetes_Mycobacteriales_Gordoniaceae_Gordonia terrae_2055_VTS19036.1
Actinomycetes_Mycobacteriales_Gordoniaceae_Gordonia alkanivorans_84096_AZZ80296.1
Actinomycetes_Mycobacteriales_Gordoniaceae_Gordonia rubripertincta_36822_QMU23196.1
Actinomycetes_Mycobacteriales_Mycobacteriaceae_Mycobacteroides sp. CBMA 326_1904945_MUM17999.1
Actinomycetes_Mycobacteriales_Mycobacteriaceae_Mycobacteroides sp. CBMA 271_2606608_MUM23520.1
Actinomycetes_Mycobacteriales_Mycobacteriaceae_Mycobacteroides saopaulense_1578165_ALR10253.1
Actinomycetes_Mycobacteriales_Mycobacteriaceae_Mycobacteroides franklinii_948102_OHU21049.1
Actinomycetes_Mycobacteriales_Mycobacteriaceae_Mycobacteroides abscessus_36809_QAB11097.1
Actinomycetes_Mycobacteriales_Mycobacteriaceae_Mycobacteroides immunogenum_83262_AMT73448.1
Actinomycetes_Mycobacteriales_Mycobacteriaceae_Mycobacteroides salmoniphilum_404941_QCH21934.1
Actinomycetes_Mycobacteriales_Mycobacteriaceae_Mycobacteroides chelonae_1460372_ANA96454.1
Actinomycetes_Mycobacteriales_Mycobacteriaceae_Mycobacteroides sp. H072_1720568_KRQ29986.1
Actinomycetes_Mycobacteriales_Mycobacteriaceae_Mycobacteroides sp. HXVII_1720576_KRQ59458.1
Actinomycetes_Mycobacteriales_Mycobacteriaceae_Mycolicibacter acidiphilus_2835306_MBS9535972.1
Actinomycetes_Mycobacteriales_Mycobacteriaceae_Mycolicibacter longobardus_1108812_ORW10431.1
Actinomycetes_Mycobacteriales_Mycobacteriaceae_Mycolicibacter hiberniae_29314_BBZ25266.1
Actinomycetes_Mycobacteriales_Mycobacteriaceae_Mycolicibacter minnesotensis_1118379_BBY33488.1
Actinomycetes_Mycobacteriales_Mycobacteriaceae_Mycolicibacter arupensis_342002_OQZ96257.1
Actinomycetes_Mycobacteriales_Mycobacteriaceae_Mycolicibacter virginiensis_1795032_ULP47437.1
Actinomycetes_Mycobacteriales_Mycobacteriaceae_Mycolicibacter terrae_1788_SNV94857.1
Actinomycetes_Mycobacteriales_Mycobacteriaceae_Mycolicibacter senuensis_386913_GFG71238.1
Actinomycetes_Mycobacteriales_Mycobacteriaceae_Mycolicibacter sinensis_875328_AEF38104.1
Actinomycetes_Mycobacteriales_Mycobacteriaceae_Mycolicibacter algericus_1288388_GFG87110.1
Actinomycetes_Mycobacteriales_Mycobacteriaceae_Mycolicibacterium confluentis_28047_BBZ36695.1
Actinomycetes_Mycobacteriales_Mycobacteriaceae_Mycolicibacterium sarraceniae_1534348_BBY58215.1
Actinomycetes_Mycobacteriales_Mycobacteriaceae_Mycolicibacterium phocaicum_319706_BBZ56976.1
Actinomycetes_Mycobacteriales_Mycobacteriaceae_Mycolicibacterium fortuitum_1766_WAY19266.1
Actinomycetes_Mycobacteriales_Mycobacteriaceae_Mycolicibacterium hassiacum_1122247_VCT92771.1
Actinomycetes_Mycobacteriales_Mycobacteriaceae_Mycolicibacterium gadium_1794_BBZ19715.1
Actinomycetes_Mycobacteriales_Mycobacteriaceae_Mycolicibacterium mageritense_53462_BBX33566.1
Actinomycetes_Mycobacteriales_Mycobacteriaceae_Mycolicibacterium smegmatis_1772_QKU05095.1
Actinomycetes_Mycobacteriales_Mycobacteriaceae_Mycolicibacterium vanbaalenii_350058_ABM16396.1
Actinomycetes_Mycobacteriales_Mycobacteriaceae_Mycolicibacterium duvalii_39688_BBX19734.1
Actinomycetes_Mycobacteriales_Mycobacteriaceae_Mycolicibacillus trivialis_1798_WP_085109232.1
Actinomycetes_Mycobacteriales_Mycobacteriaceae_Mycolicibacillus trivialis_1798_ORX06650.1
Actinomycetes_Mycobacteriales_Mycobacteriaceae_Mycolicibacillus koreensis_1069220_OSC33562.1
Actinomycetes_Mycobacteriales_Mycobacteriaceae_Mycolicibacillus koreensis_1069220_MCV7249609.1
Actinomycetes_Mycobacteriales_Mycobacteriaceae_Mycolicibacillus koreensis_1069220_BBY56048.1
Actinomycetes_Mycobacteriales_Mycobacteriaceae_Mycolicibacillus parakoreensis_1069221_HLR99300.1
Actinomycetes_Mycobacteriales_Mycobacteriaceae_Mycolicibacillus parakoreensis_1069221_ULN53016.1
Actinomycetes_Mycobacteriales_Mycobacteriaceae_Mycolicibacillus parakoreensis_1069221_MCV7314671.1
Actinomycetes_Mycobacteriales_Mycobacteriaceae_Mycobacterium branderi_43348_BBZ11512.1
Actinomycetes_Mycobacteriales_Mycobacteriaceae_Mycobacterium kubicae_120959_QNI09075.1
Actinomycetes_Mycobacteriales_Mycobacteriaceae_Mycobacterium tuberculosis_83332_CCP46623.1
Actinomycetes_Mycobacteriales_Mycobacteriaceae_Mycobacterium basiliense_2094119_VDM91178.1
Actinomycetes_Mycobacteriales_Mycobacteriaceae_Mycobacterium marinum_1131442_CDM79364.1
Actinomycetes_Mycobacteriales_Mycobacteriaceae_Mycobacterium leprae_1769_AWV47104.1
Actinomycetes_Mycobacteriales_Mycobacteriaceae_Mycobacterium conspicuum_44010_BBZ42236.1
Actinomycetes_Mycobacteriales_Mycobacteriaceae_Mycobacterium florentinum_292462_BBX79871.1
Actinomycetes_Mycobacteriales_Mycobacteriaceae_Mycobacterium paraintracellulare_1138383_BCO82057.1
Actinomycetes_Mycobacteriales_Mycobacteriaceae_Mycobacterium seoulense_386911_BBY03295.1
100 100 100 100 100 100 100 96 100 100 100 100 99 100 100 100 100 100 85 100 95 100 100 100 100 100 100 100 100 59 100 100 100 100 100 100 100 99 100 100 100 100 100 84 100 99 100 100 99 100 100 100 100 96 79 100 96 100 100 100 100 99 100
100 100 99 100 100 100 100 100 73 100 97 100 100 89 100 59 86 75 100 100 100 100 92 100 100 100 90 100 62 96 90 70 70 100 100 88 100 100 100 100 100 91 100
100 100 100 100 100 100 100 100 100 100 100 88 100 100 96 100 97 100 100 100 100 100 98 100 100 98 100 100 100 100 100 98 100 97 100 97 100 99 100 100 100 99 99 97 99 100 100 100
100 100 100 100 100 100 84 100 100 100 100 100 100 100 100 100 74 74 100 100 100 88 100 100 100 100 94 100 100 100 88 100 97 97 98 98 91 74 100 100 100 100 100 100 100 97 100 100 99 100 100 100 100 100 92 100 56 98 98 100 99 100 100 100 95 100 92 92
100 100 100 100 93 100 100 100 100 100 100 100 100 76 100 92 93 100 92 93 100 100 100 100 100 87 100 86 100
100 100 100 94 100 93 100 99 100 100 97 100 100 100 100 92 98 98 100 90 59 97 95 100 100 100 100 100 99 100 100 100 98 98 98 100 100 100 100 100 100 100 100
100 100 96 100 100 95 99 99 98 100 100 100 100 93 100 100 100 42 100 100 98 99 71 74 98 98 100 98 100 99 100 100 100 91 96 96 97 100 100 100 100 100 100 57 100 100 100 100 100
100 91 100 91 100 100 99 99 100 94 100 93 100 100 96 100 100 100 100 100 100 100 100 99 100 100 100 100 99 100 100 100 97 100 100 100 100 100 100 100 100 100 41
100 100 100 100 100 98 100 86 86 86 86 100 100 100 100 100 100 100 100 100 100 99 100 99 100 100 100 98 100 100 100 100 99 100 100 100 100 99 100 100 100 100
100 100 100 100 100 99 97 100 100 100 100 100 66 100 66 100 100 100 100 100 91 100 100 100 99 99 100 100 100 89 100 100 100 82 100 100 89 100 100 100 99 99 100 100 98 100 100

**Supplementary Figure 8.** Maximum-likelihood phylogeny of Emb arabinosyltransferases in Actinobacteria. The tree shows the distribution and evolutionary relationships of Emb homologues, including the EmbA, EmbB, and EmbC paralogues of M. tuberculosis. The phylogeny reveals duplication events associated with the diversification of the family within Mycobacteriales. This tree corresponds to the complete phylogeny underlying Figure 5d.
